# A Lotka–Volterra model of the tuberculous lesion reveals a fragile early equilibrium set by the Th1/Th17 balance and regulatory T cells

**DOI:** 10.64898/2026.12.18.775210

**Authors:** Pere-Joan Cardona

## Abstract

Most people infected with *Mycobacterium tuberculosis* never fall ill, yet 5–10% develop active disease, mostly within the first year. What tips a single lung lesion toward progression? We modeled the lesion as a predator–prey system, with macrophages hunting bacilli, in the tradition of the Lotka–Volterra equations. Macrophages that have engulfed enough bacilli and debris turn foamy, carry dormant bacilli, and call for reinforcements, either macrophages or neutrophils, in proportions set by the Th1/Th17 balance. Neutrophils cannot kill the bacilli; instead, their remains build a necrotic refuge where bacilli multiply out of the macrophages’ reach. The model reveals a fragile equilibrium. When three of every four calls bring macrophages, lesions settle into latency; when macrophages answer fewer than half of the calls, just above a sharp threshold of 40%, modest local variation sends up to 43% of lesions into uncontrolled growth. Fate is decided early: 85% of escaping lesions do so within four weeks of the onset of adaptive immunity, while they are still about 3 mm across, before encapsulation can wall them off. Regulatory T cells, which arrive during this window, cut both ways. They protect when they mainly restrain neutrophil recruitment, but they favor escape when they also restrain macrophages, and can even make the macrophage defense collapse. Strikingly, how efficiently macrophages kill bacilli has no bearing on lesion fate; what matters is how much material a macrophage can engulf before it turns foamy and calls for more cells, and how fast the necrotic debris is cleared. Dormant bacilli released by dying foamy macrophages, in turn, prevent lesions from ever being sterilized. Across the lesions of a host, human progression rates require only 1–2.5% of neutrophil-skewed lesions. Preventing tuberculosis may therefore depend less on killing bacilli than on steering the earliest immune recruitment away from neutrophils.

**Author summary:** Tuberculosis kills more than a million people a year, yet most people infected with the bacterium never become ill. We asked what decides whether a single lung lesion stays under control or grows into disease. We treated the lesion as a small ecosystem in which immune cells called macrophages hunt the bacteria, like foxes chasing rabbits in classic ecology. When a macrophage has eaten enough, it becomes “foamy” and calls for reinforcements: more macrophages, or neutrophils. Neutrophils cannot kill the bacteria, and their remains form a dead core where bacteria hide and multiply. We found that each lesion lives on a knife-edge. A small excess of neutrophils in the calls is enough to tip it into uncontrolled growth, and this is decided within the first few weeks, before the body can wall the lesion off. Regulatory T cells, which arrive at that time, can help or harm depending on which cells they hold back. Surprisingly, how well macrophages kill bacteria did not matter. What mattered was how quickly they cleared the debris, and foamy macrophages kept releasing hidden bacteria, so lesions were never fully sterilized.

## 1. Introduction

*Mycobacterium tuberculosis* (Mtb) remains the single infectious agent that causes the most deaths in humans, with an estimated 10.6 million new cases and 1.1 million deaths in 2025 [1], and it has killed about one thousand million people over the last two centuries [2]. Mtb is a slow-growing bacterium that has no toxigenic effect on human cells beyond its capacity to grow intracellularly [3]. After inhalation, bacilli grow silently inside alveolar macrophages, which they kill, and infect newly arriving macrophages without causing a visible lesion. This innate phase ends with an inflammatory response that destroys alveoli, builds a granuloma, and drains bacilli to the lymph nodes, where specific CD4^+^ Th1 lymphocytes are primed. Th1 cells reach the lesion and activate infected macrophages through IFN-γ, which kills most bacilli while some survive in a dormant, non-replicating state [4–6]. A variable Th17 response is induced at the same time [7]; it recruits neutrophils, which cannot kill Mtb and release neutrophil extracellular traps (NETs) that favor extracellular bacillary growth [8–11], which is faster than intracellular growth [12]. As the granuloma matures, cell debris accumulates in its center, and the macrophages that engulf it become foamy macrophages loaded with lipids and dormant bacilli [13].

Peripheral foamy macrophages are drained toward the bronchial tree, and a fraction can be destroyed during the periodic collapse of small airways that generate aerosols [14], which can carry dormant bacilli and cause endogenous reinfection, prolonging bacillary persistence in so-called latent infection [15]. Foamy macrophages that are not drained become part of the central necrosis [16,17], together with dead neutrophils [18,19].

How latent infection turns into active tuberculosis is one of the most elusive aspects of Mtb pathogenesis. The classical view, “once infected, always infected,” assumes that dormant bacilli wait for years in the lung for an opportunity to reactivate [20]. This view is hard to reconcile with the dynamic nature of the healing process and with the constant drainage of bacilli toward the bronchi [15], and it is not supported by studies of primary infection, which show that most progression occurs during the first year after infection and decays exponentially afterward [21–23]. Moreover, fibroblasts of the interlobular septa are stimulated soon after the granuloma appears and drive an encapsulation process that can be completed when the lesion is about 2 mm in size [24]. Encapsulation stops lesion growth well before the lesion reaches the roughly 10 mm that makes it visible on a chest radiograph. To avoid encapsulation, a lesion therefore has to grow fast and early, a process that seems to require a sudden infiltration of neutrophils [18,25].

The same early period is shaped by regulatory T cells (Treg). Foxp3^+^ Treg expand in the pulmonary lymph nodes and accumulate at the sites of infection once the adaptive response starts [26]; Mtb-specific Treg delay the arrival of effector T cells in the lung [27], and their depletion improves bacterial clearance [26,28]. Treg dampen both the Th1 and the Th17 arms, and a balanced Treg/Th17 ratio has been proposed to favor encapsulation and control, whereas Th17 predominance would feed granuloma growth [29]; Treg also promote efferocytosis during the resolution of inflammation [30]. Whether the net effect of Treg on a lesion is protective or harmful may thus depend on which arm they restrain more.

Mathematical models have contributed substantially to understanding within-host tuberculosis dynamics [31]. Lung-scale differential equation models [32], agent-based granuloma models such as GranSim, which has incorporated neutrophils [33], and multiscale virtual-host models [34] track bacilli, macrophages, and lymphocytes, and an earlier agent-based model of our group reproduced bacillary counts and cell populations in mouse lungs [35]. None of these models, however, is formulated as a predator–prey system, although the interaction between a pathogen and its effector cells has the same structure: the pathogen multiplies, effector cells eliminate it in proportion to encounters, and they proliferate or are recruited in response [36,37]. The classical Lotka–Volterra model [38,39] and its Kolmogorov generalization [40] offer a minimal language for this interaction, and ecology has studied in detail the extensions that a tuberculous lesion seems to require: saturating predation [41], predator immigration, and prey refuges [42–44].

Here we present LV-TB, a Lotka–Volterra-type predator–prey model of a single lesion that starts when the adaptive response is established and includes an explicit necrotic refuge eroded by the predator, NETosis, and Treg that appear with inflammation and act on both arms of the response. We show that the full model is, in practice, a Lotka–Volterra system with predator immigration as long as no refuge forms, and that it departs from it when neutrophils build a refuge (Fig 1). Within this framework, we asked three questions: when is the fate of a lesion decided, how sensitive is this decision to the Th1/Th17 balance, and what role do Treg play in it. We find that lesions live in a fragile equilibrium that is settled within the first three weeks, before encapsulation, that a small excess of neutrophils in each call is enough to tip it, and that Treg protect only when they spare the Th1 arm, whereas a strong effect on that arm can make the macrophage population collapse.

**Fig 1.**
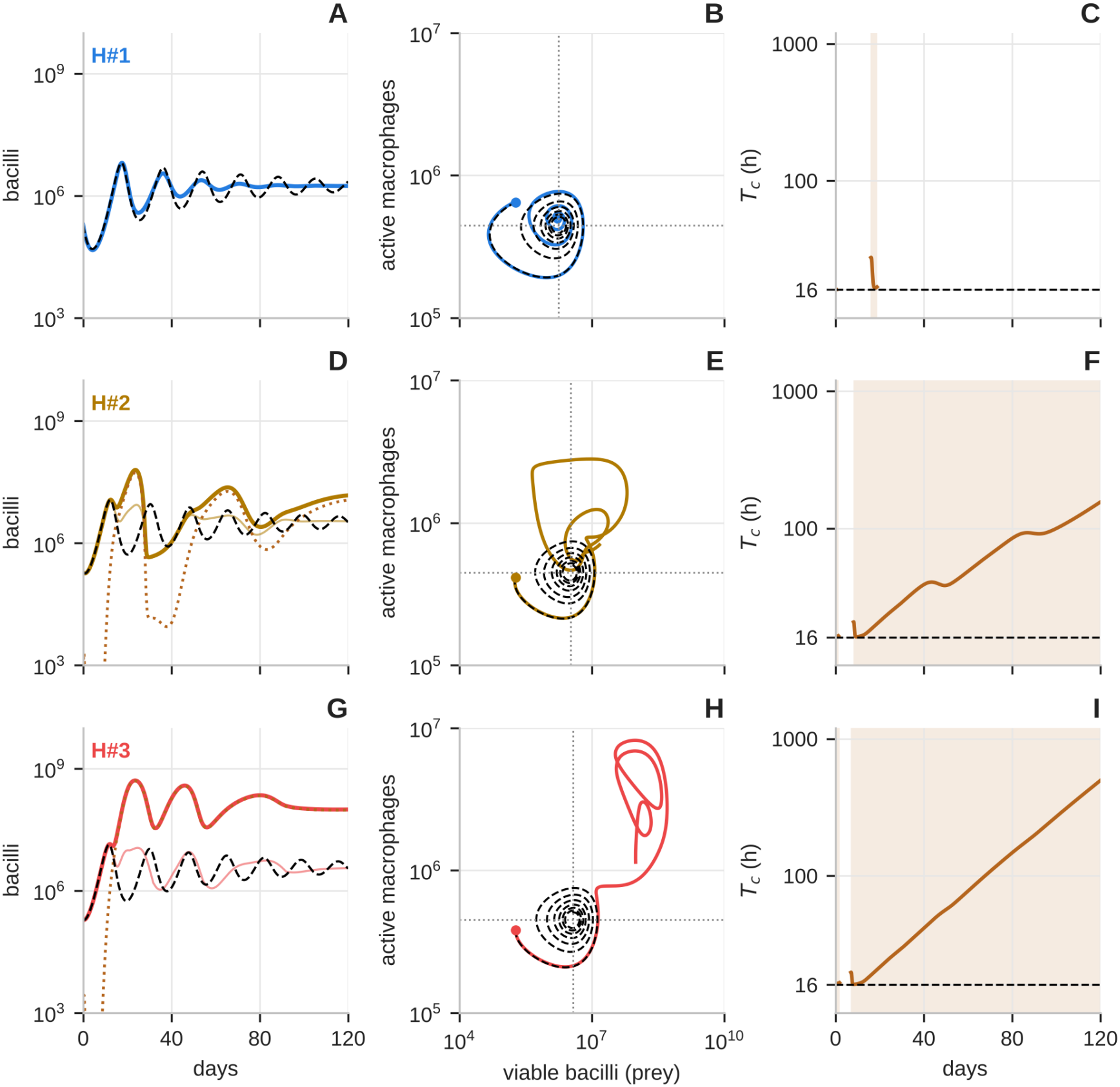
The full LV-TB model and its Lotka–Volterra core. Nominal simulations of H#1 (*k* = 9; A–C), H#2 (*k* = 5.5; D–F), and H#3 (*k* = 5; G–I) over 120 days with the full model (colored lines) and with the two-equation Lotka–Volterra core (Eqs 72–73; dashed black lines), in which the effective parameters follow the Treg activity of the full simulation. (A, D, G) Viable bacilli; for H#2 and H#3, core bacilli (dotted brown) and peripheral bacilli (thin line in the hypothesis color) are also shown. (B, E, H) Phase plane of viable bacilli versus active macrophages; dotted lines are the equilibrium values *M*^*^ and *B*^*^ of the core without Treg (Eqs 75–76); the dot marks day 0. (C, F, I) Doubling time of core bacilli, *T*_*c*_ (Eq 47); shading indicates the presence of an inaccessible core, and the dashed line is the 16-h peripheral doubling time. In H#1 the full model and the core are practically indistinguishable (mean difference 0.12 log over 120 days); in H#2 and H#3 the necrotic refuge separates them.

## 2. Results

### 2.1. A predator–prey model of the lesion that starts with the adaptive response

LV-TB follows a single lesion from the moment the adaptive response is established (day 0) to day 120 (Fig 2). At day 0 the lesion holds 10^6^ bacilli, 19% of them extracellular and the rest inside infected macrophages, and every infected or dead macrophage issues a call that brings either neutrophils or IFN-γ-activated macrophages (Eqs 1–14). From then on, 17 ordinary differential equations describe the lesion (Eqs 52–68). Activated macrophages phagocytose the bacilli within their reach, kill 90% of them, and keep the rest as dormant bacilli. A macrophage that has phagocytosed 192 bacilli along with three dead neutrophiles or one dead macrophage becomes foamy and issues a call that brings either 12 macrophages or 20 neutrophils, the number of cells needed to surround it completely. Neutrophils phagocytose bacilli without killing them and die within hours; those that die infected undergo NETosis and attract up to 12 neutrophils, enough to surround them. Dead neutrophils and dead macrophages form a necrotic mass into which macrophages penetrate only 300 µm. Its center is an inaccessible core where bacilli grow increasingly slowly, from a 16-h to a 1,000-h doubling time as they age, and from which they move to the periphery only when macrophages phagocytose the surrounding necrotic tissue (erosion). Foamy macrophages are drained toward the airways or become necrotic and release their dormant bacilli, and all active macrophages perform limited efferocytosis (at most three dead neutrophils or one dead macrophage each).

**Fig 2.**
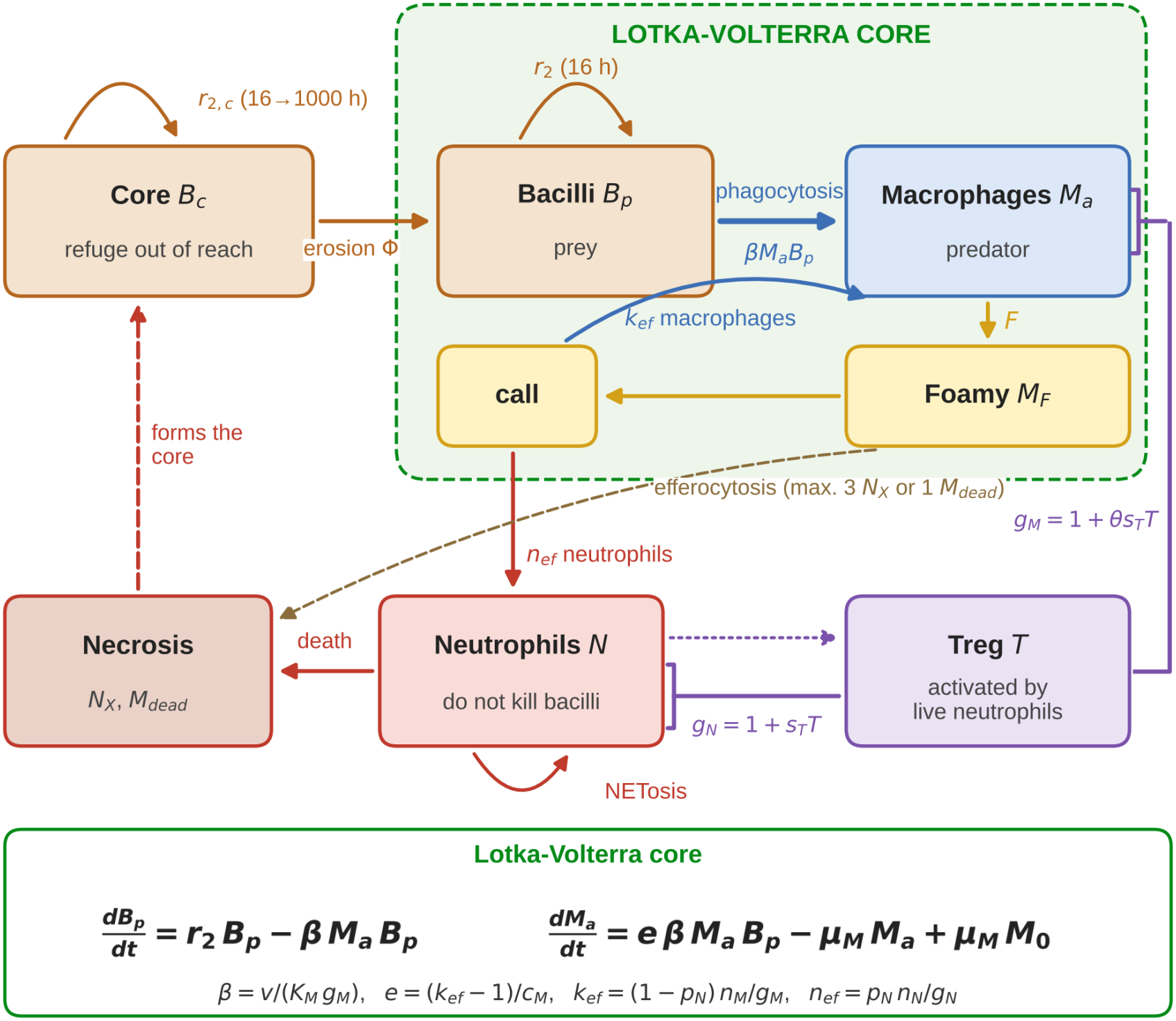
Structure of the LV-TB model. The green dashed box marks the Lotka–Volterra core: peripheral bacilli (*B*_*p*_, prey) are phagocytosed by active macrophages (*M*_*a*_, predator) at rate *βM*_*a*_*B*_*p*_; macrophages that fill with bacilli become foamy (*M*_*F*_) at rate *F* and issue calls that bring *k*_*ef*_ macrophages (numerical response of the predator) and *n*_*ef*_ neutrophils (*N*). Neutrophils do not kill bacilli; they die, by NETosis when infected, which recruits more neutrophils, and form the necrotic mass (*N*_*X*_, *M*_*dead*_) that creates the inaccessible core (*B*_*c*_), a refuge where bacilli grow with a doubling time *T*_*c*_ that rises from 16 h to 1,000 h. Core bacilli return to the periphery only through erosion (*Φ*). Active macrophages clear necrotic material and dead macrophages (efferocytosis) within a limited capacity. Treg (*T*), activated by live neutrophils, restrain the Th17 arm through *g*_*N*_ and the Th1 arm through *g*_*M*_. The bottom box gives the two equations of the Lotka–Volterra core and its effective parameters (Eqs 71–74).

The share of macrophages and neutrophils in the calls represents the balance between the Th1 response, which favors macrophage recruitment and activation through IFN-γ, and the Th17 response, which favors neutrophil recruitment through IL-17 [7]. We expressed it as the mean number of macrophages per call, *k* = *n*_*M*_(1 − *p*_*N*_) (Eq 7), where *p*_*N*_ is the proportion of calls that bring neutrophils, and compared three hypotheses that differ only in this number (Table 1): H#1, a Th1-dominated balance with 9 macrophages per call; H#2, with 5.5; and H#3, with 5. All other rules and parameters are shared (Materials and methods).

**Table 1.** Hypotheses and nominal outcomes (days 0–60).

| **Hypothesis** | **Th1/Th17 balance** | **Macrophages per call,** *k* | **Neutrophils per call,** *p<sub>N</sub>n<sub>N</sub>* | *p<sub>N</sub>* | **Effective calls on day 60,** *k<sub>ef</sub>* / *n<sub>ef</sub>* | **Maximum viable bacilli (day)** | **Viable bacilli on day 60 (% in core)** | **Maximum lesion diameter** |
|---|---|---|---|---|---|---|---|---|
| H#1 | Th1 > Th17 | 9 | 5.0 | 0.250 | 7.3 / 3.4 | 6.4·10<sup>6</sup> (17.6) | 1.4·10<sup>6</sup> (0%) | 2.2 mm |
| H#2 | Th1 ≳ Th17 | 5.5 | 10.8 | 0.542 | 4.4 / 7.3 | 6.3·10<sup>7</sup> (23.7) | 1.7·10<sup>7</sup> (74%) | 3.5 mm |
| H#3 | Th1 ≈ Th17 | 5 | 11.7 | 0.583 | 4.0 / 7.8 | 5.1·10<sup>8</sup> (23.5) | 5.3·10<sup>7</sup> (98%) | 5.1 mm |

All hypotheses include Treg with *s<sub>T</sub>* = 0.5 and *θ* = 0.5.

All three hypotheses include Treg. Their activity, *T*, relaxes with a time constant of 3 days toward a level set by the number of live neutrophils (Eqs 23 and 61), so that Treg appear as inflammation develops. Treg divide the neutrophils of the calls and NETosis recruitment by *g*_*N*_ = 1 + *s*_*T*_*T* (Th17 arm) and divide the macrophages of the calls, the killing fraction, the phagocytosis efficiency, and the activation of resident macrophages by *g*_*M*_ = 1 + *θs*_*T*_*T* (Th1 arm), with *s*_*T*_ = 0.5 and *θ* = 0.5 (Eqs 24–30). The effective numbers of macrophages and neutrophils per call are therefore *k*_*ef*_ = *k*/*g*_*M*_ and *n*_*ef*_ = *p*_*N*_*n*_*N*_/*g*_*N*_ (Eqs 26–27).

### 2.2. Without a refuge, the full model is a Lotka–Volterra system with predator immigration

Peripheral bacilli never exceed 1.3·10^7^, about 2,000 times below the half-saturation constant of phagocytosis (*K*_*M*_*g*_*M*_ ≈ 3–4 ⋅ 10^10^), so predation is effectively linear: *E*_*M*_ ≈ *βM*_*a*_*B*_*p*_, with *β* = *v*/(*K*_*M*_*g*_*M*_) (Eq 71). Neglecting the core and the neutrophils, the model reduces to the Lotka–Volterra system with a constant inflow of predators (Eqs 72–73), in which the conversion efficiency is *e* = (*k*_*ef*_ − 1)/*c*_*M*_ (Eq 74): on day 120, 0.033, 0.018, and 0.016 macrophages per phagocytosed bacillus in H#1–H#3. The inflow, *μ*_*M*_*M*_0_/*g*_*M*_, represents resident macrophages activated by IFN-γ; it turns the neutral cycles of the classical model into a stable focus. Without Treg, the focus lies at *M*^*^ = 3.6 ⋅ 10^5^ active macrophages and *B*^*^ = 7.3 ⋅ 10^5^ bacilli, with a period of 17.8 days and a damping time of 43 days (Eqs 75–77); with active Treg, *M*^*^ rises to 4.4–4.5·10^5^, *B*^*^ to 1.8–3.8·10^6^, the period shortens to 16.7 days, and damping slows to 66–67 days.

In H#1, the full model is the Lotka–Volterra core (Fig 1A–1C): bacillary trajectories differ by 0.12 log on average over 120 days, and the minima of the two models coincide within half a day (days 4.3, 25.0, 43.9, 61.7, and 79.2 in the full model). The lesion winds in a centripetal spiral toward about 1.5·10^6^ bacilli and 5·10^5^ active macrophages, a state of latency. In H#2 and H#3, the core predicts the same kind of spiral, but neutrophils build an inaccessible core that the two-equation system does not contain (Fig 1D–1I): the mean difference between the models rises to 0.51 and 1.43 log, and on day 60 the core holds 74% and 98% of the viable bacilli. The growth of core bacilli slows as the core ages (Fig 1F and 1I), but during the first weeks it is almost as fast as in the periphery.

### 2.3. Nominal dynamics: latency, a transient refuge, and a persistent refuge

The three hypotheses start from the same lesion and differ in the composition of the initial calls: with *k* = 9, 3.3·10^5^ neutrophils and 6.5·10^5^ active macrophages arrive; with *k* = 5.5, 7.2·10^5^ and 4.1·10^5^; and with *k* = 5, 7.7·10^5^ and 3.8·10^5^. From there, they follow three dynamics (Table 1, Fig 3, and S1–S3 Figs). In H#1, bacilli oscillate between 5·10^4^ and 6.4·10^6^ in a lesion of 1.4–2.2 mm, the necrotic material never exceeds 6% of the lesion volume (S4 Fig), and active macrophages use on average 43% of their capacity for necrotic material on day 60.

**Fig 3.**
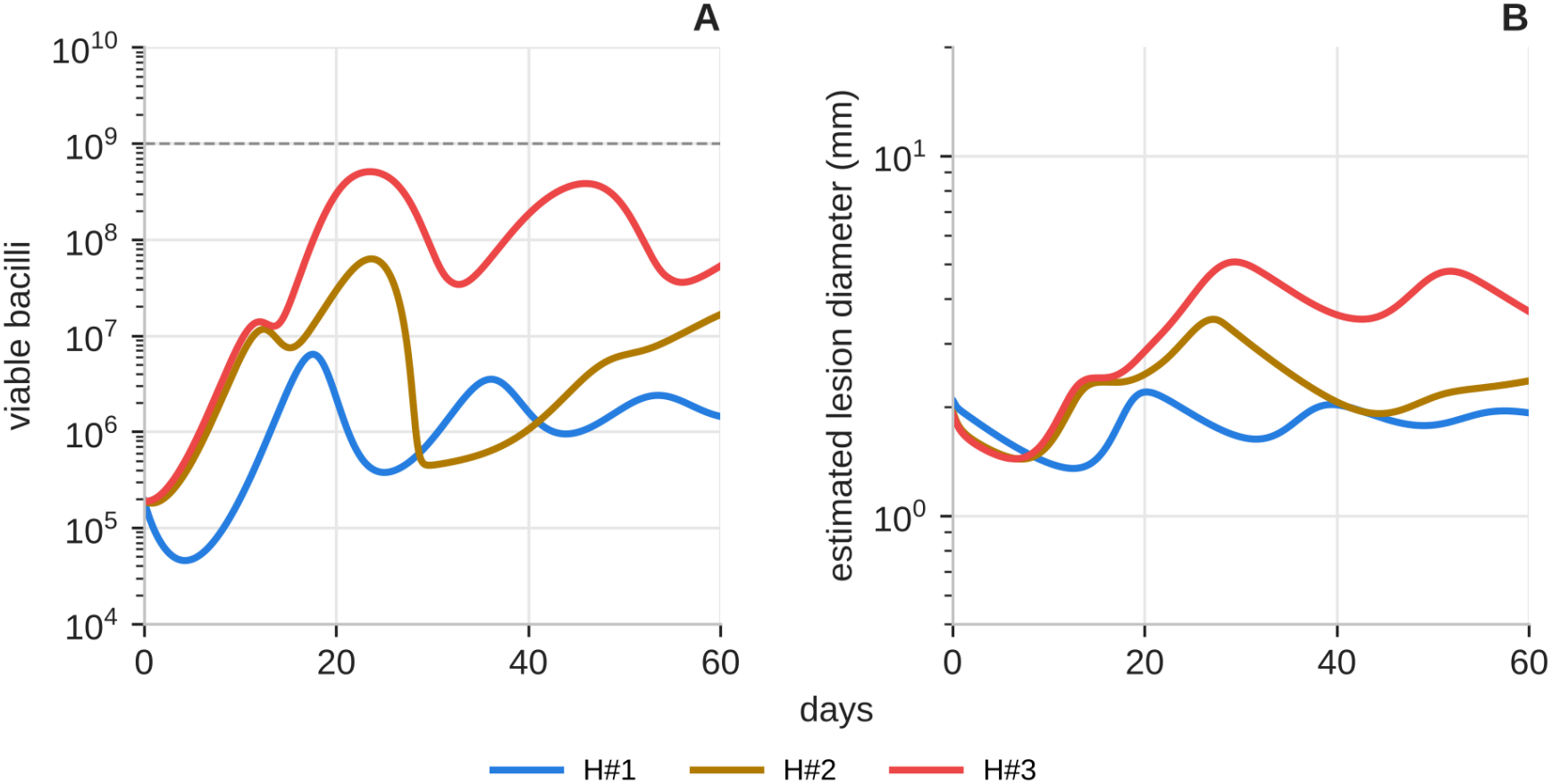
Viable bacilli and lesion size with nominal parameters. (A) Viable bacilli and (B) estimated lesion diameter of H#1 (blue), H#2 (brown), and H#3 (red) from the onset of the adaptive response to day 60. The dashed line in A marks the escape threshold (10^9^ bacilli). H#1 oscillates between 5·10^4^ and 6.4·10^6^ bacilli with a lesion of 1.4–2.2 mm. H#2 reaches 6.3·10^7^ bacilli on day 23.7, falls to 4.5·10^5^ when macrophages erode the core (day 28), and grows again (1.7·10^7^ on day 60). H#3 oscillates between 3.5·10^7^ and 5·10^8^ bacilli with a lesion of 3.5–5 mm.

In H#2, from day 8 necrosis grows faster than macrophages can clear it, the necrotic mass exceeds the 300-µm penetration depth, and an inaccessible core forms that holds 2.3·10^7^ bacilli on day 20. Active macrophages then rise to 2.8·10^6^ (day 27), erode the whole core around day 28, and bacilli fall to 4.5·10^5^; necrosis accumulates again, however, and the core reforms (1.2·10^7^ core bacilli on day 60, with a 48-h doubling time).

In H#3, the neutrophil mass exceeds the macrophages’ capacity from the first week, the core holds 2.9·10^8^ bacilli on day 20, and active macrophages rise to 8.2·10^6^ (day 30) but erode only part of it: on day 60 the core still holds 98% of the 5.3·10^7^ viable bacilli. With nominal parameters, none of the three reaches 10^9^ bacilli.

The phase planes show the three dynamics as three trajectories of the same predator–prey system (Fig 4 and S5 Fig). H#1 spirals inward. H#2 makes a wide loop, up to 6·10^7^ bacilli and 2.8·10^6^ macrophages, and returns toward the equilibrium after the core is eroded. H#3 draws a plume-shaped trajectory that reaches 5·10^8^ bacilli and 8·10^6^ macrophages and remains around 5·10^7^ bacilli and 3·10^6^ macrophages, a factor of 10–20 below the escape threshold.

**Fig 4.**
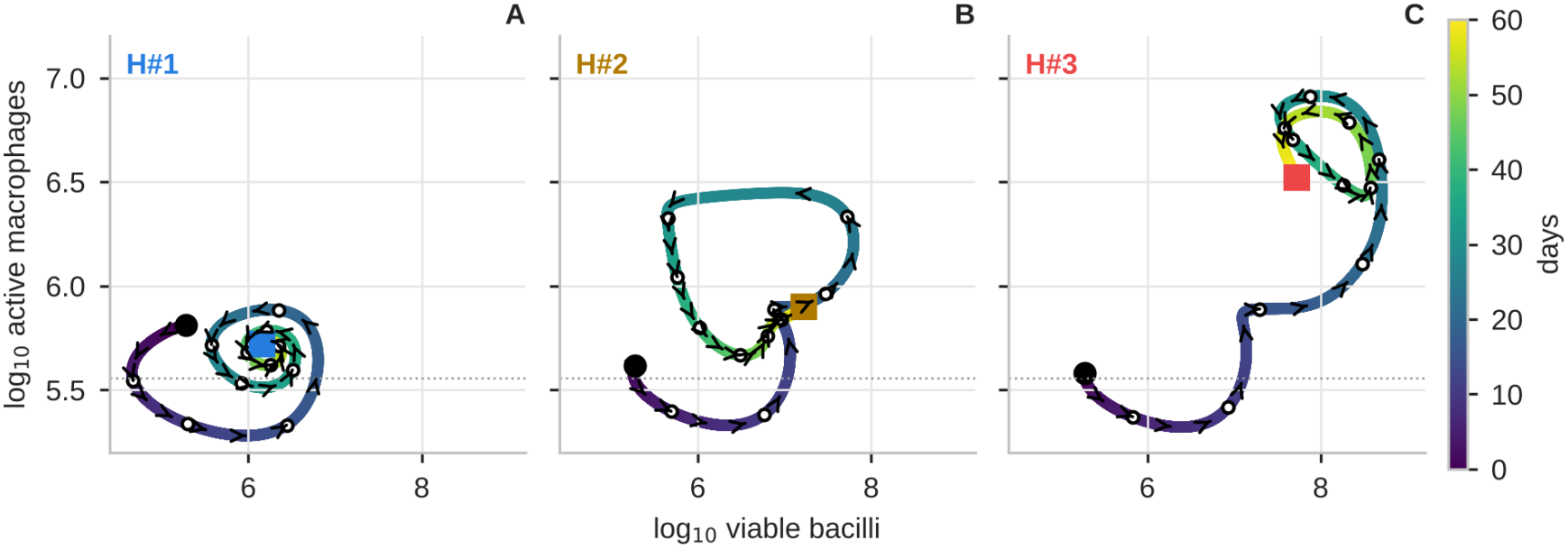
Phase planes with nominal parameters. Viable bacilli versus active macrophages of H#1 (A), H#2 (B), and H#3 (C) from day 0 (black dot) to day 60 (square), with the same axes. Color, day (scale on the right); arrows indicate the direction of rotation and white circles mark every fifth day; the dotted line is *M*^*^ without Treg (Eq 75). H#1 spirals toward 1.4·10^6^ bacilli and 5·10^5^ macrophages; H#2 makes a wide loop and returns toward the equilibrium after the core is eroded; H#3 remains a factor of 10–20 below the escape threshold.

Two quantities set by the macrophages per call explain these outcomes. The first is the numerical response of the predator, *k*_*ef*_ − 1, the coefficient of foamy macrophages formation *F* in the equation of active macrophages (Eq 55): 6.3, 3.4, and 3.0 on day 60 in H#1–H#3. The second is the necrosis load: the *n*_*ef*_ neutrophils of each call (3.4, 7.3, and 7.8) die within hours and join the necrotic mass, whereas the capacity to remove it is three neutrophil units per empty active macrophage. With 3.4 neutrophils per call, clearance always keeps up with necrosis; with 7.3–7.8 it does not during the first weeks, when the neutrophils of the calls and of NETosis accumulate. NETosis supplies 58%, 24%, and 7% of the neutrophils recruited by day 60 in H#1–H#3, but it is decisive where its share is small: without NETosis (*n*_*NET*_ = 0), neither H#2 nor H#3 forms a persistent core (3.2·10^6^ and 3.7·10^6^ bacilli on day 120, compared with 1.5·10^7^ and 9.8·10^7^ with NETosis), because the neutrophils it adds during the first week are those that saturate the macrophages’ clearance capacity. Necrosis of foamy macrophages is not what builds the core: without it (*d*_*X*_ = 0), H#2 ends with 2.5·10^6^ bacilli and H#3 clears the infection, because the source of reactivating dormant bacilli disappears.

### 2.4. Treg appear within days and reshape the calls

Because the initial calls bring 3.3–7.7·10^5^ neutrophils, far above the activation constant *K*_*T*_ = 10^3^, Treg activity starts to rise immediately, but it does so with a delay set by its 3-day time constant: *T* is 0.25 on day 1, 0.28–0.48 on day 3, 0.19–0.75 on day 7 (lowest in H#1, where neutrophils fall fastest), 0.60–0.96 on day 14, and above 0.9 from day 20. During the first week, therefore, the calls are close to their unregulated composition; once Treg are fully active, each call brings 7.3, 4.4, and 4.0 effective macrophages and 3.4, 7.3, and 7.8 effective neutrophils in H#1–H#3 (S1–S3 Figs, panel B). Treg change the fate of the nominal lesions. Without Treg, H#3 reaches 10^9^ bacilli on day 23.0 and H#2 6·10^8^ on day 24. If Treg acted only on the Th17 arm (*θ* = 0), both would be controlled with 1–4·10^6^ bacilli; if they acted equally on both arms (*θ* = 1), H#3 would reach 10^9^ on day 18.9 and H#2 9.9·10^8^.

### 2.5. A fragile equilibrium: small parameter differences split lesions near the threshold

With nominal parameters, the threshold between control and escape is about 4.85 macrophages per call (S1 Table): with 4.8 the lesion reaches 10^9^ bacilli on day 24.4, with 4.5 on day 20.0, with 4 on day 17.6, and with 3 on day 14.8, whereas with 4.9 or more it is controlled. H#3 (*k* = 5) lies only 3% above this threshold and H#2 (*k* = 5.5) 13% above it. To explore how this margin translates into lesion fates, each hypothesis was repeated 1,000 times with 13 parameters drawn from log-normal distributions with a coefficient of variation (CV) of 20% around their nominal values (Eqs 78–79), the same random sequence being used for the three hypotheses. No H#1 iteration escaped, whereas 292 H#2 iterations (29.2%) and 427 H#3 iterations (42.7%) exceeded 10^9^ bacilli by day 120 (Table 2). No iteration eliminated the infection, because dormant bacilli released by necrotic foamy macrophages keep supplying the periphery. Escapes were almost always definitive: 91.1% of the H#2 escapes and 95.1% of the H#3 escapes remained above 10^9^ until day 120.

**Table 2.** Classification of 1,000 iterations per hypothesis (CV 20%, 120 days).

| **Outcome** | **H#1** | **H#2** | **H#3** |
|---|---|---|---|
| Centripetal spiral, wide oscillation (≥2 log) | 656 | 370 | 340 |
| Centripetal spiral, narrow oscillation (<2 log) | 344 | 317 | 218 |
| Sustained or growing cycle | 0 | 21 | 15 |
| Static caseous focus (core bacilli only) | 0 | 0 | 0 |
| Elimination (<1 bacillus) | 0 | 0 | 0 |
| **Escape (>10<sup>9</sup> bacilli)** | **0** | **292 (29.2%)** | **427 (42.7%)** |
| Escapes by day 60 | 0 | 288 | 426 |
| Escapes with collapse of active macrophages | 0 | 5 | 14 |
| Day 10<sup>9</sup> bacilli is reached, median (IQR) | — | 18.5 (14.8–24.7) | 18.0 (14.4–24.0) |

Controlled and escaping iterations separate clearly in the phase planes (Fig 5, Fig 6, and S6 Fig). All iterations start from the same point; during the first days, the initial neutrophils die and fall by several orders of magnitude while bacilli barely change. Controlled iterations then follow the centripetal spiral of the nominal lesions: in H#1, the loops stay between 10^5.8^ and 10^6.4^ bacilli and between 10^5.3^ and 10^5.9^ macrophages on day 60, with 10^3.7^–10^4.3^ neutrophils; in H#2 and H#3, the loops are wider (up to 10^8.4^–10^8.7^ bacilli and 10^6.8^–10^7^ macrophages) and neutrophils rise to 10^5.7^–10^5.8^ before returning toward the equilibrium. In escaping iterations, the trajectory does not turn: bacilli grow steadily, active macrophages rise to 10^6^–10^8^, and neutrophils stay around 10^5^–10^6^ while bacilli cross 10^9^.

**Fig 5.**
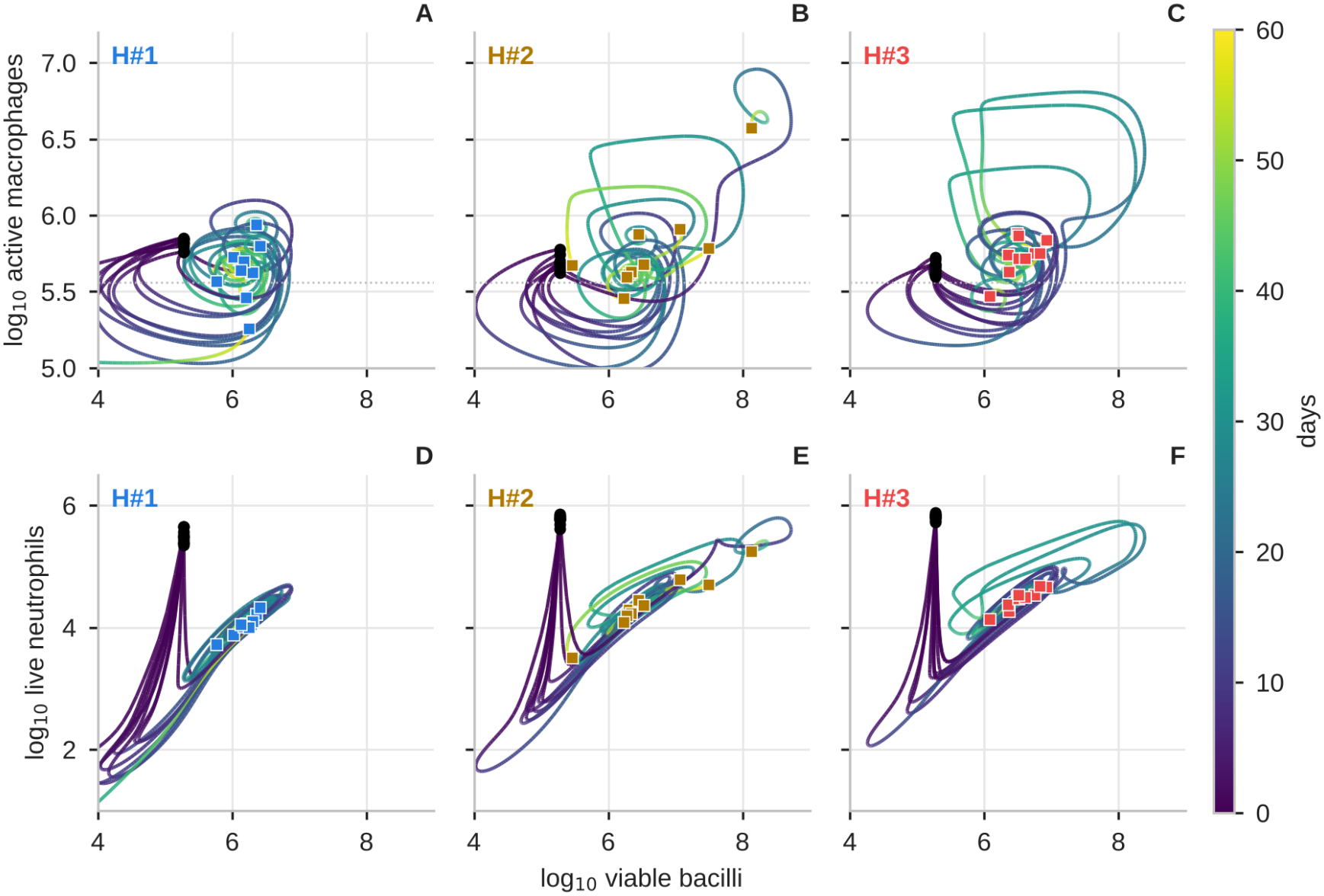
Phase planes of controlled iterations. Ten randomly chosen iterations without escape of each hypothesis, from day 0 to day 60: viable bacilli versus active macrophages (A, H#1; B, H#2; C, H#3) and viable bacilli versus live neutrophils (D, H#1; E, H#2; F, H#3), with the same axes for the three hypotheses. Color, day (scale on the right); black dot, day 0; square in the color of the hypothesis, day 60. The dotted line in A–C is *M*^*^ without Treg (Eq 75). Part of one H#1 trajectory that falls below 10^4^ bacilli lies outside the axes.

**Fig 6.**
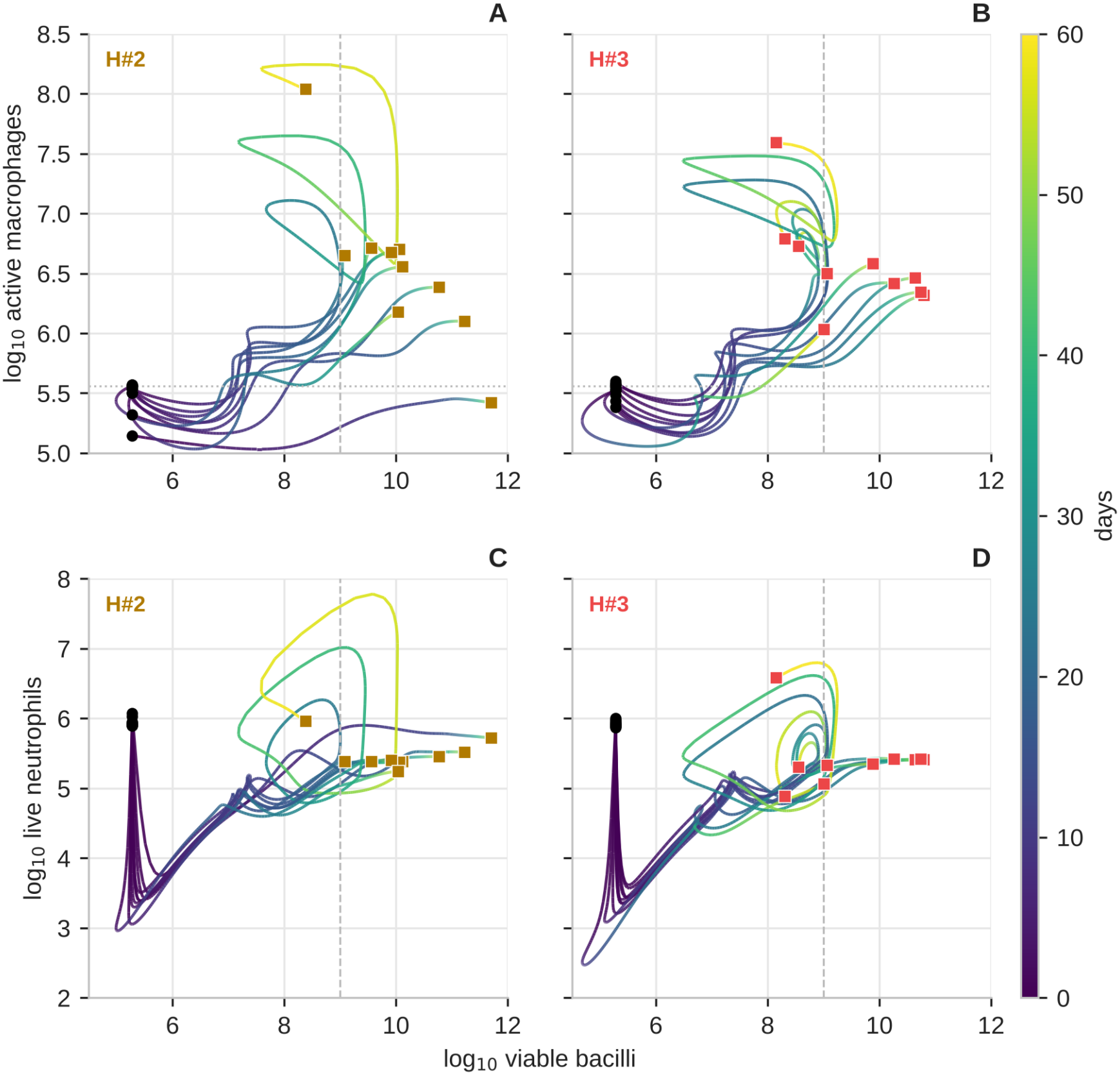
Phase planes of escaping iterations. Ten randomly chosen iterations with escape of H#2 (A, C) and H#3 (B, D), from day 0 to day 60: viable bacilli versus active macrophages (A, B) and viable bacilli versus live neutrophils (C, D). Color, day; black dot, day 0; square in the color of the hypothesis, day 60. The vertical dashed line is the escape threshold (10^9^ bacilli) and the horizontal dotted line in A and B is *M*^*^ without Treg. H#1 has no escaping iteration. Nine of the ten H#2 lesions and seven of the ten H#3 lesions are above 10^9^ bacilli on day 60.

Within each hypothesis, the parameter that separated escaping from controlled iterations was the proportion of calls with neutrophils, *p*_*N*_, whose median was 32% higher in escapes in H#2 and 30% higher in H#3; the medians of the other 12 parameters, including those of Treg strength and activation (*s*_*T*_, *K*_*T*_, and *τ*_*T*_), differed by less than 5%. Expressed as nominal macrophages per call and pooling H#2 and H#3, all iterations with fewer than 4.5 escaped (505 of 505), as did 73% of those with 4.5–5 (178 of 242), 9% of those with 5–5.5 (27 of 302), less than 1% of those with 5.5–6 (2 of 316), and none of those with 6 or more (0 of 628). On day 60, escapes had a median of 3.3 (H#2) and 3.2 (H#3) effective macrophages per call, compared with 4.9 and 4.7 in controlled lesions. A difference of about one macrophage per call, out of twelve that a call can bring, thus separates latency from progression.

### 2.6. Lesion fate is decided within the first three weeks, before encapsulation

Escape was early (Table 2 and S7 Fig). Half of the escaping iterations reached 10^9^ bacilli by day 18–19 and three quarters by day 25; 61–64% did so by day 21, 84–86% by day 28, and 93–94% by day 35, and only 4 of the 292 H#2 escapes and 1 of the 427 H#3 escapes occurred after day 60. We defined the escape point, *t*_*esc*_, as the last bacillary minimum before 10^9^. In 55% of the H#2 escapes and 60% of the H#3 escapes, there was no minimum after day 0 (*t*_*esc*_ = 0): bacilli grew from the first day of the adaptive response, while Treg were still being activated. Escaping lesions crossed 3 mm at a median of day 18 (IQR 13–24) and measured a median of 3.1 mm (IQR 2.9–3.3) when they reached 10^9^ bacilli, whereas controlled lesions reached a median maximum diameter of 2.2 mm (H#1), 2.5 mm (H#2), and 2.7 mm (H#3). Escape therefore happens at sizes and times compatible with the encapsulation process, which can be completed at about 2 mm [24]: a lesion that does not cross the threshold within its first three to four weeks is unlikely to cross it later.

Escape was not a defeat of the predator. In escaping iterations, active macrophages rose to 10^6^–10^7^, above the levels of controlled lesions (Fig 7), and neutrophils and foamy macrophages accumulated in parallel (S8 and S9 Figs). In H#3, the macrophage/bacillus ratio at the escape point had a median log_10_ of 0.17, higher than at the troughs of controlled iterations (−0.61; Fig 8C). All escaping iterations had an inaccessible core (median minimum accessible fraction of the necrotic mass, 0.31 in H#2 and 0.28 in H#3), whereas the minimum accessible fraction stayed above 0.6 in more than 99% of controlled iterations (medians 0.91 and 0.88; Fig 8B). The escape point preceded by a median of 11 days the moment at which core bacilli overtook peripheral ones (r = 0.56; Fig 8D). Core slowdown and macrophage penetration did not separate the two groups within the sampled range (Fig 8A). Escape thus begins with the formation of a refuge that the predator cannot reach, and the growth of core bacilli consolidates it.

**Fig 7.**
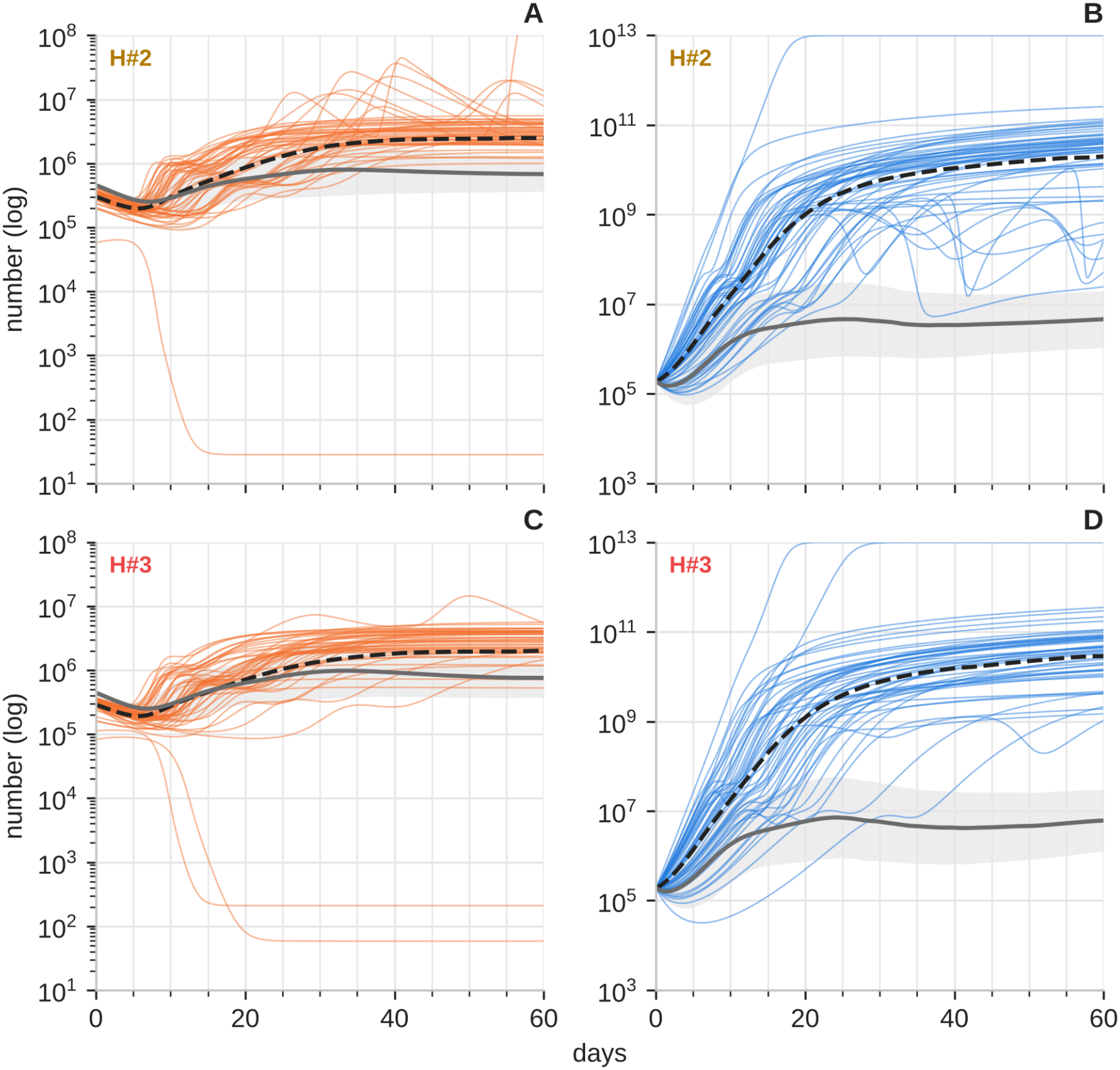
Active macrophages and viable bacilli in escaping iterations. Active macrophages (A, C) and viable bacilli (B, D) in the escaping iterations of H#2 (A, B) and H#3 (C, D), days 0–60. Thin lines, 50 randomly chosen escapes (orange, macrophages; blue, bacilli); dashed black line, geometric mean of all escapes of the hypothesis; solid gray line and band, geometric mean ± 1 SD of the iterations without escape. In escapes, active macrophages rise above the levels of controlled lesions. The few trajectories in which active macrophages fall below 10^4^ are escapes with collapse of the predator (5 in H#2 and 14 in H#3).

**Fig 8.**
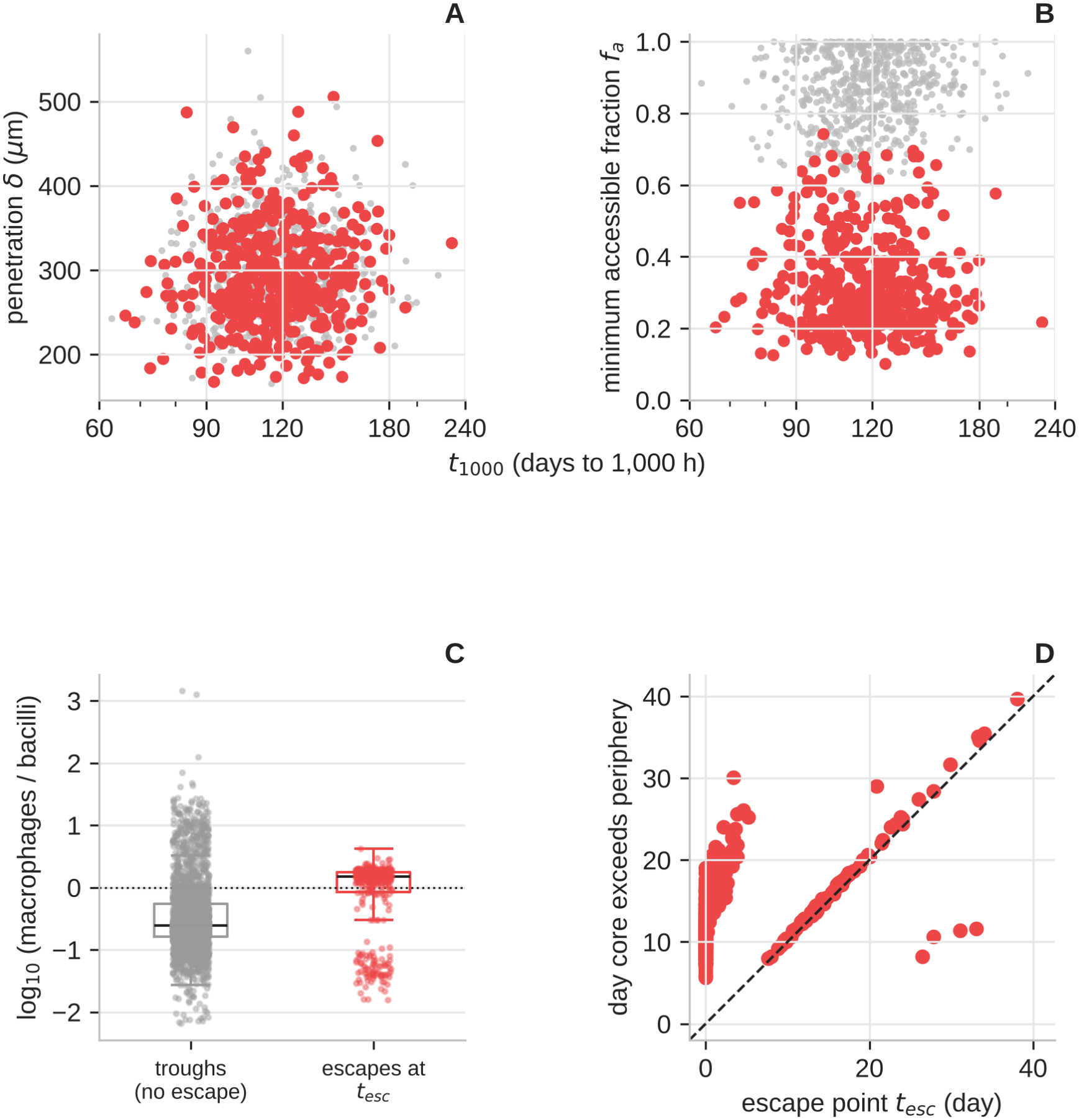
What separates escaping from controlled lesions (H#3). 1,000 iterations of H#3 (427 escapes in red; 573 controlled in gray). (A) Fate of each iteration according to the core residence time at which the doubling time reaches 1,000 h (*t*_1000_) and the macrophage penetration depth into necrosis (*δ*). (B) Minimum accessible fraction of the necrotic mass (the smaller, the larger the core) versus *t*_1000_. (C) log_10_ macrophage/bacillus ratio at the troughs of controlled iterations and at the escape point of escaping iterations (points, iterations; box, median and IQR). (D) Day on which core bacilli overtake peripheral bacilli versus the escape point *t*_*esc*_ (dashed line, identity).

### 2.7. Escape follows the macrophages per call, and collapse appears when the predator no longer replaces itself

The three hypotheses are three points of the same axis. Repeating the 1,000 iterations for nominal values of *k* from 9 to 5 in steps of 0.5 (same variability and random sequence) showed that escape rises steeply along this axis (Fig 9 and S10 Fig): no escape with *k* = 9, 1 of 1,000 with 8.5, and 0.5%, 1.2%, 3.8%, 8.3%, 17.5%, 29.2%, and 42.7% with 8, 7.5, 7, 6.5, 6, 5.5, and 5. Between 6 and 5, each half macrophage per call added 12–13 percentage points of escapes. Controlled lesions changed little along the axis (median viable bacilli on day 60 from 10^6.2^ to 10^6.6^, active macrophages from 10^5.7^ to 10^5.8^, and live neutrophils from 10^4.1^ to 10^4.5^), although the group widened from *k* = 6.5 with persistent lesions of 10^7^–10^9^ bacilli. Escaped lesions looked the same at every *k* (10^10.0^–10^10.6^ bacilli, 10^6.5^–10^6.6^ active macrophages, and 10^5.4^ live neutrophils on day 60): what *k* changes is how many lesions escape, not what an escaped lesion is like.

**Fig 9.**
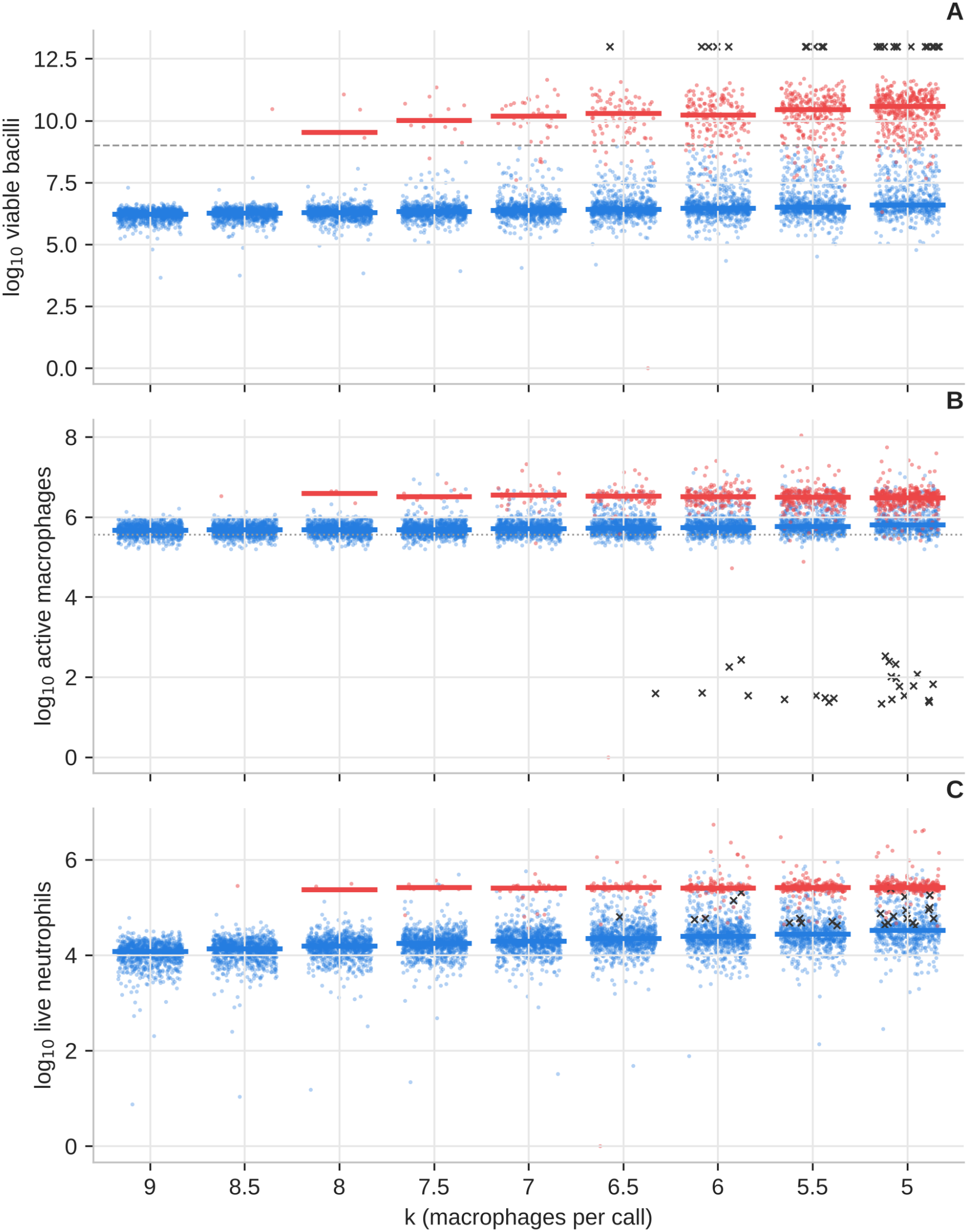
State of each lesion on day 60 along the axis of macrophages per call. (A) Viable bacilli, (B) active macrophages, and (C) live neutrophils on day 60 for nominal values of *k* from 9 to 5 (1,000 iterations per value; CV 20%). Each point is an iteration: blue, controlled lesions; red, lesions that escape by day 120; crosses, escapes with collapse of active macrophages. Horizontal bars mark the median of each group. The dashed line in A is the escape threshold (10^9^ bacilli), and the dotted line in B is *M*^*^ without Treg.

In a small subset of escapes, active macrophages collapsed below 10^4^ (0 escapes up to *k* = 7, and 1, 4, 5, and 14 with *k* = 6.5, 6, 5.5, and 5; at most 1.4% of the lesions and 3.3% of the escapes). Collapse had a single cause. All 19 collapses of H#2 and H#3 occurred in iterations whose sampled number of macrophages per call was below 1.25, and every iteration below 1.25 escaped with collapse. In 17 of them *k* was below 1: each foamy macrophage issued a call that brought less than one macrophage, so that the numerical response *k*_*ef*_ − 1 was negative and every predation event depleted the predator (Eq 55). In the remaining two (*k* = 1.14 and 1.19), the calls would have replaced the foamy macrophage without Treg, but the Treg action on the Th1 arm lowered the effective number to 0.96 and 0.99 by day 5. Collapse is therefore induced whenever *k*_*ef*_ = *k*/(1 + *θs*_*T*_*T*) < 1; with full Treg activation, the nominal *θs*_*T*_ = 0.25 extends the collapse region from *k* < 1 to *k* < 1.25, and *θ* = 1 extends it to *k* < 1.5. Collapsing lesions were the fastest escapes: active macrophages fell below 10^4^ between days 7 and 17, and the lesions reached 10^9^ bacilli between days 7.6 and 13.4. Collapse is thus not the usual route to escape (in the other 96.7% of escapes, macrophages remained high), but a distinct failure mode in which the predator, rather than its prey’s refuge, disappears.

### 2.8. Treg protect only when they spare the Th1 arm

To separate the two effects of Treg, the first 300 iterations of H#2 and H#3 were repeated without Treg and with different strengths (*s*_*T*_) and Th1 fractions (*θ*) (Table 3). Treg have opposite effects on the two arms. On the Th17 arm, they reduce the neutrophils of the calls and NETosis, and thus the necrosis that builds the refuge; on the Th1 arm, they reduce the macrophages of the calls, the efficiency of phagocytosis, and the activation of resident macrophages, and thus the capacity to erode the refuge. If Treg acted only on the Th17 arm (*θ* = 0), escapes would fall to about a third (from 41.7% to 14.3% in H#2 and from 60.3% to 26.3% in H#3). As *θ* increases, protection declines: with the nominal *θ* = 0.5, escapes are 25% (H#2) and 28% (H#3) lower than without Treg; with *θ* = 0.75, almost the same as without Treg; and with *θ* = 1, higher (47.3% and 65.3%). Treg thus switch from protective to harmful at *θ* ≈ 0.8, when their effect on the Th1 arm approaches their effect on the Th17 arm. With *θ* = 0.5, stronger Treg protected somewhat more (36.3%, 31.3%, and 26.3% escapes in H#2 with *s*_*T*_ = 0.25, 0.5, and 1), because the reduction of neutrophils weighs twice as much as that of macrophages. Treg did not delay escape (the median day of reaching 10^9^ stayed between days 18 and 22 in every combination), and collapses remained rare (1–5 of 300), increasing slightly with *θ* in H#3 (3 with *θ* = 0 and 5 with *θ* = 1).

**Table 3.**
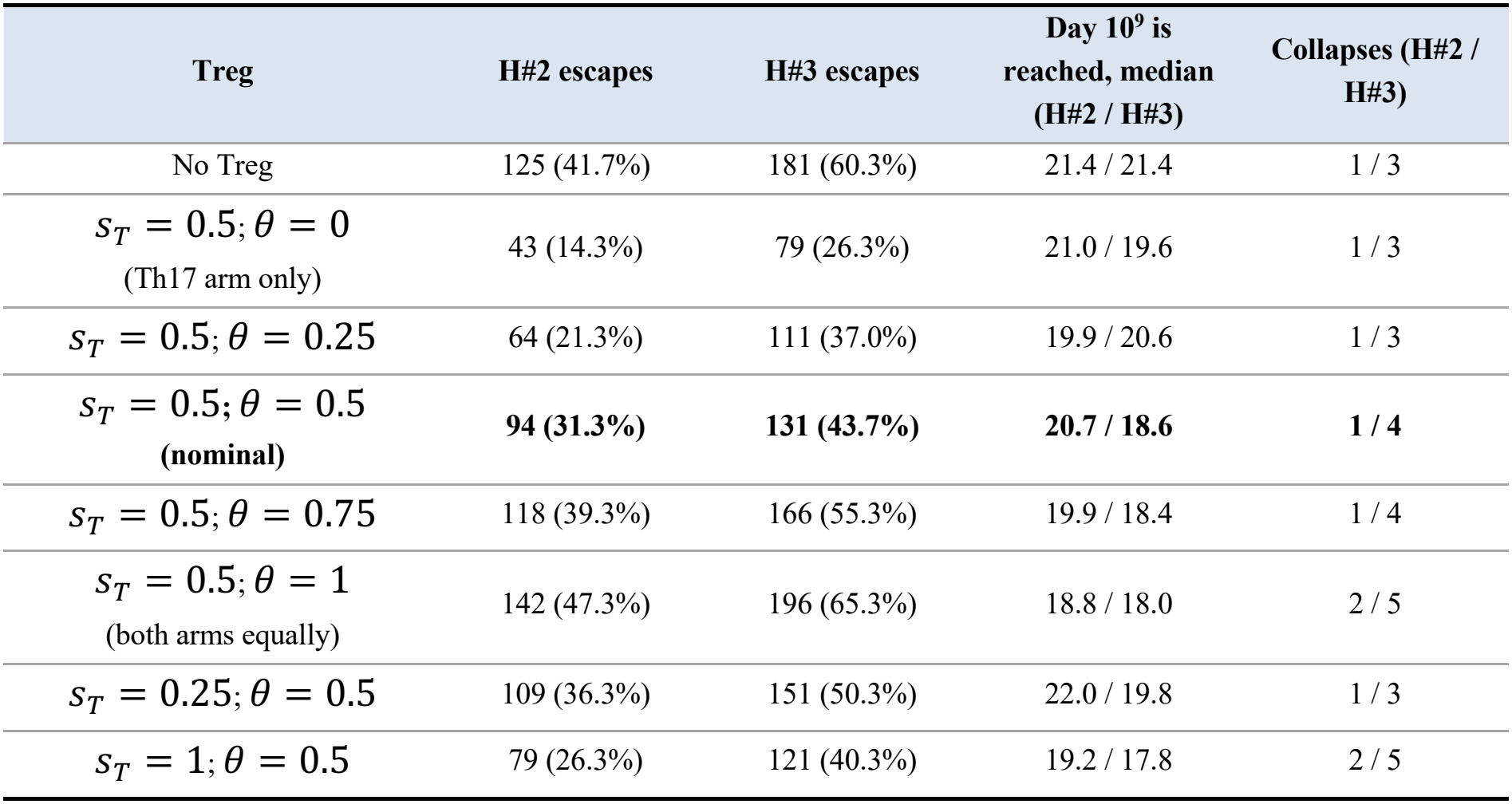
Escapes of H#2 and H#3 according to Treg (first 300 iterations per combination; CV 20%; 120 days).

| **Treg** | **H#2 escapes** | **H#3 escapes** | **Day 10<sup>9</sup> is reached, median (H#2 / H#3)** | **Collapses (H#2 / H#3)** |
|---|---|---|---|---|
| No Treg | 125 (41.7%) | 181 (60.3%) | 21.4 / 21.4 | 1 / 3 |
| *s<sub>T</sub>* = 0.5; *θ* = 0<br>(Th17 arm only) | 43 (14.3%) | 79 (26.3%) | 21.0 / 19.6 | 1 / 3 |
| *s<sub>T</sub>* = 0.5; *θ* = 0.25 | 64 (21.3%) | 111 (37.0%) | 19.9 / 20.6 | 1 / 3 |
| *s<sub>T</sub>* = 0.5**;** *θ* = 0.5<br>**(nominal)** | **94 (31.3%)** | **131 (43.7%)** | **20.7 / 18.6** | **1 / 4** |
| *s<sub>T</sub>* = 0.5; *θ* = 0.75 | 118 (39.3%) | 166 (55.3%) | 19.9 / 18.4 | 1 / 4 |
| *s<sub>T</sub>* = 0.5; *θ* = 1<br>(both arms equally) | 142 (47.3%) | 196 (65.3%) | 18.8 / 18.0 | 2 / 5 |
| *s<sub>T</sub>* = 0.25; *θ* = 0.5 | 109 (36.3%) | 151 (50.3%) | 22.0 / 19.8 | 1 / 3 |
| *s<sub>T</sub>* = 1; *θ* = 0.5 | 79 (26.3%) | 121 (40.3%) | 19.2 / 17.8 | 2 / 5 |

### 2.9. Lesion structure reproduces controlled and progressive granulomas

The volumes of each population allow the lesion to be drawn as concentric layers: inaccessible core, accessible necrosis (outer 300 µm of the necrotic mass), ring of foamy macrophages, and active macrophages with live neutrophils (Fig 10, S11 and S12 Figs, and S2 Table). In H#1, the initial necrosis is entirely accessible and is phagocytosed within days, as are the foamy macrophages that become necrotic; the lesion is a 1.6–2.2 mm mass of active macrophages with a thin ring of foamy macrophages. In the controlled H#2 lesion, a small core with 2·10^7^ bacilli is present on day 20, surrounded by foamy macrophages and a thick layer of active macrophages; it is eroded by day 40 and reforms by days 60–120 (2.3–2.4 mm). The controlled H#3 lesion already has a core with 3·10^8^ bacilli on day 20 and measures 3.6–3.7 mm on days 40–60.

**Fig 10.**
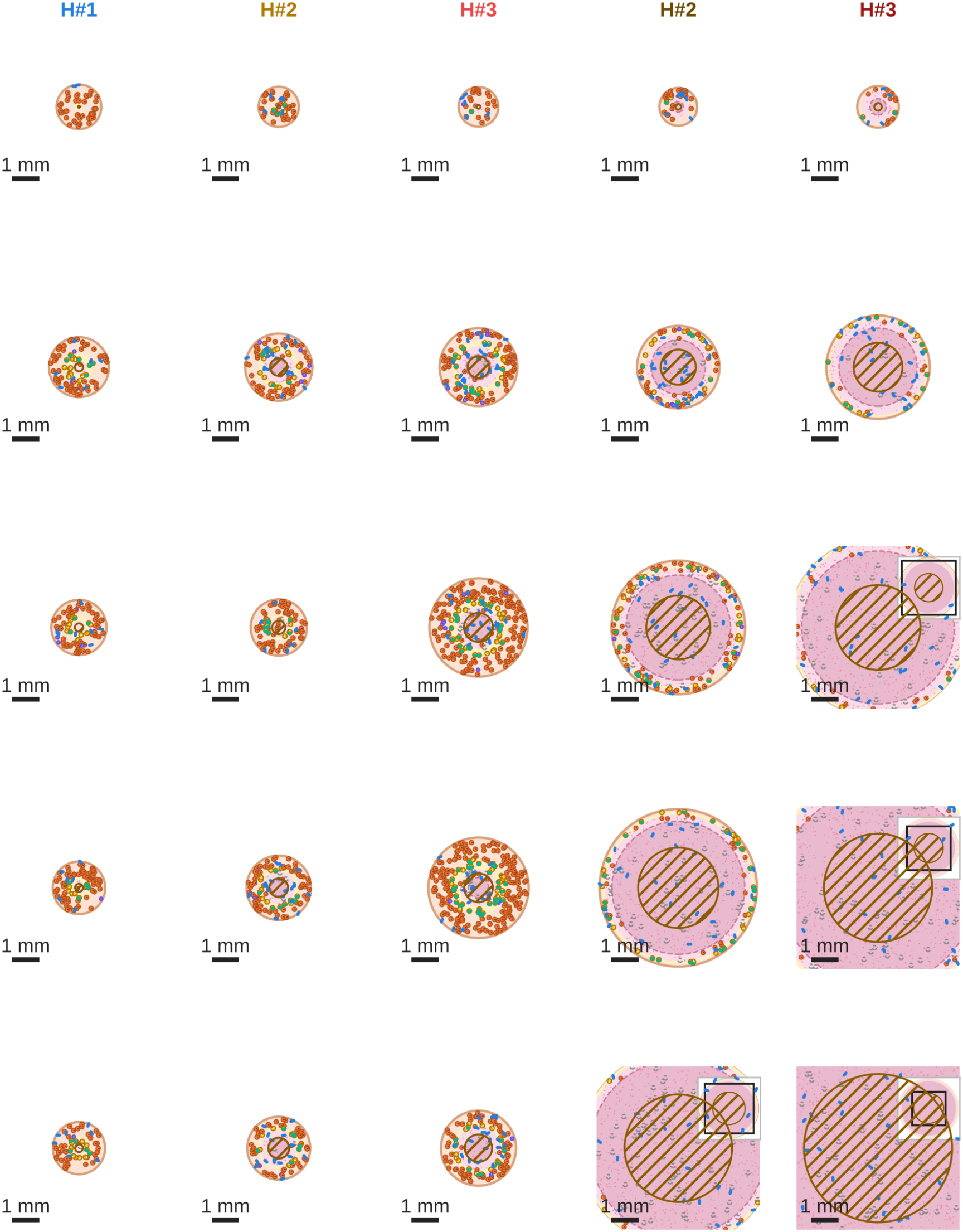
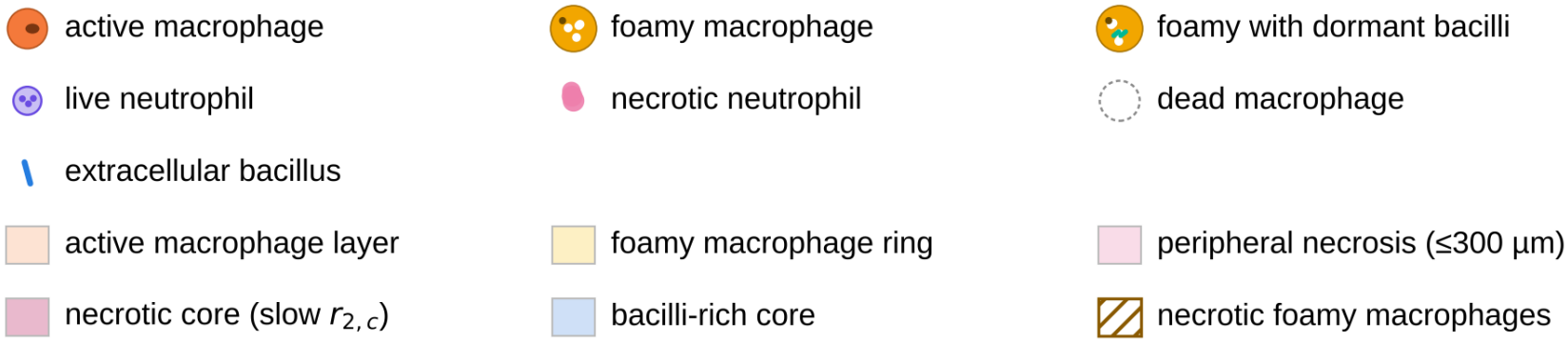
Lesion structure over time, drawn to scale. Each panel is a 6 × 6 mm field with a 1-mm scale bar. Rows, days 5, 20, 40, 60, and 120 (top to bottom). Columns, from left to right: nominal H#1, H#2, and H#3 lesions (controlled), and the representative escaping iteration of H#2 and of H#3 (the escape whose day of reaching 10^9^ bacilli is closest to the median). Layers from inside out: inaccessible necrotic core (dark pink; blue when rich in bacilli), accessible peripheral necrosis (light pink), ring of foamy macrophages (yellow), and layer of active macrophages (orange) with live neutrophils. The hatched circle is the area of necrotic foamy macrophages that remain in the necrotic mass. Lesions larger than the field are clipped, and the inset at the upper right shows them whole at a reduced scale, with the black square marking the field. Diameters and bacillary counts is given in S2 Table.

In escaped lesions, the inaccessible core grows to fill most of the lesion with extracellular bacilli, leaving only a rim of foamy and active macrophages: the escaped H#2 lesion measures 4.9 mm on day 40 and 7.2 mm on day 120, and the escaped H#3 lesion 6.5 mm and 10.7 mm, within the 5–12 mm range described in C3HeB/FeJ mice [18]. The layer order reproduces the necrosis–foamy interface–histiocyte sequence of human granulomas, with foamy macrophages carrying non-replicating bacilli at the interface [16,17], and the location of neutrophils distinguishes high-burden from low-burden granulomas, as in macaque granulomas [19].

### 2.10. Necrosis clearance, not bacterial killing, determines lesion fate

A global sensitivity analysis (Latin hypercube sampling of 25 parameters over ranges wider than the iteration variability, S3 Table, with partial rank correlation coefficients, PRCC; 1,000 samples per hypothesis) confirmed these mechanisms (Fig 11). Over these ranges, H#1 escaped in 7.1% of the samples and eliminated the infection in 11.1%, H#2 in 37.9% and 6.1%, and H#3 in 46.1% and 5.3%. In H#2 and H#3, escape depended mainly on the capacity of each macrophage to take up necrotic material (*n*_*E*_, PRCC −0.44 and −0.47), on the macrophages per call (*n*_*M*_, −0.39 and −0.44), on the fraction of the Treg effect acting on the Th1 arm (*θ*, +0.33 and +0.36), on the neutrophils of the calls (*n*_*N*_, +0.26 and +0.30; *p*_*N*_, +0.21 and +0.26), on NETosis saturation (*K*_*NET*_, +0.22 and +0.28), and on the rate of necrosis phagocytosis (*v*_*X*_, −0.24 and −0.21). *θ* also advanced the day of escape (PRCC −0.37 and −0.40), whereas the Treg strength *s*_*T*_ did not affect escape, because a stronger Treg effect reduces neutrophils but also macrophages, in the proportion *θ*, and Treg activation (*K*_*T*_, *τ*_*T*_) had no relevant effect.

**Fig 11.**
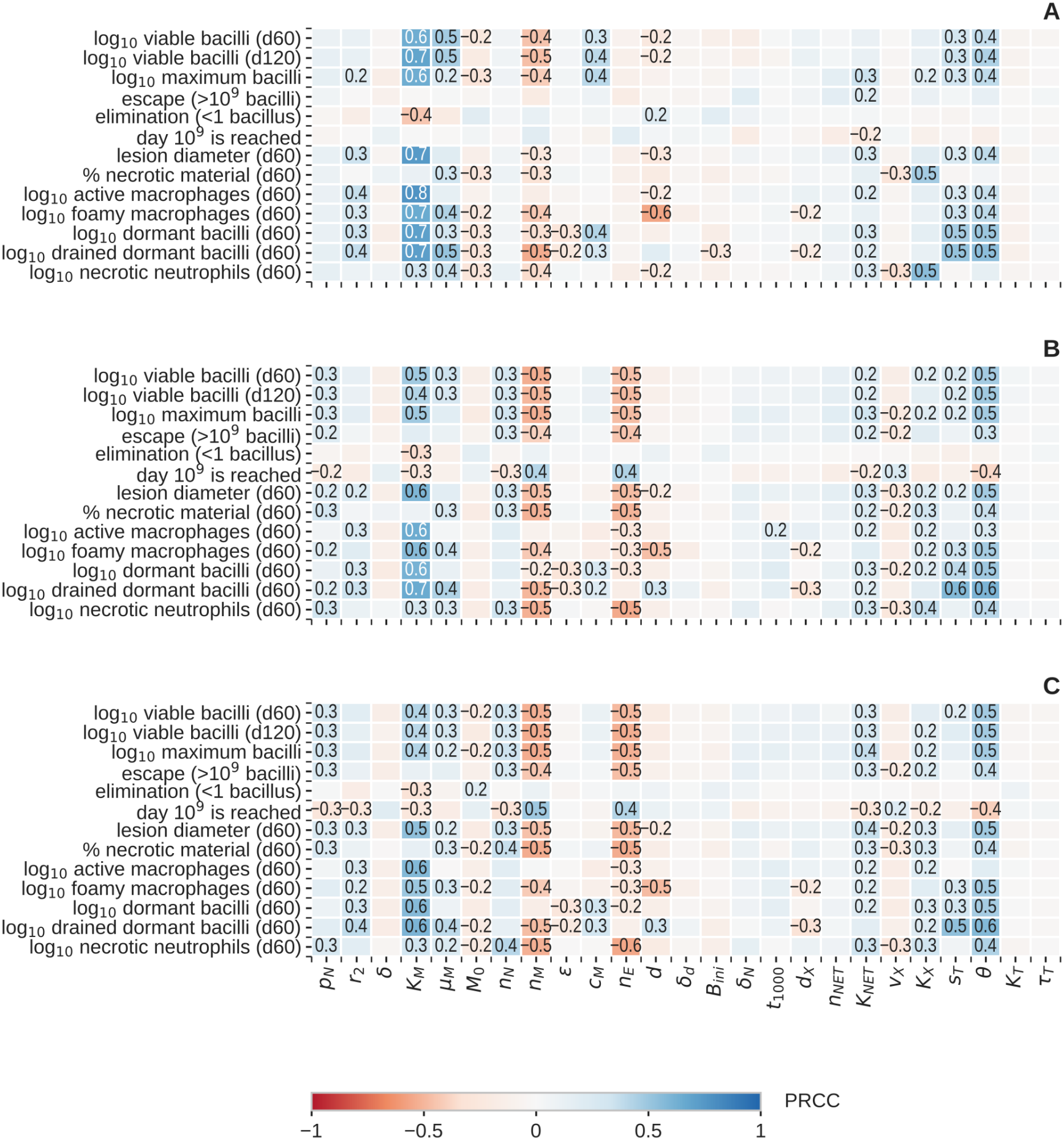
Global sensitivity analysis. PRCC between parameters (columns) and model outcomes (rows) for H#1 (A), H#2 (B), and H#3 (C); 1,000 Latin hypercube samples of 120 days per hypothesis over the ranges of S3 Table. Blue, positive; red, negative. Numbers mark PRCCs with |PRCC| ≥ 0.2 and p < 0.001.

In H#1, outcomes were dominated by the efficiency of bacillary phagocytosis (*K*_*M*_, PRCC +0.64 to +0.77 for bacilli, macrophages, lesion size, and dormant bacilli). The fraction of phagocytosed bacilli killed by activated macrophages (*ε*) affected only dormant and drained dormant bacilli (−0.23 to −0.29), and the initial bacillary load (*B*_*ini*_) affected only drained dormant bacilli in H#1 (−0.26): the dynamics quickly forget the size of the lesion at day 0.

A one-at-a-time analysis of eight rule parameters with 200 iterations per value (S13 and S14 Figs and S4 Table) gave the same picture. H#1 escaped only twice, in 1 of 200 iterations with half the foamy-macrophage induction and in 1 of 200 with a fourfold slower necrosis phagocytosis. In H#2 and H#3, requiring each macrophage to take up twice or three times as many bacilli and dead neutrophils before becoming foamy reduced escapes from 32% to 6% and 3% (H#2) and from 45% to 15.5% and 6% (H#3), and halving this requirement raised them to 87.5% and 92.5%. Faster necrosis phagocytosis reduced escapes from 69% (*v*_*X*_ = 0.125 h^−1^) to 25% (*v*_*X*_ = 2 h^−1^) in H#2 and from 81.5% to 37% in H#3, and deeper macrophage penetration from 43% (150 µm) to 25.5% (600 µm) and from 60% to 37%. Reducing bacterial killing from 90% to 50% changed neither escape nor viable bacilli. Slower peripheral growth (24-h doubling) delayed escape by about 14 days without preventing it, and only a very fast slowdown in the core (*t*_1000_ = 30 days) reduced escapes (to 20% and 32%). A grid of 12 values of macrophages per call by 5 values of killing efficiency (50–90%; 100 iterations per cell) showed identical rows (S15 Fig): escape did not depend on killing, whereas it rose from 0% with 8 or more macrophages per call to 1%, 22%, 28%, 36%, 60%, 88%, 93%, and 100% with 7, 6, 5.5, 5, 4, 3, 2, and 1. Of the two routes of the Th1 response, macrophage recruitment protects and microbicidal activation does not.

### 2.11. Foamy macrophages: alarm, reservoir, and exit route

Foamy macrophages connect the three processes that decide the fate of a lesion. First, they are the alarm: a macrophage turns foamy when it has phagocytosed *c*_*M*_ bacilli, and this conversion is the call that recruits new cells (Eq 38). The rate of foamy conversion is therefore the engine of the predator’s numerical response, (*k*_*ef*_ − 1)*F* (Eq 55), and *c*_*M*_ Sets the conversion efficiency of the Lotka–Volterra core, *e* = (*k*_*ef*_ − 1)/*c*_*M*_ (Eq 74).

In H#1, where control rests on predation, a larger bacillary capacity before conversion (fewer calls per phagocytosed bacillus) raised the bacillary burden (PRCC +0.33 to +0.40 for viable bacilli on days 60 and 120 and for the maximum). Each macrophage also holds a limited amount of necrotic material (*n*_*E*_), and this capacity is freed only when the macrophage turns foamy or is renewed (Eq 68). Making macrophages hold twice or three times as much bacilli and debris before turning foamy reduced escapes from 32% to 6% and 3% in H#2 and from 45% to 15.5% and 6% in H#3, whereas halving it raised them to 87.5% and 92.5% and caused one of the two H#1 escapes of the one-at-a-time analysis (S13 Fig). The global analysis attributes this effect to the necrotic capacity, *n*_*E*_, the strongest protective parameter for escape in H#2 and H#3 (PRCC −0.44 and −0.47) and for necrosis on day 60 (−0.50 and −0.54), whereas *c*_*M*_ affected only dormant and drained dormant bacilli in these hypotheses (+0.22 to +0.34).

Second, macrophages are a reservoir of dormant bacilli, and foamy macrophages are the door through which this reservoir returns. On day 60 of the nominal simulations, dormant bacilli carried by active and foamy macrophages outnumbered viable bacilli by a factor of 11 in H#1 (1.6·10^7^ versus 1.4·10^6^), 2.8 in H#2 (4.7·10^7^ versus 1.7·10^7^), and 4.3 in H#3 (2.3·10^8^ versus 5.3·10^7^). They re-enter the bacillary pool only when foamy macrophages become necrotic (Eq 41), and this release is what prevents sterilization: no iteration of any hypothesis eliminated the infection. Without necrosis of foamy macrophages (*d*_*X*_ = 0), the nominal H#3 lesion cleared the infection, H#2 ended with 2.5·10^6^ instead of 1.5·10^7^ bacilli on day 120, and among iterations 18.5% (H#2) and 23% (H#3) eliminated the infection while escapes fell to 20.5% and 32.5%; a fourfold faster necrosis raised escapes to 39% and 54% (S13 Fig). Necrotic foamy macrophages also add to the necrotic mass, although less than neutrophils: by day 120, 7.1·10^5^, 2.8·10^6^, and 1.2·10^7^ foamy macrophages had become necrotic in H#1–H#3.

Third, foamy macrophages are the exit route of the lesion. Peripheral foamy macrophages are drained toward the airways, and with them their dormant bacilli: by day 120, 1.4·10^7^, 6.5·10^7^, and 2.2·10^8^ dormant bacilli had left the nominal lesions of H#1–H#3 in this way, a continuous output that does not depend on whether the lesion is controlled. Faster drainage reduced the foamy macrophages of the lesion (PRCC −0.47 to −0.56) and increased drained dormant bacilli (+0.32), and a drainage of 50% every 6 h reduced escapes to 22.5% (H#2) and 35% (H#3) and allowed 11.5% and 13.5% of the iterations to clear the infection. In the lesion schematics, foamy macrophages form the ring between necrosis and the layer of active macrophages (Fig 10), and they accumulate in escaping lesions in parallel with bacilli (S9 Fig).

### 2.12. Calibration with experimental data

We calibrated the model with CaliPro [45,46] against two mouse experiments, each assigned to the corresponding hypothesis, with the day of onset of the adaptive response (*t*_0_) and the initial bacillary load (*B*_*ini*_) as additional calibrated parameters (Fig 12, S16 Fig, Table 4, and S5 Table). In C57BL/6 mice infected by low-dose aerosol, the IFN-*γ* response begins on day 16.4 ± 2.3 and the lung burden is then controlled between 10^5^ and 10^7^ bacilli [47]. Calibrating H#1 against these data converged in four iterations (from 26% to 81% of passing simulations). The calibration placed the onset of the response on days 14.6–17.5 (median 15.9), close to the measured day 16.4, reduced the initial load to 2.1·10^4^–5.3·10^5^ bacilli, and kept a proportion of calls with neutrophils of 0.12–0.30 (8.4–10.6 macrophages per call), which contains the nominal value. In C3HeB/FeJ mice infected intravenously, massive neutrophilic infiltration makes the burden exceed 5·10^8^ colony-forming units (CFU) by day 28 [18]. Calibrating H#3 reached 73% of passing simulations in eight iterations, with an onset on days 12.0–15.2 and, above all, a proportion of calls with neutrophils of 0.68–0.85 (1.8–3.8 macrophages per call), below the 5 of H#3 and in the region of the *k* axis where all lesions escape. In both experiments, phagocytosis scale, penetration depth, macrophage turnover, resident macrophages, core slowdown, peripheral growth, and necrosis phagocytosis kept calibrated ranges that contain their nominal values.

**Table 4.**
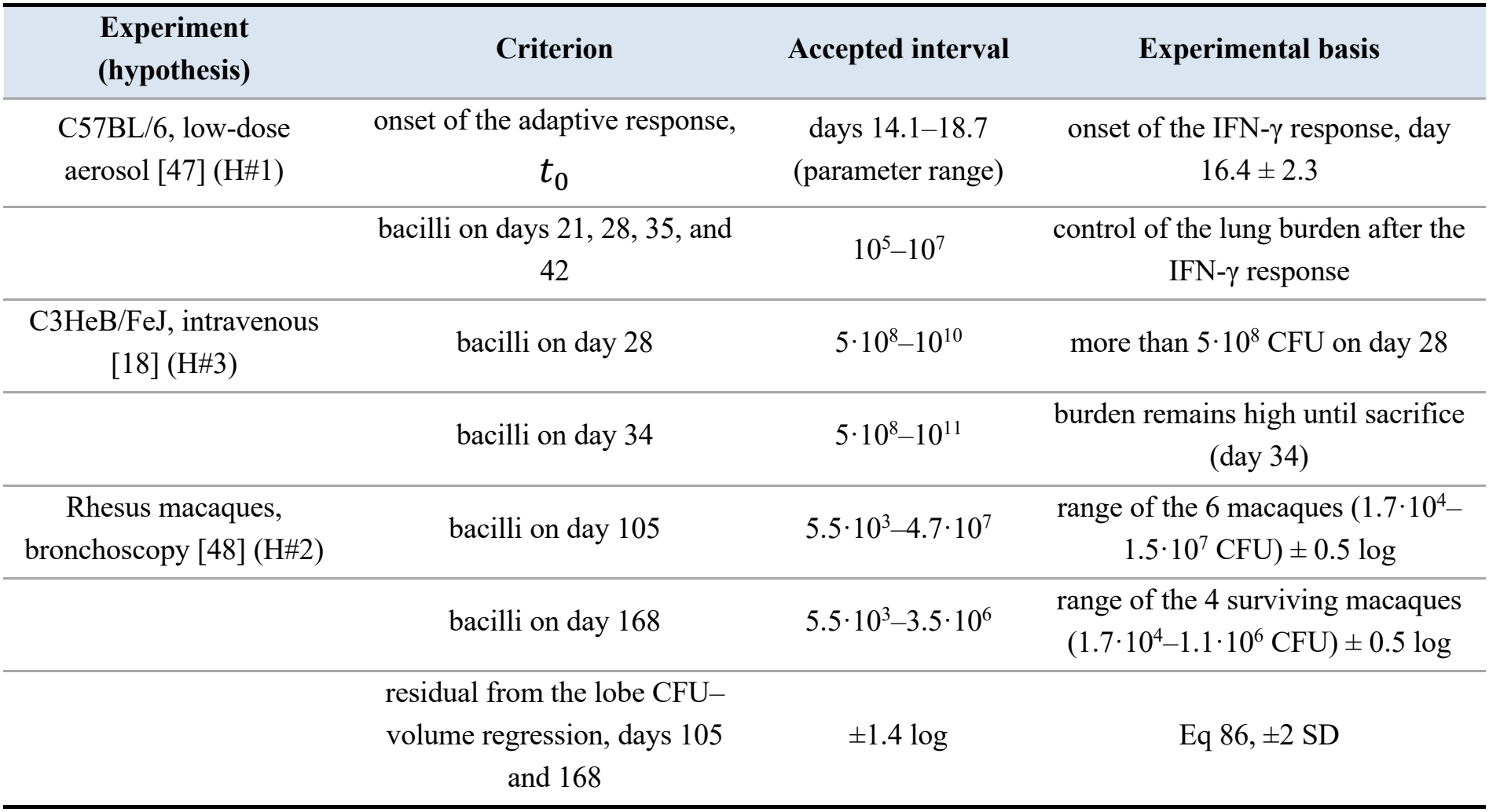
Calibration criteria. A simulation belongs to the pass set if it meets all the criteria of its experiment.

**Fig 12.**
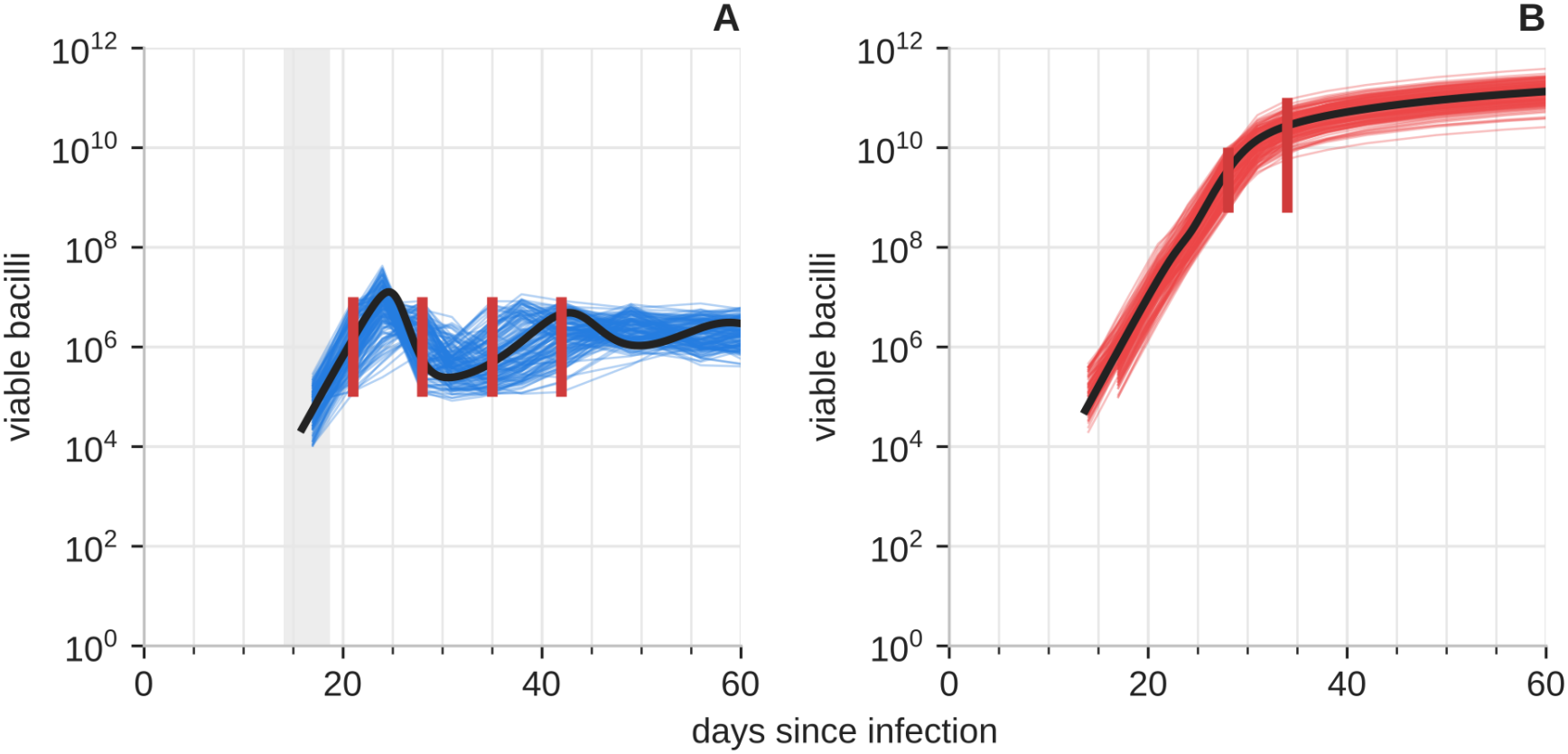
Calibration with mouse data. Viable-bacilli trajectories of the final CaliPro pass set (thin lines, 150 per experiment), in days since infection, for (A) C57BL/6 mice infected by low-dose aerosol [47], calibrated with H#1, and (B) C3HeB/FeJ mice infected intravenously [18], calibrated with H#3; each trajectory starts on its own day of onset of the adaptive response, *t*_*0*_. Solid black line, model with the median calibrated parameters; red bars, accepted intervals (Table 4); gray band in A, measured onset of the IFN-*γ* response.

We also attempted to calibrate H#2 against the relationship between lesion volume and CFU measured per lung lobe in rhesus macaques [48]. No simulation met all criteria in eight iterations (S17 and S18 Figs): the burden criteria on days 105 and 168 were often met (58% and 22% of simulations in the last iteration), but the lobe CFU–volume relationship almost never (4% and 0%). The lobe-level relationship requires a “lesion” of about 1 cm^3^ that keeps only 10^4^–10^6^ bacilli for months, which the model cannot produce without either controlling the infection too well or forming a refuge with a much higher burden.

### 2.13. A small fraction of Th17-skewed lesions explains human progression rates

Following the virtual-host approach of HostSim [34], we read the 1,000 iterations of each hypothesis as the repertoire of lesions that a host can harbor, with lesions evolving independently. A host develops active TB if at least one lesion escapes by day 120 (Eqs 87–88). Virtual hosts of 10 lesions drawn from the iterations matched the analytical expression (S19 Fig and S6 Table): 4.2% of hosts had active TB with 1% of H#3 lesions, 11.0% with 2.5%, 19.0% with 5%, and 34.2% with 10%. A human progression rate of 5–10% is thus compatible with 1.2–2.5% of H#3 lesions (or 1.8–3.6% of H#2 lesions) in hosts with 10 lesions, or 0.3–0.6% with 42 lesions, a number of granulomas typical of macaques [31]. Half of the hosts that progressed towards active TB did so by days 15–18 after the onset of the adaptive response. Latent hosts carried a median total burden of about 1.7·10^7^ bacilli, and no host cleared all its lesions, because no iteration eliminated the infection.

## 3. Discussion

We built a predator–prey model of the tuberculous lesion that starts with the adaptive response and found that the fate of a lesion is decided early, within its first three weeks, by a fragile balance between the necrosis that neutrophils deposit and the capacity of macrophages to clear it. The Th1/Th17 balance, expressed as the number of macrophages that each call of a foamy macrophage brings, sets both the numerical response of the predator and the necrosis load, and about one macrophage per call separates latency from progression. Treg, which appear as inflammation develops, shift this balance in either direction depending on how much they restrain the Th1 arm, and when they push the effective number of macrophages per call below one, the predator collapses. Foamy macrophages link these processes, as they trigger recruitment, limit debris clearance, and store and release dormant bacilli. Bacterial killing by activated macrophages does not influence the outcome.

### A fragile equilibrium and a short window

Three features make the early lesion fragile. First, the threshold is close: with nominal parameters, lesions are controlled with 4.9 macrophages per call and escape with 4.8, and H#2 and H#3 lie 13% and 3% above the threshold. A CV of 20% in local parameters, a modest heterogeneity for lesions within the same lung, is enough to send 29–43% of them to the escaping side.

Second, the decision is quick: escapes began, in most cases, on the first day of the adaptive response, and 85% of escaping lesions crossed 10^9^ bacilli by day 28.

Third, the window coincides with the delayed arrival of regulation. Treg activity needs one to two weeks to approach its plateau, so the first calls carry a composition close to the unregulated one, with more neutrophils than later calls; this is the period in which NETosis also contributes most of the neutrophils that saturate the macrophages’ clearance capacity.

Together with the observation that encapsulation can be completed when lesions are about 2 mm in size [24], these results suggest that a lesion has only a few weeks to grow out of control: escaping lesions measured about 3 mm when they reached 10^9^ bacilli, and lesions that remained controlled during this period rarely escaped later (fewer than 1% of the escapes occurred after day 60). This early timing agrees with the concentration of progression in the first year after infection [21–23], with the proposal that rapid enlargement requires a sudden neutrophilic infiltration [18,25], and with the early immune events that predict host fate in HostSim [34].

### Treg: a double-edged regulation

Treg are usually viewed as a brake on protective immunity during tuberculosis [26–28] and as a brake on immunopathology [29]. In our model, both views hold, and the net result depends on the partition of their effect between the two arms. Restraining the Th17 arm reduces the neutrophils that build the refuge; restraining the Th1 arm reduces the macrophages that erode it. Treg are protective only as long as the effect on the Th1 arm is clearly smaller than the effect on the Th17 arm (*θ* < 0.8), and with *θ* = 0 they would prevent about two thirds of the escapes in H#2 and more than half in H#3. The sensitivity analysis placed *θ* among the most influential parameters for escape, whereas Treg strength and activation hardly mattered. A therapeutic implication follows: interventions that modulate Treg would be beneficial only if they preferentially dampen neutrophil recruitment, and their effect on macrophage recruitment should be considered explicitly. Treg also promote efferocytosis during the resolution of inflammation [30], a protective effect on the clearance side of the balance that our model does not include and that would favor the protective reading.

### Induction of collapse

The model distinguishes two routes to escape. In the usual route, which accounts for more than 96% of the escapes, macrophages remain abundant, and even more numerous than in controlled lesions, but the bacilli are out of their reach. In the second route, the predator itself disappears. Collapse is induced when the effective numerical response becomes negative, *k*_*ef*_ < 1: each foamy macrophage is then replaced by less than one macrophage, and predation depletes the predator. Treg acting on the Th1 arm move the onset of this regime from one to 1 + *θs*_*T*_ macrophages per call, so that regulation can convert a barely positive response into a collapsing one. Collapse requires an extremely Th17-skewed balance and, in our simulations, was rare; collapsing lesions, however, were the fastest escapes, reaching 10^9^ bacilli in 8–13 days. In ecological terms, this is the classical condition under which a predator without a positive numerical response cannot persist on its prey and is sustained only by immigration, here the activation of resident macrophages, which is itself reduced by Treg.

### A Lotka–Volterra model in a precise sense

The LV-TB model contains the four processes of the classical model (autonomous prey growth, mass-action predation, numerical response, and predator mortality), each with an identifiable equation, and it satisfies Kolmogorov’s conditions as long as each call brings more than one effective macrophage [40]. Because peripheral bacilli remain far below the half-saturation constant, predation is linear, and the model is a variant of the original Lotka–Volterra system rather than of the Rosenzweig–MacArthur model [49]; in the Th1-dominated hypothesis, the full model and the two-equation core are practically indistinguishable (Fig 1). The additions that matter are classical extensions: an inflow of IFN-*γ*-activated resident macrophages, which turns neutral cycles into a damped spiral, and a prey refuge [42,44].

The refuge is unusual in three ways: prey reproduce in it, so it can make them grow rather than merely protect them; its size is set by neutrophils and NETosis; and exit from it depends on the predator, which erodes its walls. A precise name for the model is therefore a Lotka–Volterra-type predator–prey model with predator immigration and a dynamic prey refuge eroded by the predator. The slowdown of growth in the refuge makes escaped lesions tend toward a high burden of practically non-replicating bacilli, consistent with Mitchison’s classical description of bacillary subpopulations [50] and with current methods to identify non-replicating Mtb [51].

### Neutrophils as habitat modifiers

In ecological terms, neutrophils are a second consumer with a numerical response of its own (NETosis) but no killing capacity, whose main effect is to modify the habitat of the prey. This view agrees with experimental evidence that neutrophilic infiltration drives progressive tuberculosis in C3HeB/FeJ mice [18], that NETs promote extracellular growth and caseation [8–11], and that neutrophils located in the granuloma center mark high-burden granulomas [19]. GranSim simulations found that neutrophils around the caseum mark high-burden granulomas and that neutrophil depletion has opposite effects depending on the granuloma [33]; in our model, the caseum is a refuge in which bacilli still replicate during the first weeks rather than a sink, which makes early neutrophil accumulation consistently harmful.

### Foamy macrophages: the hinge between control and persistence

In the model, foamy macrophages are not an end stage of the macrophage but the point where its three functions meet. Their formation issues the calls that sustain the predator, so the threshold for turning foamy is, in practice, the threshold for recruitment. Their limited capacity for necrotic material, renewed only when they turn foamy, sets how much debris the predator can clear, which was the most protective rule in both sensitivity analyses. And their death and drainage decide what happens to the dormant bacilli that activated macrophages leave behind. Necrosis of foamy macrophages returns these bacilli to the lesion and is the reason why no lesion was sterilized, consistent with the view of foamy macrophages as a nutrient-rich reservoir for bacillary persistence [16] and with their role in the progression of the human granuloma [13,17]. Drainage, in contrast, exports them toward the airways, where the aerosolization of dormant bacilli carried by them during the collapse of small airways [14] would allow endogenous reinfection and prolong latent infection [15]. The model thus reconciles two apparently opposite roles: foamy macrophages protect by triggering recruitment and removing debris, and they sustain infection by storing and releasing non-replicating bacilli. A prediction follows: interventions that accelerate the clearance of foamy macrophages by drainage or efferocytosis, rather than their necrosis, should favor sterilization of controlled lesions, whereas those that increase their necrosis should favor both persistence and escape.

### Th1 protection through recruitment rather than killing

The most counterintuitive result is that bacterial killing by activated macrophages has no effect on escape, in the global and one-at-a-time analyses and in the Th1/Th17 grid. Protection by the Th1 response would come from macrophage recruitment and from limiting neutrophilic inflammation. This is consistent with observations that protection does not always correlate with IFN-*γ* levels, that IFN-*γ* restrains Th17 differentiation, and that part of its protective role may lie in limiting pathological neutrophil accumulation [7], and with the finding that an earlier IFN-*γ* response is not sufficient to control infection in mice [47]. It also suggests why the human pattern of more IFN-*γ*-producing cells in latency and more IL-17-producing cells in active disease [7] could be causal rather than merely correlative.

### Relation to previous models

LV-TB is an ordinary differential equation model of a single lesion, but it includes an explicit geometry (inaccessible core, accessible necrosis, foamy ring, and periphery) usually found only in agent-based granuloma models [31]. It inherits most biological values from our earlier agent-based model of the mouse lung [35]: bacillary doubling of 16–24 h, a neutrophil lifetime of a few hours, foamy macrophages formed by phagocytosis of cell debris, non-replicating bacilli, and drainage of foamy macrophages toward the airways. The main departure is that growth during the adaptive phase is extracellular: because activated macrophages kill most of the bacilli they phagocytose, sustained multiplication can occur only outside them, and fast growth is restricted to the oxygenated periphery while core bacilli become progressively non-replicating. Compared with HostSim [34], which links granulomas to a lymph node and blood, our virtual hosts are simpler, but they reach a similar conclusion: host fate is decided early, by a minority of lesions. Unlike HostSim, no lesion in our model is sterilized, because dormant bacilli released by necrotic foamy macrophages maintain a continuous source of bacilli; the sterilization of granulomas that is common in macaques [52] would require additional killing mechanisms or an explicit innate phase. As in the calibration examples of Nanda and Kirschner [46], parameters that balance each other, such as peripheral growth and the encounter rate, enter together in the predator threshold and cannot be identified separately from bacterial loads alone.

### Testable predictions

The model makes several predictions. First, the effective neutrophil:macrophage ratio of the cells recruited to early lesions, rather than the magnitude of IFN-*γ* production, should predict which lesions progress, with a threshold between lesions in which recruited macrophages predominate and lesions in which neutrophils outnumber them.

Second, the fate of a lesion should be readable within the first three to four weeks after the onset of adaptive immunity, and lesions that cross about 3 mm in that period should be those with neutrophil-rich cores.

Third, interventions that enhance the clearance of necrotic material or reduce NETosis-driven recruitment should prevent progression even when bacterial killing is unchanged, whereas interventions that only increase killing should have little effect.

Fourth, progressive lesions should contain more, not fewer, macrophages than controlled ones at the time of escape, except for a minority of extremely neutrophilic lesions in which the macrophage population collapses.

Fifth, the protective or harmful effect of Treg depletion or expansion should depend on whether Treg in the lesion restrain neutrophil recruitment more than macrophage recruitment.

### Limitations

Several rules are hypotheses without direct quantitative support: the capacity of macrophages for necrotic material, the form of core erosion, the semilogarithmic slowdown of growth in the core, the rates of drainage and necrosis of foamy macrophages, and the partition of the Treg effect between the two arms. The model starts when the adaptive response is established, with an assumed lesion of 10^6^ bacilli; the sensitivity analysis shows that the dynamics quickly forget this initial size, but the innate phase, and with it the possibility of early sterilization, is not represented. The model is not spatial; it represents a single lesion without dissemination, coalescence [53], lymphocytes, fibrous capsule, or vasculature, and lesions in a host are independent. Encapsulation is not modeled explicitly: we compare the timing and size of escape with the encapsulation size reported in minipigs [24], and an explicit capsule that limits growth would sharpen the window rather than change its timing. The Th1/Th17 balance and the Treg effect are represented through the composition of the calls and a few effective parameters, without explicit cytokines. The scale parameters correspond to the mouse lung; the macaque lobe data could not be reproduced, and calibration with primate data will require per-granuloma measurements [52]. Finally, some parameters cannot be identified separately, and the calibrated intervals should be read as regions compatible with the data [46].

### Conclusions

LV-TB translates the progression of a tuberculous lesion into the language of predator–prey ecology. Active tuberculosis does not appear because macrophages stop controlling the bacilli within their reach, but because neutrophils, amplified by NETosis, build a refuge where bacilli grow out of that reach, and this happens during a short window at the start of the adaptive response, before encapsulation and before regulation is fully established. Whether the refuge forms depends on a fragile effective balance between macrophage and neutrophil recruitment, which Treg can tilt toward protection or toward escape, and, at the extreme, toward the collapse of the macrophage defense. Foamy macrophages sit at the center of this balance: their formation triggers recruitment, their capacity for necrotic material sets how fast the refuge is cleared, and their necrosis releases the dormant bacilli that keep every lesion from being sterilized, whereas their drainage exports these bacilli toward the airways. Strategies that shift this early balance toward macrophage recruitment, enhance necrosis clearance, or favor the removal of foamy macrophages over their necrosis, rather than bacterial killing alone, may be the most effective way to prevent progression.

## 4. Materials and methods

### 4.1. Model overview

The model follows one lesion in hours from the onset of the adaptive response (*t* = 0) to day 120 (day 60 in the nominal figures). The state of the lesion is described by 17 variables (Table 5 lists the parameters): core bacilli *B*_*c*_, peripheral bacilli *B*_*p*_, bacilli inside neutrophils *B*_*n*_, active macrophages *M*_*a*_, foamy macrophages *M*_*F*_, dead macrophages *M*_*dead*_, live neutrophils *N*, necrotic neutrophils *N*_*X*_, phagocytosed necrotic neutrophils *N*_*F*_, Treg activity *T*, dormant bacilli *D*, killed bacilli *K*, drained foamy macrophages *M*_*F,dr*_, drained dormant bacilli *D*_*dr*_, mean residence time of core bacilli *a*_*c*_, necrotic foamy macrophages *M*_*F,X*_, and necrotic-material load of active macrophages *Q*. The three hypotheses differ only in the proportion of calls that bring neutrophils, *p*_*N*_. Below, every equation is written on its own line and numbered; the code (S1 Code) follows the same notation.

**Table 5.** Model parameters.

| **Symbol** | **Value** | **Meaning** | **Eq** | **Source** |
|---|---|---|---|---|
| *B<sub>ini</sub>* | 10<sup>6</sup> | bacilli at the onset of the adaptive response | 1 | assumption |
| *x<sub>f</sub>* | 0.19 | fraction of initial bacilli that are extracellular | 1 | assumption |
| *n* | 64 | bacilli in a macrophage when it bursts | 3 | [35] |
| *p<sub>N</sub>* | 0.250 / 0.542 / 0.583 | proportion of calls with neutrophils (H#1 / H#2 / H#3; *k* = 9 / 5.5 / 5) | 7 | hypotheses |
| *n<sub>N</sub>*, *n<sub>M</sub>* | 20, 12 | neutrophils or macrophages per call (cells needed to surround a macrophage) | 7, 8 | geometry |
| *c<sub>M</sub>* | 192 | bacilli phagocytosed before becoming foamy | 38 | assumption |
| *ε* | 0.90 | fraction of phagocytosed bacilli killed | 11, 28 | assumption |
| *ϕ* | 0.64 | packing fraction | 15 | assumption |
| *δ* | 300 µm | macrophage penetration depth into necrosis | 18 | fitted |
| *δ<sub>d</sub>* | 300 µm | depth of the drainable periphery | 20 | assumption |
| *s<sub>T</sub>* | 0.5 | strength of the Treg effect (Th17 arm) | 24 | fitted |
| *θ* | 0.5 | fraction of the Treg effect acting on the Th1 arm | 25 | fitted |
| *K<sub>T</sub>* | 10<sup>3</sup> neutrophils | Treg half-activation | 23 | assumption |
| *τ<sub>T</sub>* | 3 days | Treg activation time constant | 61 | assumption |
| *v* | 3,600 h<sup>−1</sup> | maximum phagocytosis rate | 32 | assumption |
| *K<sub>M</sub>* | 3·10<sup>10</sup> | phagocytosis scale (*v*/*K<sub>M</sub>*, encounter rate) | 31 | fitted |
| *m<sub>X</sub>* | 3 | neutrophil units per dead macrophage | 34 | assumption |
| *v<sub>X</sub>* | 0.5 h<sup>−1</sup> | maximum phagocytosis of necrotic material | 35 | assumption |
| *K<sub>X</sub>* | 10<sup>6</sup> | half-saturation of necrosis phagocytosis | 35 | assumption |
| *n<sub>E</sub>* | 3 | necrotic capacity of a macrophage (3 neutrophils or 1 dead macrophage) | 35 | assumption |
| *f<sub>D</sub>* | 0.1 | bacillary capacity filled by a dead macrophage | 38 | assumption |
| *d*, *d<sub>X</sub>* | −ln(0.95)/6 h<sup>−1</sup> | drainage and necrosis of foamy macrophages (5% every 6 h) | 39, 40 | assumption |
| *δ<sub>N</sub>* | ln2/2 h<sup>−1</sup> | neutrophil death rate | 42 | [35] |
| *n<sub>NET</sub>* | 12 | neutrophils recruited per NETosis event (cells needed to surround a neutrophil) | 44 | geometry |
| *K<sub>NET</sub>* | 3·10<sup>3</sup> | saturation of NETosis recruitment | 44 | fitted |
| *B<sub>max</sub>* | 10<sup>13</sup> | global ceiling of bacilli | 45 | assumption |
| *r*<sub>2</sub> | ln2/16 h<sup>−1</sup> | peripheral extracellular growth rate | 53 | [35] |
| *t*<sub>1000</sub> | 120 days | core residence time at which *T<sub>c</sub>* reaches *T<sub>max</sub>* | 47 | assumption |
| *T<sub>max</sub>* | 1,000 h | maximum core doubling time | 47 | assumption |
| *μ<sub>M</sub>* | 1/6 days<sup>−1</sup> | turnover of active macrophages | 55 | assumption |
| *M*<sub>0</sub> | 10<sup>5</sup> | pool of resident macrophages activated by IFN-γ | 55 | assumption |

### 4.2. Initial conditions: the lesion at the onset of the adaptive response

At *t* = 0 the lesion contains *B*_*ini*_ = 10^6^ bacilli, a fraction *x*_*f*_ = 0.19 of which are extracellular:

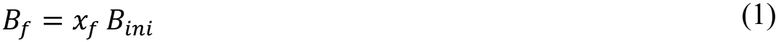

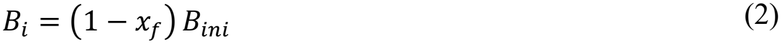

where *B*_*f*_ and *B*_*i*_ are the extracellular and intracellular bacilli. An infected macrophage bursts when it contains *n* = 64 bacilli; with exponential intracellular growth, the mean load of an infected macrophage is

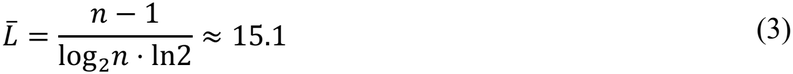

so that the infected and dead macrophages at *t* = 0 are

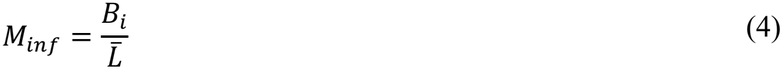

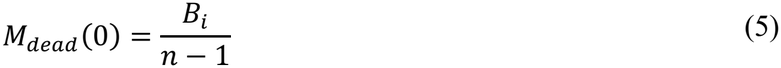

Each infected or dead macrophage issues a call when the adaptive response starts, and the number of calls is

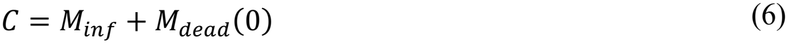

The size of a call is set by geometry: a call brings the number of cells needed to surround the calling cell completely, so that the newcomers envelop it. For cells of the same size, such as macrophages of 20 µm around a macrophage, this is the kissing number of equal spheres, 12; for neutrophils of 12 µm around a macrophage of 20 µm, each neutrophil in contact occupies a cap of angular radius *arcsin*[6/(10 + 6)] ≈ 22° on the macrophage, and about 20 of them are needed to surround it. Each call thus brings *n*_*N*_ = 20 neutrophils with probability *p*_*N*_ or *n*_*M*_ = 12 macrophages otherwise; over many calls, the lesion receives a mixture of both in the proportion *p*_*N*_, so that the mean number of macrophages per call is

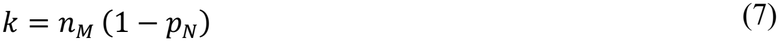

and the initial neutrophils and active macrophages are

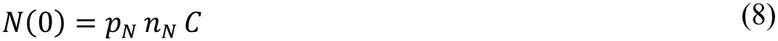

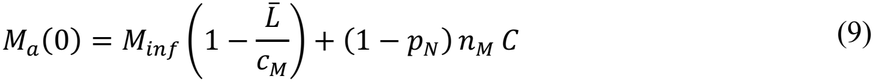

The infected macrophages are activated by IFN-*γ*: the share of them that is already full becomes foamy, and their intracellular bacilli are processed with a killing fraction *ε* = 0.9:

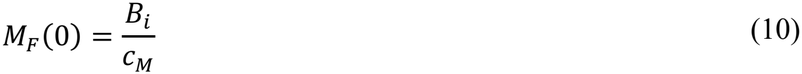

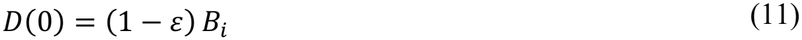

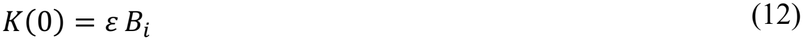

where *c*_*M*_ = 192 is the number of bacilli a macrophage phagocytoses before becoming foamy. Extracellular bacilli are split between the core and the periphery according to the accessible fraction of the initial necrotic mass, *f*_*a*_ (Eq 18):

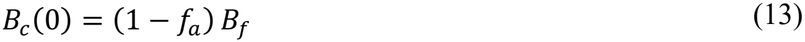

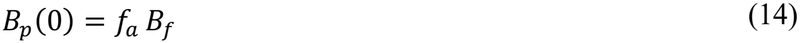

All other variables are zero at *t* = 0.

### 4.3. Lesion geometry and the inaccessible core

The lesion volume is the sum of cell volumes divided by a packing fraction *ϕ* = 0.64:

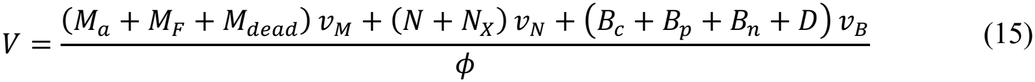

with spherical macrophages of 20 µm (*v*_*M*_), neutrophils of 12 µm (*v*_*N*_), and cylindrical bacilli of 0.4 × 3 µm (*v*_*B*_). Necrotic neutrophils and dead macrophages form a necrotic mass of volume and equivalent radius

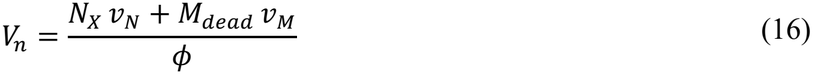

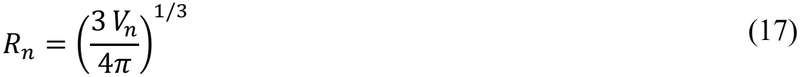

into which macrophages penetrate a depth *δ* = 300 µm. The accessible fraction of the necrotic mass is

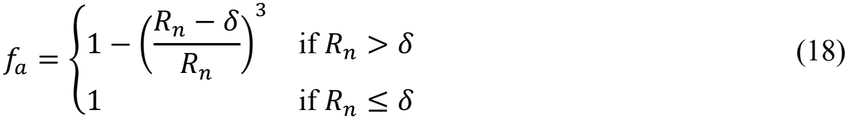

and the peripheral fraction of the lesion from which foamy macrophages can be drained, *f*_*p*_, is computed in the same way with the lesion radius *R* and a drainage depth *δ*_*d*_ = 300 µm:

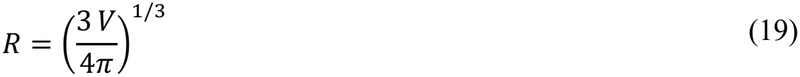

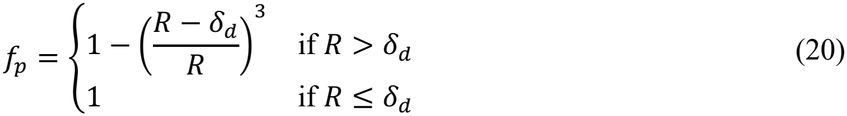

The inaccessible core has volume

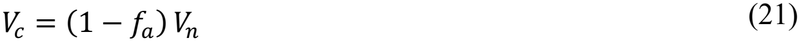

and its sensitivity to changes in the necrotic volume is

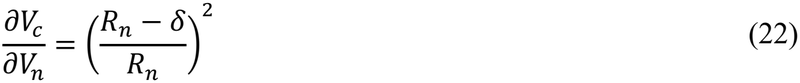

### 4.4. Regulatory T cells

Treg are activated by inflammation, measured as the number of live neutrophils, with half-activation at *K*_*T*_ = 10^3^ neutrophils:

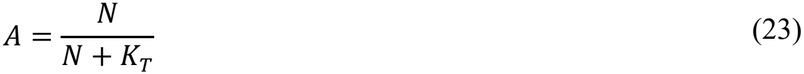

Treg activity *T* relaxes toward *A* with a time constant *τ*_*T*_ = 3 days (Eq 61); since *T*(0) = 0, Treg appear progressively during the first days of the adaptive response. Treg act on the Th17 arm with strength *s*_*T*_ = 0.5 and on the Th1 arm with a fraction *θ* = 0.5 of that strength, through the factors

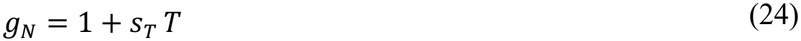

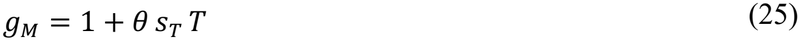

The effective numbers of macrophages and neutrophils per call are

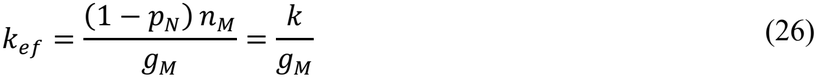

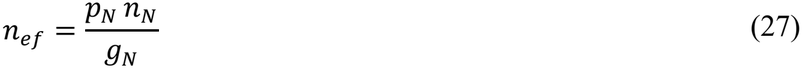

and the Th1 arm also reduces the killing fraction, the phagocytosis efficiency, and the activation of resident macrophages:

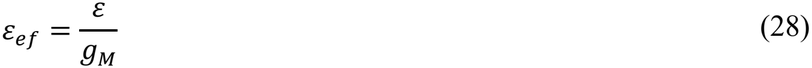

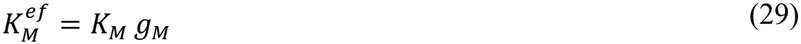

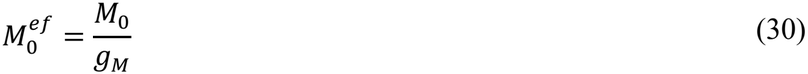

NETosis recruitment is divided by *g*_*N*_ (Eq 44). Without Treg, *g*_*N*_ = *g*_*M*_ = 1.

### 4.5. Phagocytosis of bacilli, foamy macrophages, and calls

Active macrophages and live neutrophils phagocytose peripheral bacilli with a saturating (Holling type II) response [41], whose saturation term is

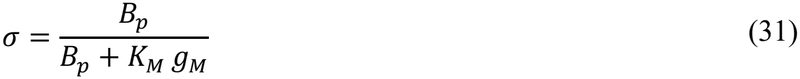

so that the bacilli phagocytosed per hour by macrophages and neutrophils are

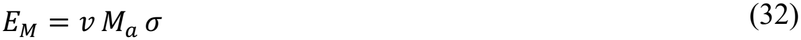

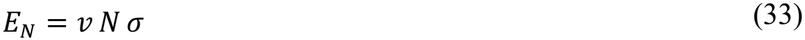

with *v* = 3,600 h^−1^ (one bacillus per second and cell at saturation) and *K*_*M*_ = 3 ⋅ 10^10^. Necrotic material is counted in neutrophil units, a dead macrophage being equivalent to *m*_*X*_ = 3 neutrophils:

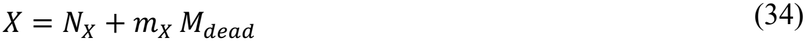

Active macrophages phagocytose accessible necrotic material with a search time (half-saturation *K*_*X*_ = 10^6^), a handling time (1/*v*_*X*_, with *v*_*X*_ = 0.5 h^−1^), and a limited capacity of *n*_*E*_ = 3 neutrophil units per macrophage, so that the material phagocytosed per hour is

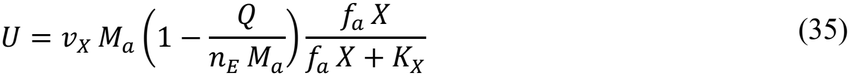

of which necrotic neutrophils and dead macrophages (efferocytosis) are, respectively,

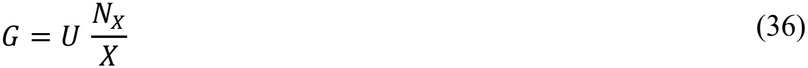

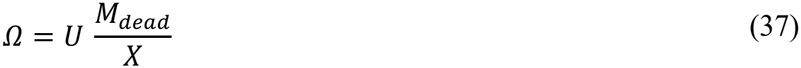

A macrophage becomes foamy, and issues a call, when it has phagocytosed *c*_*M*_ = 192 bacilli; a phagocytosed dead macrophage fills only a fraction *f*_*D*_ = 0.1 of this bacillary capacity. The rate at which foamy macrophages form, and calls are issued, is

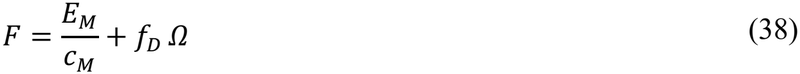

Foamy macrophages in the periphery are drained toward the airways (5% every 6 h) and all foamy macrophages become necrotic (5% every 6 h), at rates

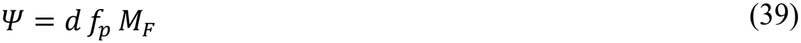

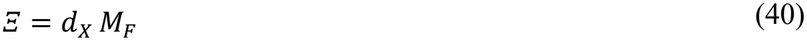

with *d* = *d*_*X*_ = −ln(0.95)/6 h^−1^. Necrotic foamy macrophages release their dormant bacilli at rate

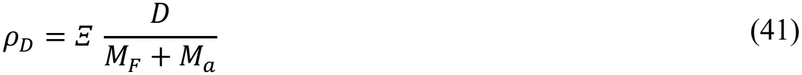

### 4.6. Neutrophils and NETosis

Neutrophils die at rate *δ*_*N*_ = ln2/2 h^−1^ (half-life 2 h), releasing the bacilli they carry at rate

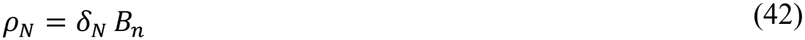

The fraction of neutrophils that are infected, assuming a Poisson distribution of bacilli among neutrophils, is

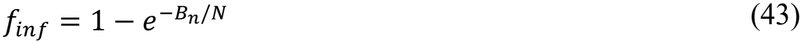

and each infected neutrophil that dies by NETosis recruits up to *n*_*NET*_ = 12 new neutrophils, the number of neutrophils needed to surround a neutrophil of the same size (the kissing number of equal spheres), with saturation at *K*_*NET*_ = 3 ⋅ 10^3^ neutrophils and Treg control:

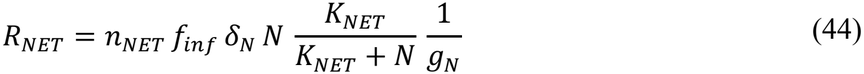

### 4.7. Growth, slowdown in the core, and erosion

All bacilli share a global ceiling *B*_*max*_ = 10^13^, and core bacilli are also limited by the space of the core:

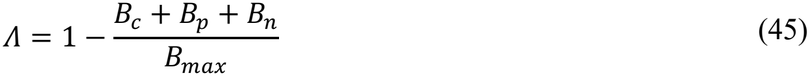

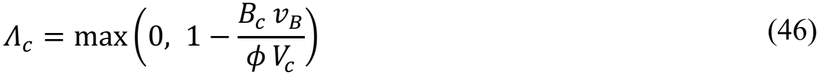

Peripheral bacilli double every 16 h (*r*_2_ = ln2/16 h^−1^). Core bacilli grow increasingly slowly as oxygen disappears: their doubling time rises semilogarithmically with their mean residence time *a*_*c*_ (in hours), from *T*_2_ = ln2/*r*_2_ = 16 h to *T*_*max*_ = 1,000 h after *t*_1000_ = 120 days,

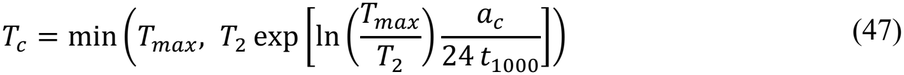

which corresponds to a core growth rate

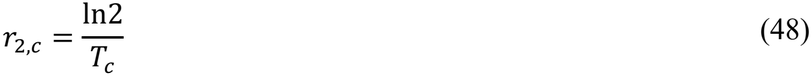

Core bacilli are immobile and return to the periphery only when macrophages erode the necrotic tissue around them, that is, when the core shrinks. The rate of change of the core volume is

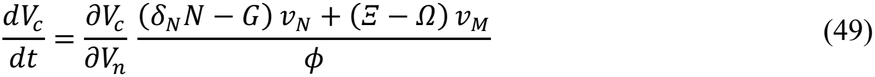

and the erosion flux of bacilli from the core to the periphery is

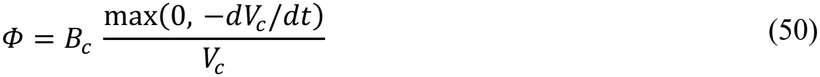

In the code, *V*_*c*_ in the denominator is replaced by *V*_*c*_ + *V*_*ref*_ (*V*_*ref*_ = 10^5^ µm^3^) and a term *B*_*c*_ *V*_*ref*_/[0.1 (*V*_*c*_ + *V*_*ref*_)] empties the core within about 0.1 h when it vanishes, which keeps the equations continuous. Below one bacillus, a population is considered extinct and cannot regrow, which is implemented by the factor

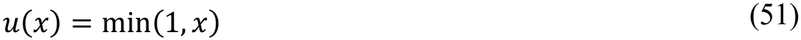

### 4.8. System of differential equations

With these definitions, the model is the following system:

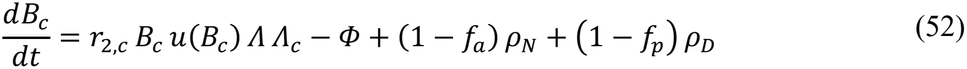

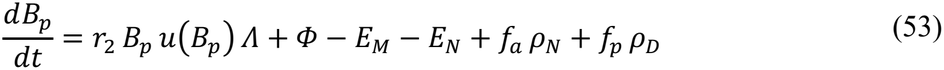

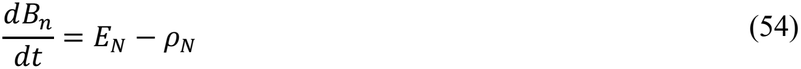

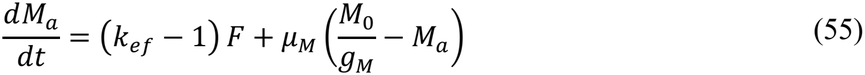

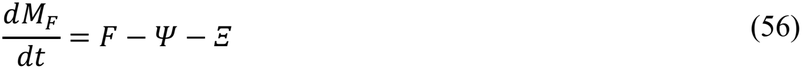

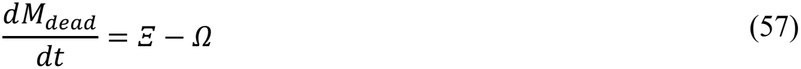

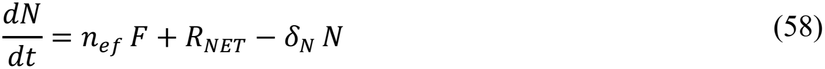

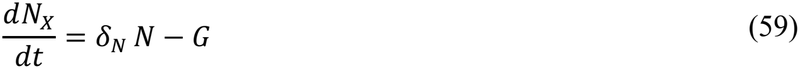

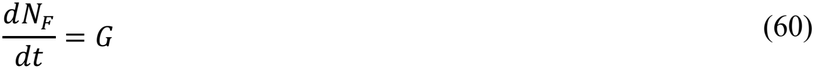

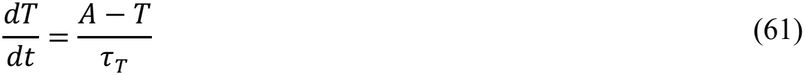

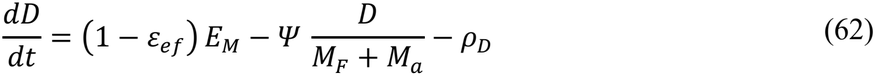

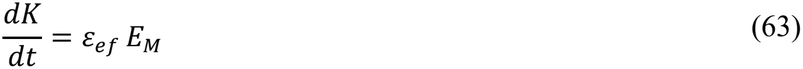

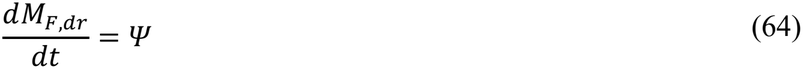

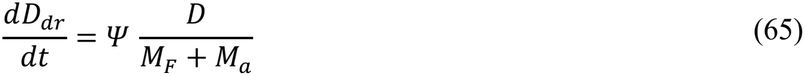

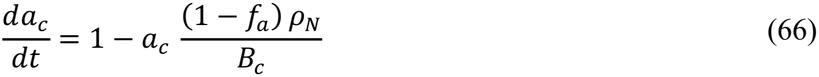

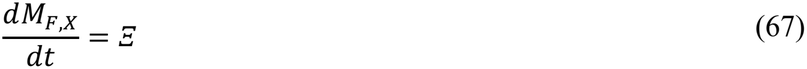

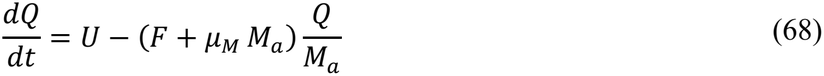

Core bacilli (Eq 52) grow at the slowing rate *r*_2,*c*_, leave the core only by erosion, and receive the fraction 1 – *f*_*a*_ of the bacilli released by dying neutrophils and the internal fraction of the dormant bacilli released by necrotic foamy macrophages. Peripheral bacilli (Eq 53) are the prey: they grow at rate *r*_2_, receive the eroded core bacilli and the peripheral fractions of released bacilli, and are phagocytosed by macrophages and neutrophils. Active macrophages (Eq 55) are the predator: each call brings *k*_*ef*_ macrophages while the calling macrophage becomes foamy (−1), and the term *μ*_*M*_(*M*_0_/*g*_*M*_ − *M*_*a*_), with *μ*_*M*_ = 1/6 days^−1^ and *M*_0_ = 10^5^, combines the loss of active macrophages (mean lifetime of 6 days) and the IFN-*γ* activation of resident macrophages, a predator inflow independent of bacilli and calls. Live neutrophils (Eq 58) arrive with the calls and by NETosis and die at rate *δ*_*N*_; necrotic neutrophils (Eq 59) are removed only by macrophage phagocytosis. Dead macrophages (Eq 57) receive necrotic foamy macrophages and are removed by efferocytosis. All core bacilli age one hour per hour, whereas newly arriving bacilli enter with zero residence time (Eq 66); divisions and erosion do not change the mean. The load *Q* (Eq 68) leaves active macrophages with those that become foamy and with turnover. Recruited monocytes are activated on arrival; in the code, they pass through a transit compartment with a residence time of 0.001 h, which does not modify the dynamics. Eqs 63–65 and 67 are counters used in the analyses.

### 4.9. The Lotka–Volterra core

The classical Lotka–Volterra model of a prey *x* and a predator *y* is [38,39]

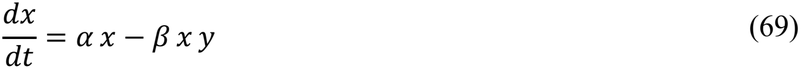

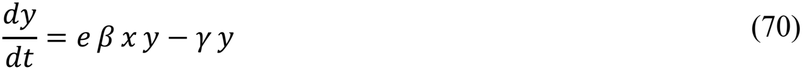

where *α* is the prey growth rate, *β* the encounter rate, *e* the conversion efficiency, and *γ* the predator mortality. In LV-TB, peripheral bacilli never exceed 1.3·10^7^, so *B*_*p*_ ≪ *K*_*M*_*g*_*M*_ and Eq 32 becomes linear with encounter rate

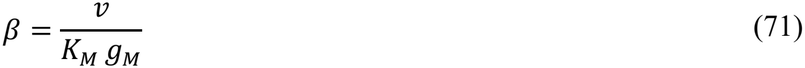

Neglecting the core, the neutrophils, and the ceiling, Eqs 53 and 55 reduce to

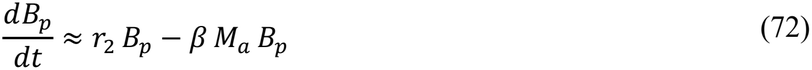

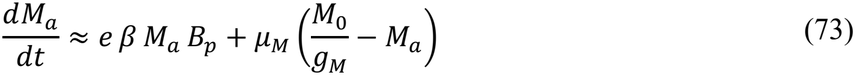

with conversion efficiency

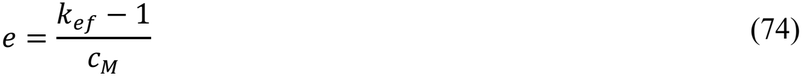

that is, the classical model with *α* = *r*_2_, *γ* = *μ*_*M*_, and a constant predator inflow *μ*_*M*_*M*_0_/*g*_*M*_. Its equilibrium is

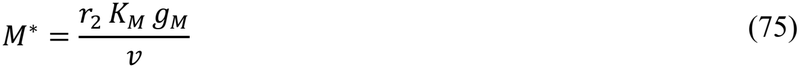

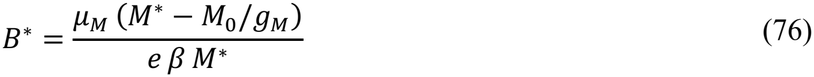

and the Jacobian at the equilibrium,

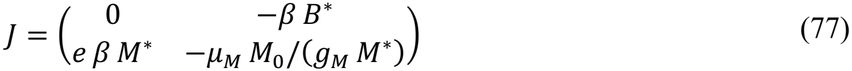

has complex eigenvalues whose imaginary and real parts give the period and the damping time of the oscillations. To compare the core with the full model (Fig 1), Eqs 72–73 were integrated from the same initial state with *g*_*M*_ and *k*_*ef*_ taken at each time from the Treg activity of the full simulation. The model satisfies Kolmogorov’s conditions for predator–prey systems [40] whenever *k*_*ef*_ > 1; with *k*_*ef*_ ≤ 1 the predator has no positive numerical response.

### 4.10. Numerical methods

The system was solved with the LSODA method [54] of SciPy [55] (relative tolerance 10^−7^, absolute tolerance 10^−6^). Each simulation had a maximum computing time (20 s); a simulation exceeding it would have been classified as a numerical error and counted as an escape, and none of the iterations, scan, sensitivity, grid, or calibration simulations reached it.

### 4.11. Iterations with parameter variability

Each hypothesis was simulated 1,000 times for 120 days with 13 parameters (*p*_*N*_, *K*_*M*_, *t*_1000_, *δ, μ*_*M*_, *M*_0_, *r*_2_, *K*_*NET*_, *v*_*X*_, *K*_*X*_, *s*_*T*_, *K*_*T*_, and *τ*_*T*_) drawn independently from log-normal distributions with median equal to the nominal value *θ*_*nom*_ and a coefficient of variation CV = 0.2:

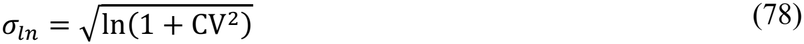

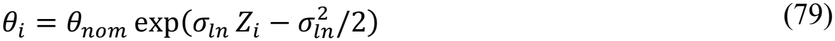

where *Z*_*i*_ is a standard normal deviate; *p*_*N*_ was capped at 0.99. The three hypotheses used the same random sequence (seed 1). Each simulation was classified by its viable bacilli (*B*_*c*_ + *B*_*p*_ + *B*_*n*_) as escape (>10^9^ bacilli at any time), elimination (<1 bacillus), static caseous focus (only core bacilli left on day 120), centripetal spiral, or sustained or growing cycle, the last two distinguished by whether the oscillation amplitude in the last 40 days was below 60% of that in days 0–40. The escape point *t*_*esc*_ of an escaping iteration was the last minimum of viable bacilli before 10^9^, and *t*_9_ the first day with ≥10^9^ bacilli. Collapse was defined as an escape in which active macrophages fell below 10^4^ after day 10. The lesion diameter was 2*R* (Eq 19). The scan of macrophages per call repeated the 1,000 iterations with nominal *p*_*N*_ = 1 − *k*/12 for *k* from 9 to 5 in steps of 0.5, and 95% confidence intervals of proportions were computed with the Wilson method [56]. The Treg analysis repeated the first 300 iterations of H#2 and H#3 with the combinations of Table 3. The nominal threshold of macrophages per call was located by simulating *k* from 3 to 7 in steps of 0.1.

### 4.12. Global sensitivity analysis

Latin hypercube sampling (LHS) with partial rank correlation coefficients (PRCC) [57] has been used. For each hypothesis, *N* = 1,000 combinations of 25 parameters were generated over the ranges of S3 Table. The range of each parameter was divided into *N* equiprobable strata, each used once in a random order:

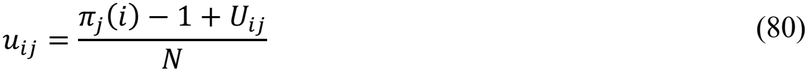

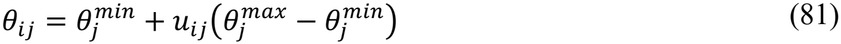

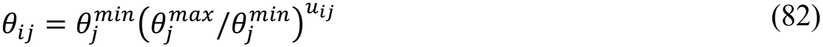

where *π*_*j*_ is a random permutation of 1, …, *N* for parameter *j, U*_*ij*_ is uniform on (0, 1), and Eq 81 or Eq 82 is used for parameters sampled on a linear or logarithmic scale. Thirteen outcomes were recorded per 120-day simulation (S3 Table). For each parameter and outcome, both were rank-transformed and regressed on the ranks of all other parameters, and the PRCC is the correlation between the residuals 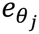 and *e*_*y*_:

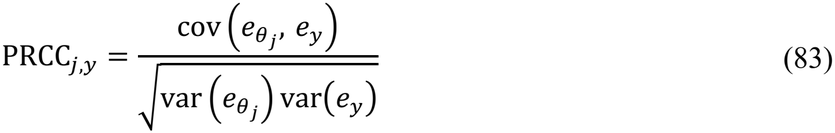

Its significance was tested with

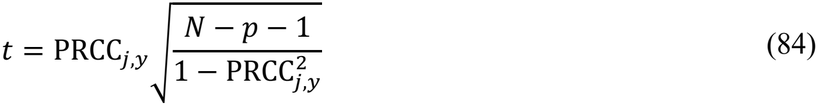

which follows a Student t distribution with *N* − *p* − 1 degrees of freedom, *p* = 25 being the number of varied parameters; only PRCCs with |PRCC| ≥ 0.2 (all with p < 0.001) are reported. The one-at-a-time analysis varied eight rule parameters over the values of S4 Table, with 200 iterations of each hypothesis per value (seed 3) and the variability described above for the other parameters. The Th1/Th17 grid combined 12 values of macrophages per call with 5 values of *ε* (100 iterations per cell; seed 5), with CV 20% in *K*_*M*_, *t*_1000_, *δ, μ*_*M*_, *M*_0_, *r*_2_, *K*_*NET*_, and *p*_*N*_.

### 4.13. Calibration

CaliPro [45,46] has been used. In each iteration, 500 LHS samples were drawn within the current ranges and simulated from the day of onset of the adaptive response, *t*_0_, which was calibrated together with *B*_*ini*_, to day 60 after infection (day 170 for the macaque data); criteria were evaluated in days since infection. The pass set was the set of simulations meeting all the criteria of the experiment (Table 4), and each range was then reduced to the 5th–95th percentiles of the pass set:

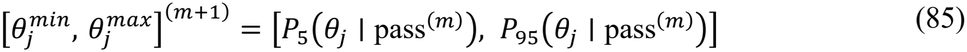

where *m* is the CaliPro iteration. The procedure stopped when 75% of the samples passed or after eight iterations; with fewer than 10 passing simulations, ranges were reduced to the 5th–95th percentiles of the 50 simulations closest to the criteria (sum of logarithmic distances to each interval). The calibrated parameters were *t*_0_, *B*_*ini*_, *K*_*M*_, *t*_1000_, *δ, μ*_*M*_, *M*_0_, *r*_2_, *p*_*N*_, and *v*_*X*_, plus *K*_*NET*_ (and *n*_*N*_ for the C3HeB/FeJ data); Treg were kept at their nominal values. For the macaque data, the CFU–volume relationship of the 24 lung lobes with measurable lesion and burden [48] was summarized by the regression

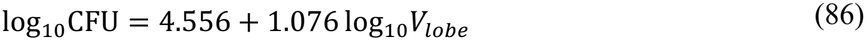

where *V*_*lobe*_ is the granulomatous lesion volume of the lobe (cm^3^; r = 0.74; SD of residuals 0.70), and the criterion required the residual of the model lesion, with *V* from Eq 15, to lie within ±1.4 log (±2 SD).

### 4.14. Virtual hosts

Following HostSim [34], a host with *n* independent lesions is active if at least one lesion escapes by day 120, which happens with probability

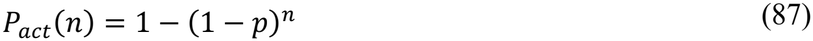

where the escape probability of a lesion in a host with a fraction *f*_1_ of H#1 lesions and 1 − *f*_1_ of H#3 lesions is

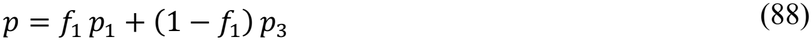

with *p*_1_ and *p*_3_ the escape proportions of the iterations of H#1 and H#3; for hosts with only H#1 lesions, which never escaped, the upper 95% confidence limit of *p*_1_ (3/1,000) was used, and the observed proportion (*p*_1_ = 0) otherwise. Virtual hosts (500 per composition) were built by drawing 10 lesions at random from the iterations of the corresponding hypotheses (seed 21); a host was a clearer if all its lesions were eliminated and latent otherwise.

### 4.15. Code and data availability

All simulations, analyses, and figures are reproduced with the Python code provided in S1 Code (NumPy, SciPy, and Matplotlib), which can be run locally or in Google Colab; the simulation outputs are provided as JSON files in S1 Data. The code and data are available at https://github.com/pjcardona-sketch/LV-TB (DOI:10.5281/zenodo.24959347).

Claude Opus 5.5. has been used for the generation, development and analysis of scripts.

## 5. Supporting information

**S1 Fig. Nominal time series of H#1 (*k* = 9)**. (A) Cells and bacilli from the onset of the adaptive response to day 60 (logarithmic scale). Blue: viable bacilli (thick solid), core bacilli (dotted); green: dormant bacilli (solid) and cumulative drained dormant bacilli (dotted); orange: active macrophages; dark gray: dead macrophages; yellow: foamy macrophages (dashed) and cumulative drained (dotted) and necrotic (dash-dotted) foamy macrophages; purple: live neutrophils; pink: necrotic neutrophils (dashed) and cumulative phagocytosed neutrophils (dotted). The lesion follows a centripetal spiral with bacillary minima on days 4.3, 25.0, and 43.9 and maxima on days 17.6 (6.4·10^6^), 36.1, and 53.5; no inaccessible core forms. (B) Effective macrophages (orange) and neutrophils (purple) per call (Eqs 26–27); dotted lines are the nominal values (9 and 5). Treg reduce the calls to 7.3 macrophages and 3.4 neutrophils.

**S2 Fig. Nominal time series of H#2 (*k* = 5.5)**. Panels and colors as in S1 Fig; the horizontal dashed line in A marks 10^9^ bacilli. From day 8, necrotic neutrophils exceed the clearance capacity of macrophages and a core forms (2.3·10^7^ bacilli on day 20); active macrophages rise to 2.8·10^6^ (day 27) and erode the whole core around day 28, after which the core slowly reforms (1.2·10^7^ bacilli on day 60). (B) Effective macrophages and neutrophils per call (nominal 5.5 and 10.8; 4.4 and 7.3 on day 60).

**S3 Fig. Nominal time series of H#3 (*k* = 5)**. Panels and colors as in S1 Fig. The mass of necrotic neutrophils forms a core from the first week, bacilli reach 5.1·10^8^ on day 23.5, almost all in the core, and active macrophages rise to 8.2·10^6^ (day 30) and erode part of it; on day 60 the core holds 98% of the 5.3·10^7^ viable bacilli. (B) Effective macrophages and neutrophils per call (nominal 5 and 11.7; 4.0 and 7.8 on day 60).

**S4 Fig. Necrotic composition of the lesion**. (A) Percentage of the lesion volume occupied by necrotic neutrophils and (B) by necrotic material (necrotic neutrophils, dead macrophages including necrotic foamy macrophages, and extracellular bacilli) for H#1 (blue), H#2 (brown), and H#3 (red), days 0–60. In H#1 necrosis never exceeds 6% of the volume; in H#2 and H#3 it reaches 18% and 21%.

**S5 Fig. Viable bacilli and active macrophages with nominal parameters**. Viable bacilli (blue) and active macrophages (orange) of H#1 (A), H#2 (B), and H#3 (C), days 0–60. In H#1, oscillations have a period of about 19 days and decreasing amplitude; in H#2 and H#3, the first loop is much wider and active macrophages exceed 10^6^.

**S6 Fig. Individual trajectories with and without escape in H#3**. Viable bacilli (A, C) and active macrophages (B, D) of 50 randomly chosen iterations with escape (A, B; of 427) and 50 without escape (C, D; of 573), days 0–120. Dashed black line, geometric mean of all iterations of the group; dotted line, 10^9^ bacilli.

**S7 Fig. Day of escape**. (A) Cumulative proportion of iterations that have reached 10^9^ bacilli (H#1, 0%; H#2, 29.2%; H#3, 42.7%). (B) Distribution of the escape point *t*_*esc*_ (points, iterations; box, median and IQR); H#1 has no escapes. (C) Distribution of the day on which 10^9^ bacilli is reached, as a percentage of escaping iterations, for H#2 (brown) and H#3 (red).

**S8 Fig. Live and necrotic neutrophils in escaping iterations**. Live (A, C) and necrotic (B, D) neutrophils in the escaping iterations of H#2 (A, B) and H#3 (C, D), days 0–60: 50 random trajectories (thin lines), geometric mean of all escapes (dashed black), and geometric mean ± 1 SD of the iterations without escape (gray).

**S9 Fig. Foamy macrophages and viable bacilli in escaping iterations**. Foamy macrophages (A, C) and viable bacilli (B, D) in the escaping iterations of H#2 (A, B) and H#3 (C, D), days 0–60, with the representation of S8 Fig.

**S10 Fig. Escape and collapse along the axis of macrophages per call**. Proportion of iterations with escape (A) and with collapse of active macrophages (B; escapes in which active macrophages fall below 10^4^ after day 10) for nominal *k* from 9 to 5. 1,000 iterations per value (CV 20%; 120 days). Points, proportions; bars, 95% Wilson confidence intervals.

**S11 Fig. Lesion schematics by layers (normalized size)**. Rows, days 5, 20, 40, 60, and 120; columns, nominal H#1, H#2, and H#3 lesions and the representative escaping iterations of H#2 and H#3, as in Fig 10. Cells are drawn in proportion to their populations; the number of drawn bacilli grows with the logarithm of the actual count. Symbols and layers as in S12 Fig.

**S12 Fig. Key to the lesion schematics**. Symbols for active macrophages, foamy macrophages, foamy macrophages carrying dormant bacilli, live neutrophils, necrotic neutrophils, dead macrophages, and extracellular bacilli, and colors of the layers (active macrophage layer, foamy macrophage ring, peripheral necrosis within 300 µm, slow-growth necrotic core, bacilli-rich core, and necrotic foamy macrophages) used in Fig 10 and S11 Fig.

**S13 Fig. One-at-a-time sensitivity: proportion of escapes**. Escapes per parameter value for H#1, H#2, and H#3 (bars, left to right): (A) killing *ε*; (B) induction of foamy macrophages (×1 = 192 bacilli and 3 dead neutrophils); (C) peripheral doubling time; (D) *t*_1000_; (E) drainage; (F) necrosis of foamy macrophages; (G) penetration depth *δ*; (H) necrosis phagocytosis *v*_*X*_. 200 iterations per hypothesis and value; nominal values in bold on the axis.

**S14 Fig. One-at-a-time sensitivity: median viable bacilli on day 120**. Panels as in S13 Fig, with H#1 (blue), H#2 (brown), and H#3 (red); the dotted line is the escape threshold (10^9^ bacilli).

**S15 Fig. Th1/Th17 balance versus microbicidal activation**. Percentage of iterations with escape as a function of macrophages per call (*k*; Th1-dominant on the left, Th17-dominant on the right; *p*_*N*_ = 1 − *k*/12) and of the fraction of phagocytosed bacilli killed (*ε*), with nominal Treg. 100 iterations per cell (CV 20%). Boxes mark H#1, H#2, and H#3.

**S16 Fig. CaliPro calibration with mouse data: parameter ranges**. (A) C57BL/6 mice [47], H#1; (B) C3HeB/FeJ mice [18], H#3. For each parameter: initial range (gray), calibrated range (5th–95th percentiles of the final pass set; color), median of the pass set (white tick), and nominal value (diamond; *t*_0_ has none).

**S17 Fig. CaliPro calibration with macaque lobe data: parameter ranges**. Calibration of H#2 against the data of Luciw et al. [48]. Because no simulation met all criteria, colored ranges are those of the last reduction (5th–95th percentiles of the 50 simulations closest to the criteria). Initial range in gray and nominal value as a diamond.

**S18 Fig. Calibration with macaque lobe data: trajectories and CFU–volume relationship**. (A) Nominal H#2 model with onset of the adaptive response on day 20 (dashed line) and accepted burden intervals on days 105 and 168 (red bars). (B) Lesion volume versus burden in the lung lobes of Luciw et al. (black squares; n = 24), with the regression line (Eq 86) and its ±2 SD band (gray).

**S19 Fig. The iterations as a population of lesions within a host**. (A) Proportion of hosts with active disease according to the number of lesions per host and the proportion of H#3 lesions (Eqs 87–88); the blue band is the upper limit for hosts with only H#1 lesions, the red stripe is the progression observed in infected humans (5–10%), and the dotted vertical lines mark 10 and 42 lesions. (B) Total bacterial burden of 500 virtual hosts of 10 lesions on day 120; the dashed line marks 10^9^. (C) Cumulative proportion of hosts that have become active. (D) Classification of virtual hosts by composition (latent, blue; active, red); the dotted line marks the 22% of active hosts in HostSim.

**S1 Table. Nominal threshold of macrophages per call**. Maximum viable bacilli and day on which 10^9^ bacilli is reached in nominal simulations with *k* from 3 to 7.

**S2 Table. Lesion diameter and viable bacilli of the lesions drawn in Fig 10. S3 Table. Parameters, ranges, and outcomes of the global sensitivity analysis. S4 Table. Parameters and values of the one-at-a-time sensitivity analysis**.

**S5 Table. Calibrated parameter ranges with mouse data**. 5th–95th percentiles and median of the final pass set.

**S6 Table. Virtual hosts of 10 lesions**. Composition, classification, analytical prediction (Eq 87), and day of activation.

**S1 Code. Python code of the LV-TB model, analyses, and figures, with a Google Colab notebook**.

**S1 Data. Simulation outputs (JSON files)**.

## 6. Acknowledgments

To the professors of the Specialization Diploma in Bioinformatics and Computational Genomics from the University of Salamanca to give me confidence in coding tools and encouraging me to publish this paper.

