## Supplemental Figures and Tables for "A Lotka–Volterra model of the tuberculous lesion reveals a fragile early equilibrium set by the Th1/Th17 balance and regulatory T cells"


Pere-Joan Cardona


This file collects the supporting figures (S1–S19 Figs) and tables (S1–S6 Tables) of the article. Equation and reference numbers refer to the main text. Inside the figures, apart from the panel letters, only the hypothesis labels (H#1–H#3) are shown; colors and line styles are described in each legend.

#### Supporting figures

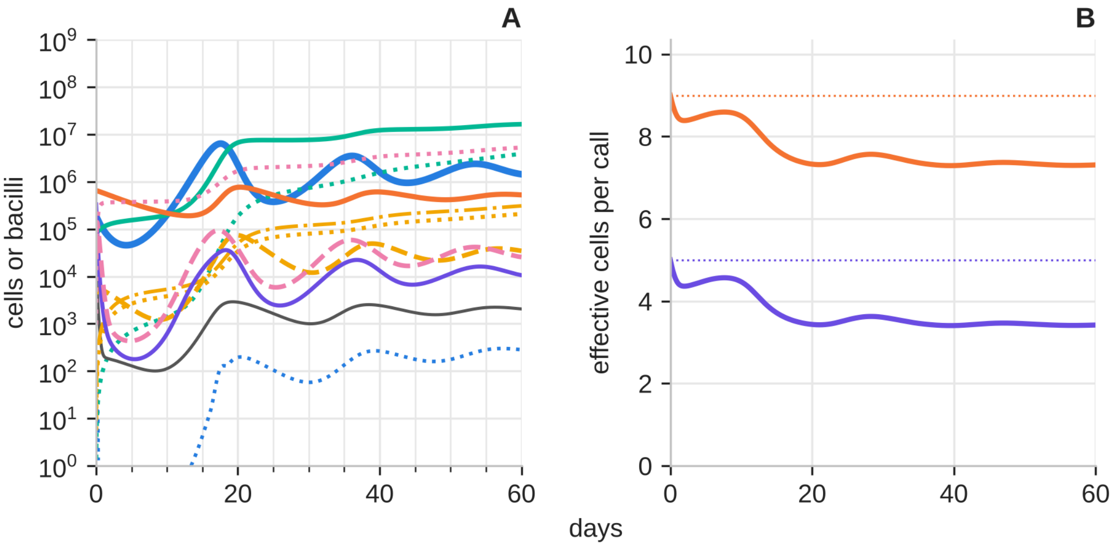


**S1 Fig. Nominal time series of H#1 ($k = 9$).** (A) Cells and bacilli from the onset of the adaptive response to day 60 (logarithmic scale). Blue: viable bacilli (thick solid), core bacilli (dotted); green: dormant bacilli (solid) and cumulative drained dormant bacilli (dotted); orange: active macrophages; dark gray: dead macrophages; yellow: foamy macrophages (dashed) and cumulative drained (dotted) and necrotic (dash-dotted) foamy macrophages; purple: live neutrophils; pink: necrotic neutrophils (dashed) and cumulative phagocytosed neutrophils (dotted). The lesion follows a centripetal spiral with bacillary minima on days 4.3, 25.0, and 43.9 and maxima on days 17.6 ($6.4 \cdot 10^6$), 36.1, and 53.5; no inaccessible core forms. (B) Effective macrophages (orange) and neutrophils (purple) per call (Eqs 26–27); dotted lines are the nominal values (9 and 5). Treg reduce the calls to 7.3 macrophages and 3.4 neutrophils.

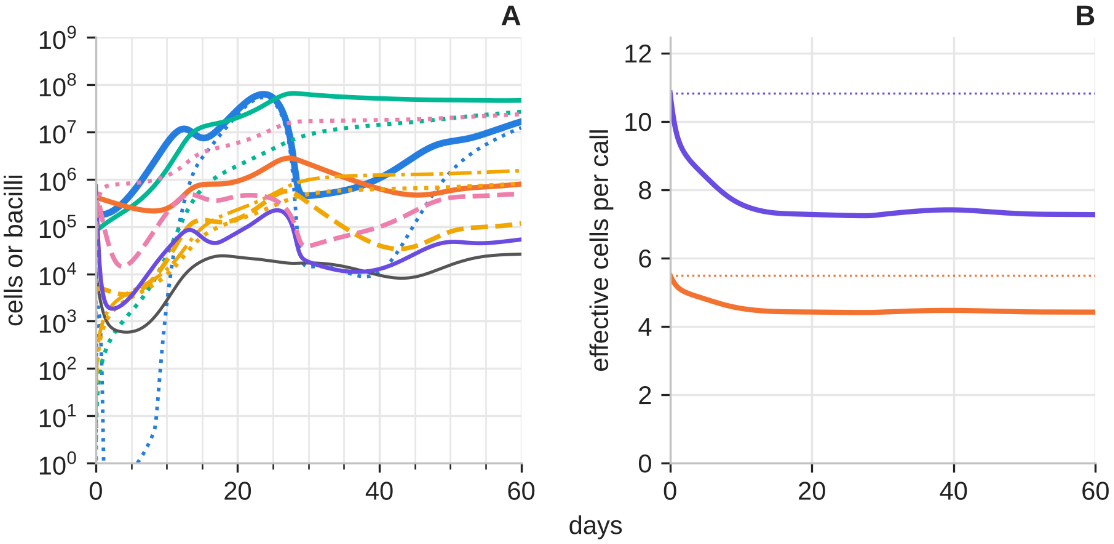


**S2 Fig. Nominal time series of H#2 ($k = 5.5$).** Panels and colors as in S1 Fig; the horizontal dashed line in A marks $10^9$ bacilli. From day 8, necrotic neutrophils exceed the clearance capacity of macrophages and a core forms ($2.3 \cdot 10^7$ bacilli on day 20); active macrophages rise to $2.8 \cdot 10^6$ (day 27) and erode the whole core around day 28, after which the core slowly reforms ($1.2 \cdot 10^7$ bacilli on day 60). (B) Effective macrophages and neutrophils per call (nominal 5.5 and 10.8; 4.4 and 7.3 on day 60).

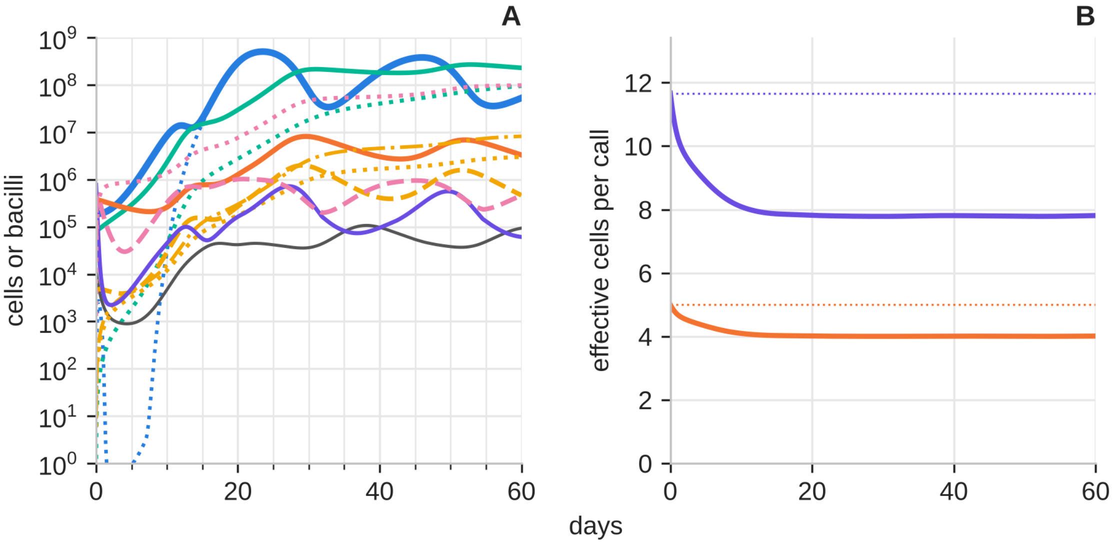


**S3 Fig. Nominal time series of H#3 ($k = 5$).** Panels and colors as in S1 Fig. The mass of necrotic neutrophils forms a core from the first week, bacilli reach $5.1 \cdot 10^8$ on day 23.5, almost all in the core, and active macrophages rise to $8.2 \cdot 10^6$ (day 30) and erode part of it; on day 60 the core holds 98% of the $5.3 \cdot 10^7$ viable bacilli. (B) Effective macrophages and neutrophils per call (nominal 5 and 11.7; 4.0 and 7.8 on day 60).

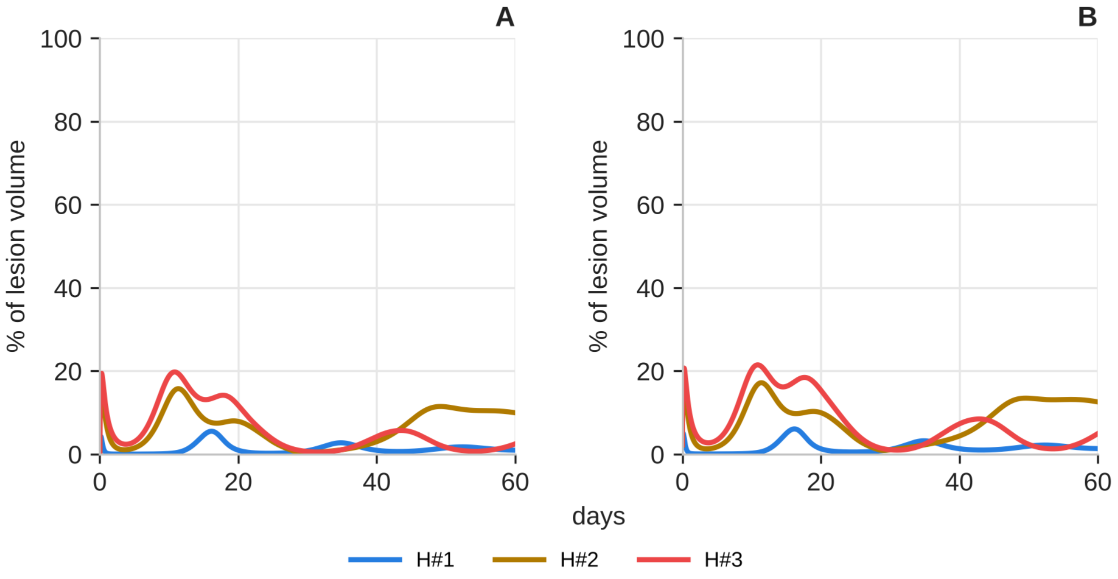


**S4 Fig. Necrotic composition of the lesion.** (A) Percentage of the lesion volume occupied by necrotic neutrophils and (B) by necrotic material (necrotic neutrophils, dead macrophages including necrotic foamy macrophages, and extracellular bacilli) for H#1 (blue), H#2 (brown), and H#3 (red), days 0–60. In H#1 necrosis never exceeds 6% of the volume; in H#2 and H#3 it reaches 18% and 21%.

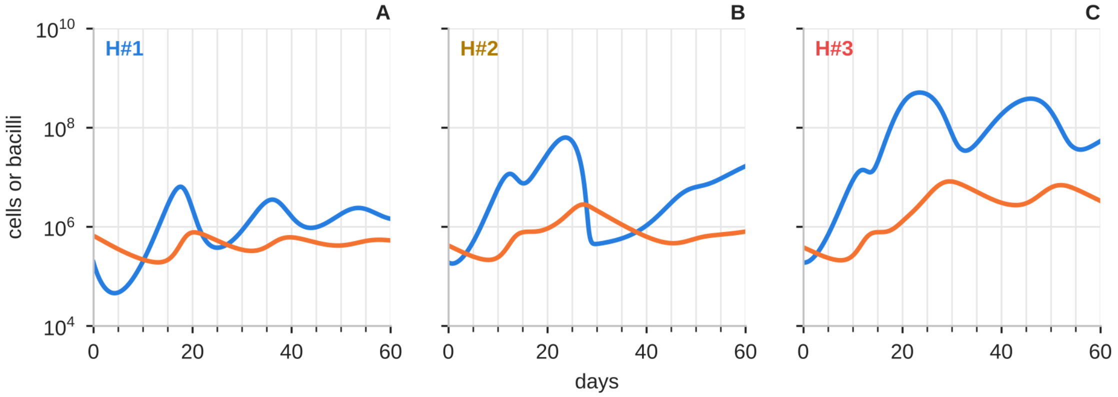


**S5 Fig. Viable bacilli and active macrophages with nominal parameters.** Viable bacilli (blue) and active macrophages (orange) of H#1 (A), H#2 (B), and H#3 (C), days 0–60. In H#1, oscillations have a period of about 19 days and decreasing amplitude; in H#2 and H#3, the first loop is much wider and active macrophages exceed $10^6$.

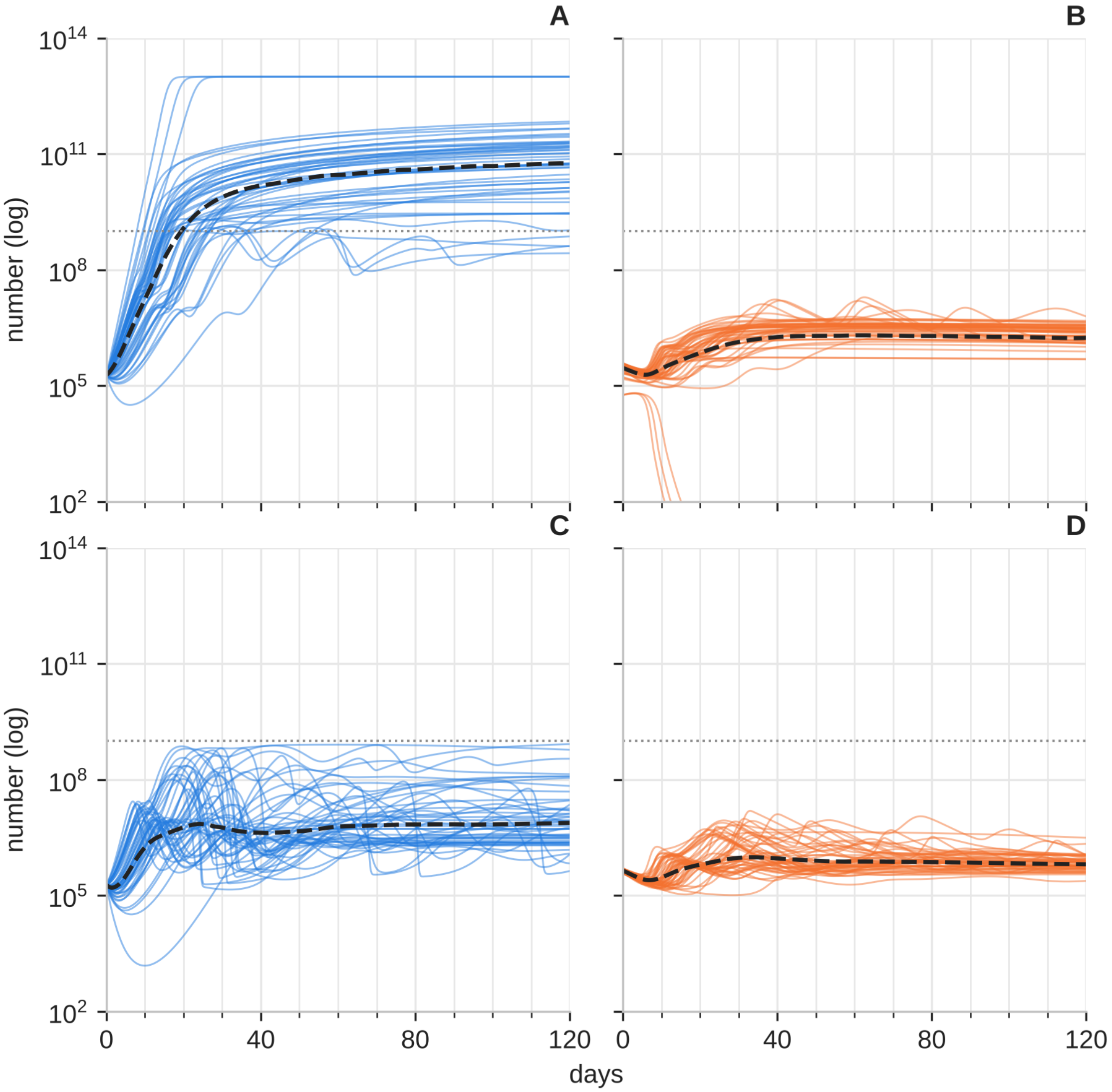


**S6 Fig. Individual trajectories with and without escape in H#3.** Viable bacilli (A, C) and active macrophages (B, D) of 50 randomly chosen iterations with escape (A, B; of 427) and 50 without escape (C, D; of 573), days 0–120. Dashed black line, geometric mean of all iterations of the group; dotted line, $10^9$ bacilli.

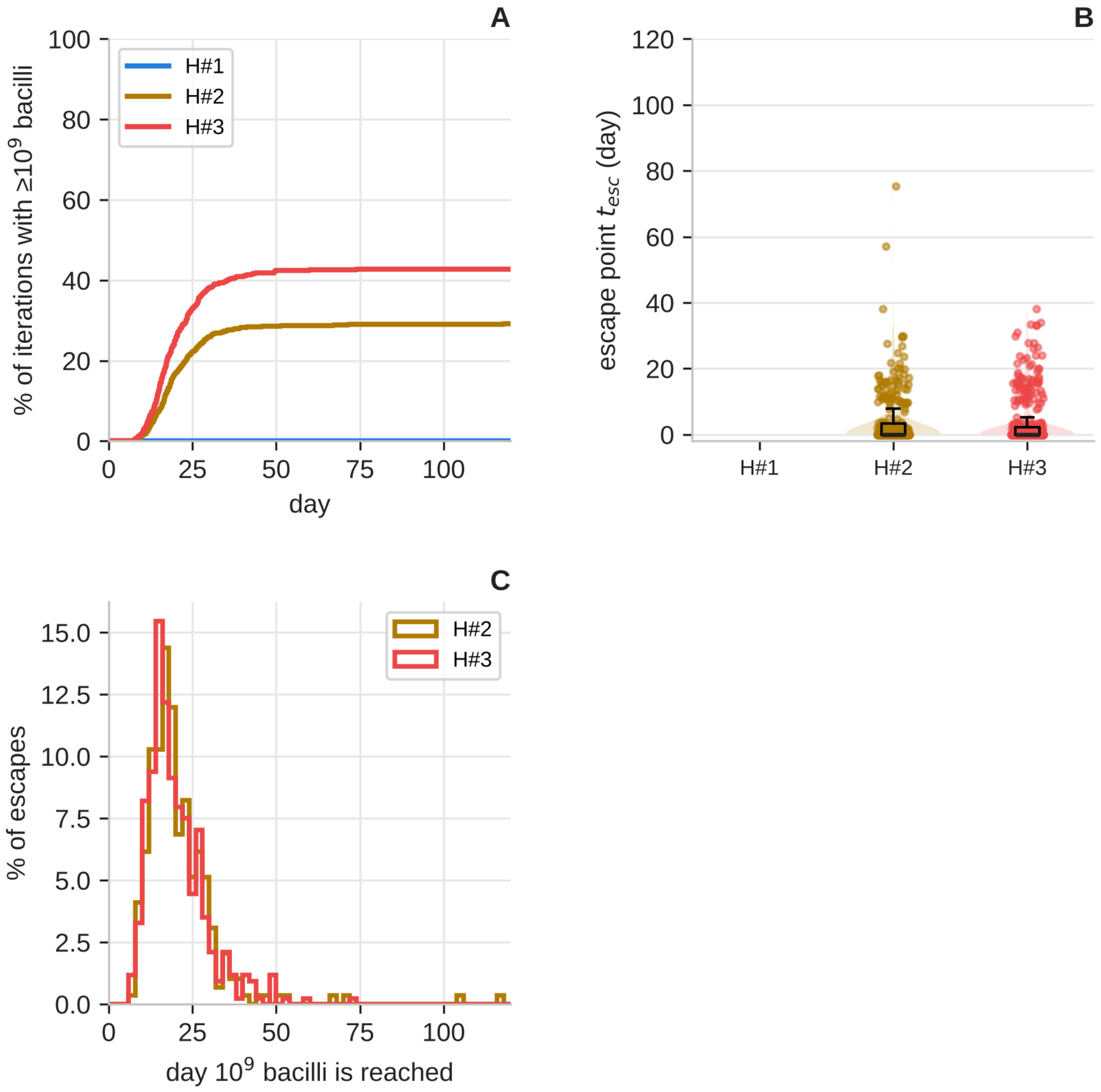



**S7 Fig. Day of escape.** (A) Cumulative proportion of iterations that have reached $10^9$ bacilli (H#1, 0%; H#2, 29.2%; H#3, 42.7%). (B) Distribution of the escape point $t_{esc}$ (points, iterations; box, median and IQR); H#1 has no escapes. (C) Distribution of the day on which $10^9$ bacilli is reached, as a percentage of escaping iterations, for H#2 (brown) and H#3 (red).

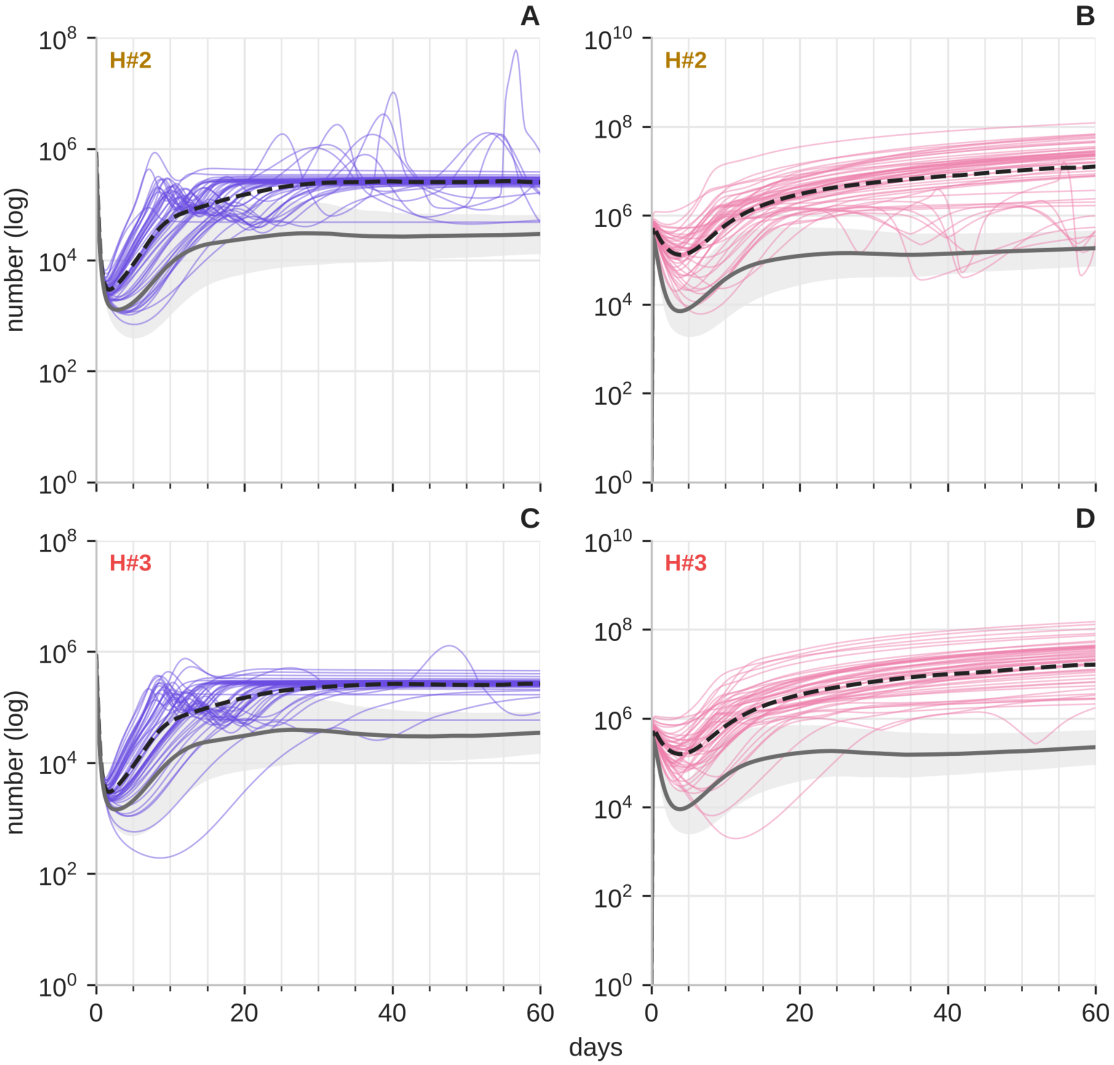



**S8 Fig. Live and necrotic neutrophils in escaping iterations.** Live (A, C) and necrotic (B, D) neutrophils in the escaping iterations of H#2 (A, B) and H#3 (C, D), days 0–60: 50 random trajectories (thin lines), geometric mean of all escapes (dashed black), and geometric mean ± 1 SD of the iterations without escape (gray).

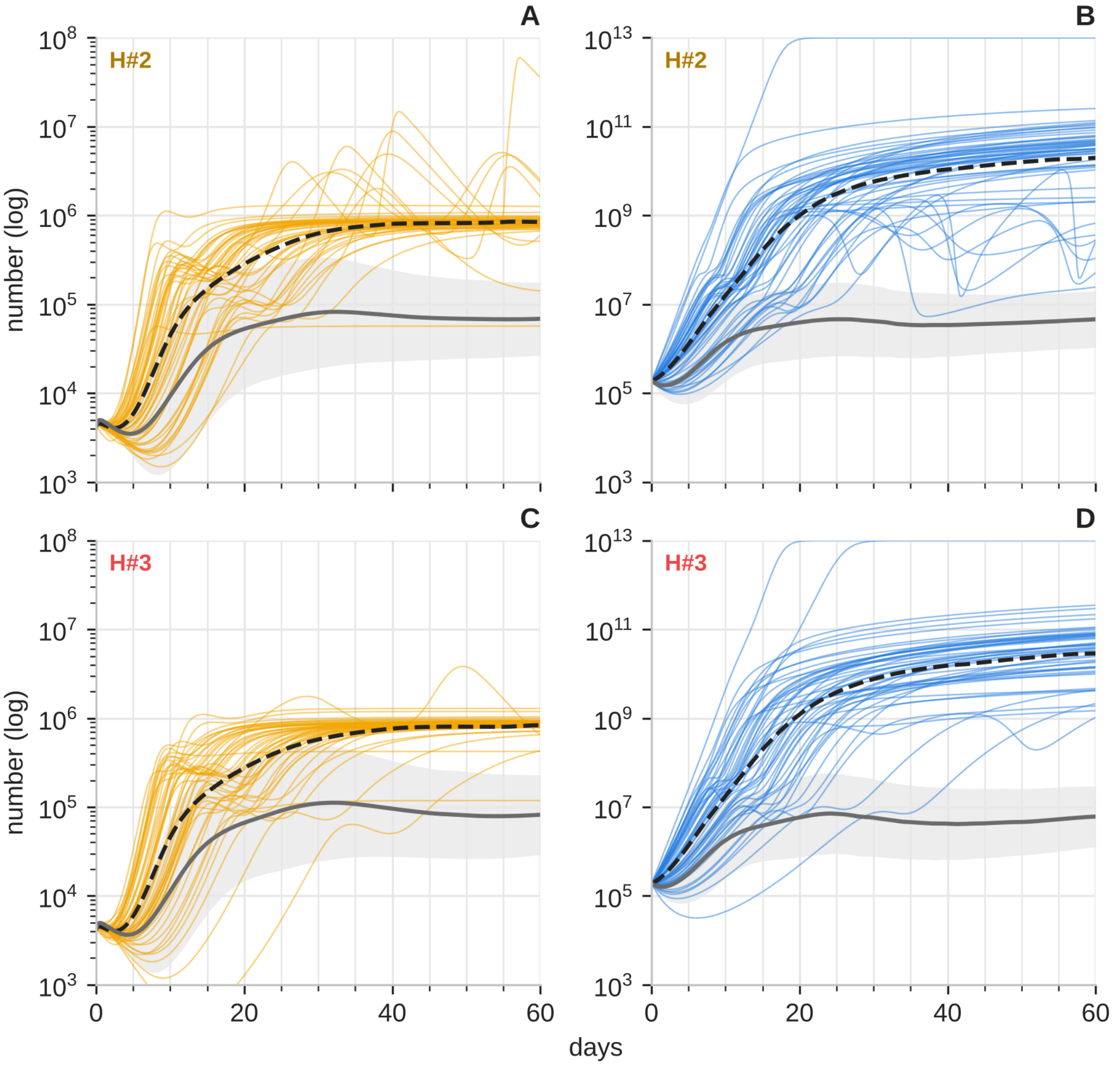


**S9 Fig. Foamy macrophages and viable bacilli in escaping iterations.** Foamy macrophages (A, C) and viable bacilli (B, D) in the escaping iterations of H#2 (A, B) and H#3 (C, D), days 0–60, with the representation of S8 Fig.

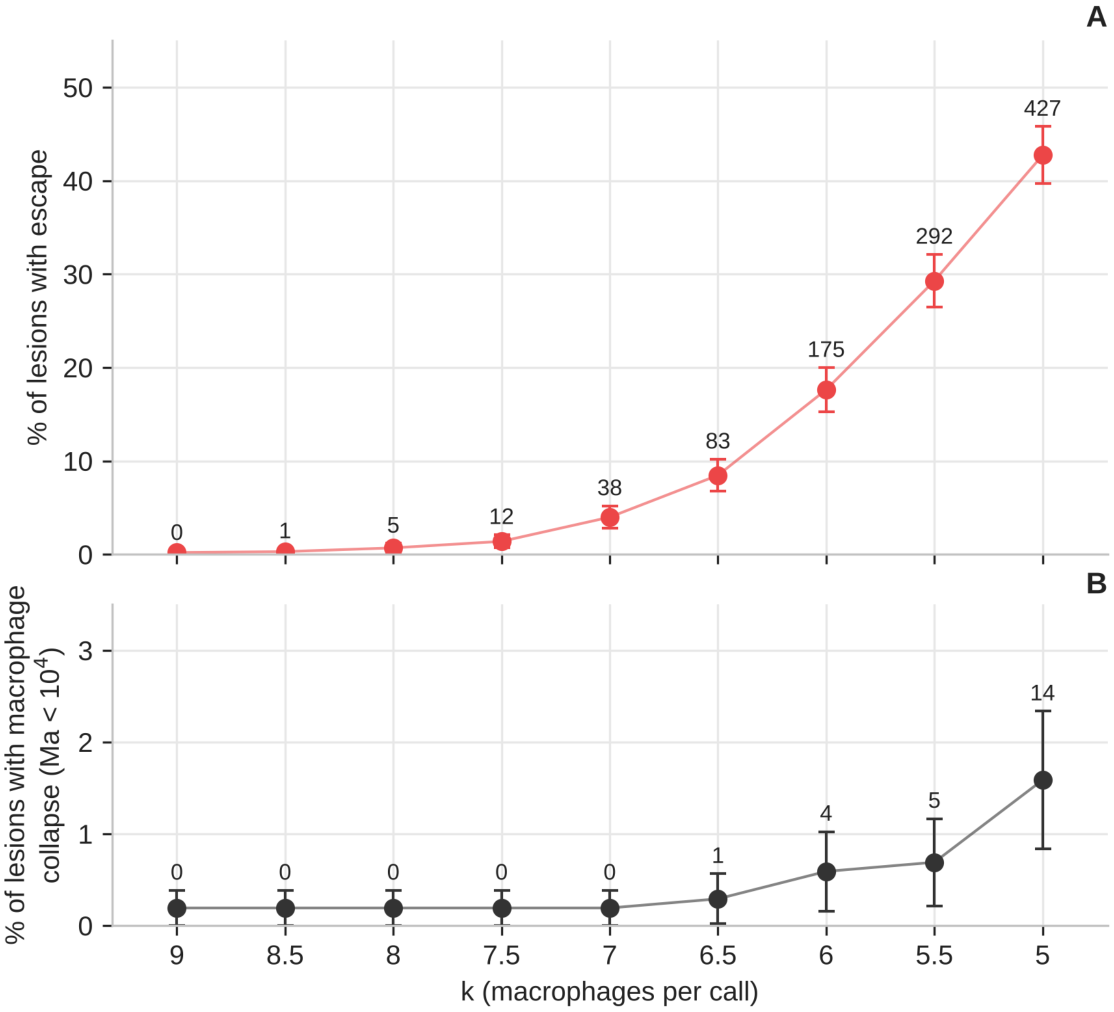


**S10 Fig. Escape and collapse along the axis of macrophages per call.** Proportion of iterations with escape (A) and with collapse of active macrophages (B; escapes in which active macrophages fall below $10^4$ after day 10) for nominal $k$ from 9 to 5. 1,000 iterations per value (CV 20%; 120 days). Points, proportions; bars, 95% Wilson confidence intervals.

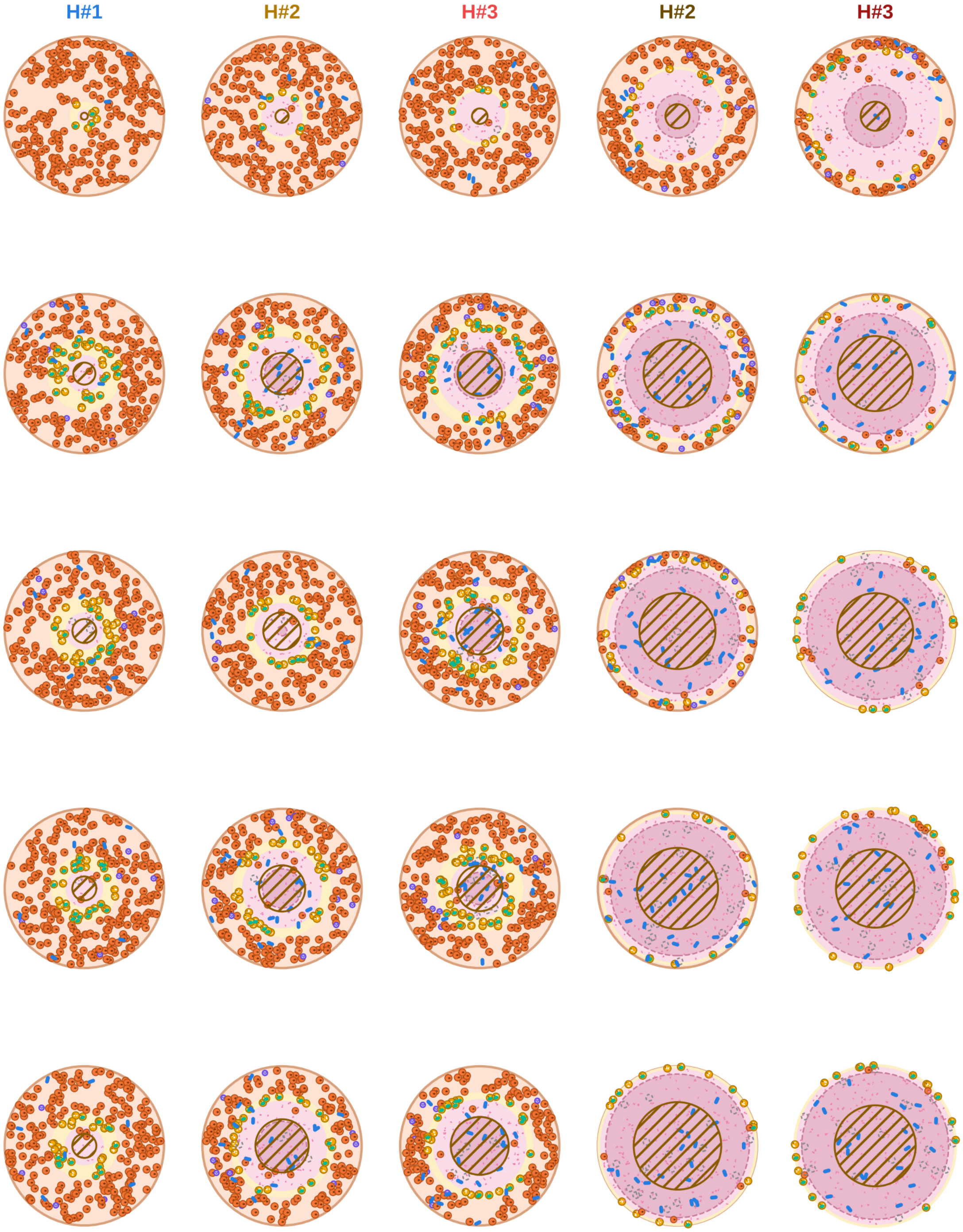


**S11 Fig. Lesion schematics by layers (normalized size).** Rows, days 5, 20, 40, 60, and 120; columns, nominal H#1, H#2, and H#3 lesions and the representative escaping iterations of H#2 and H#3, as in Fig 10. Cells are drawn in proportion to their populations; the number of drawn bacilli grows with the logarithm of the actual count. Symbols and layers as in S12 Fig.

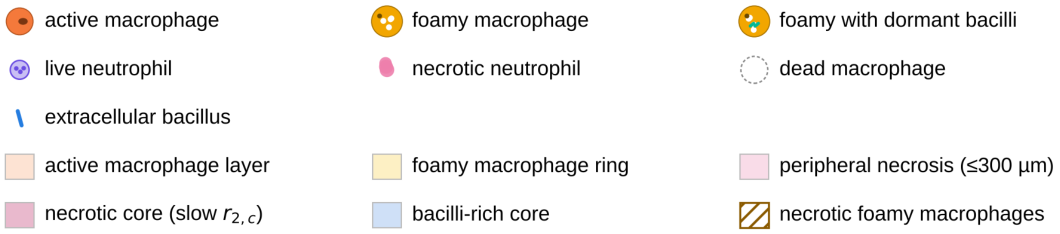


**S12 Fig. Key to the lesion schematics.** Symbols for active macrophages, foamy macrophages, foamy macrophages carrying dormant bacilli, live neutrophils, necrotic neutrophils, dead macrophages, and extracellular bacilli, and colors of the layers (active macrophage layer, foamy macrophage ring, peripheral necrosis within 300 µm, slow-growth necrotic core, bacilli-rich core, and necrotic foamy macrophages) used in Fig 10 and S11 Fig.

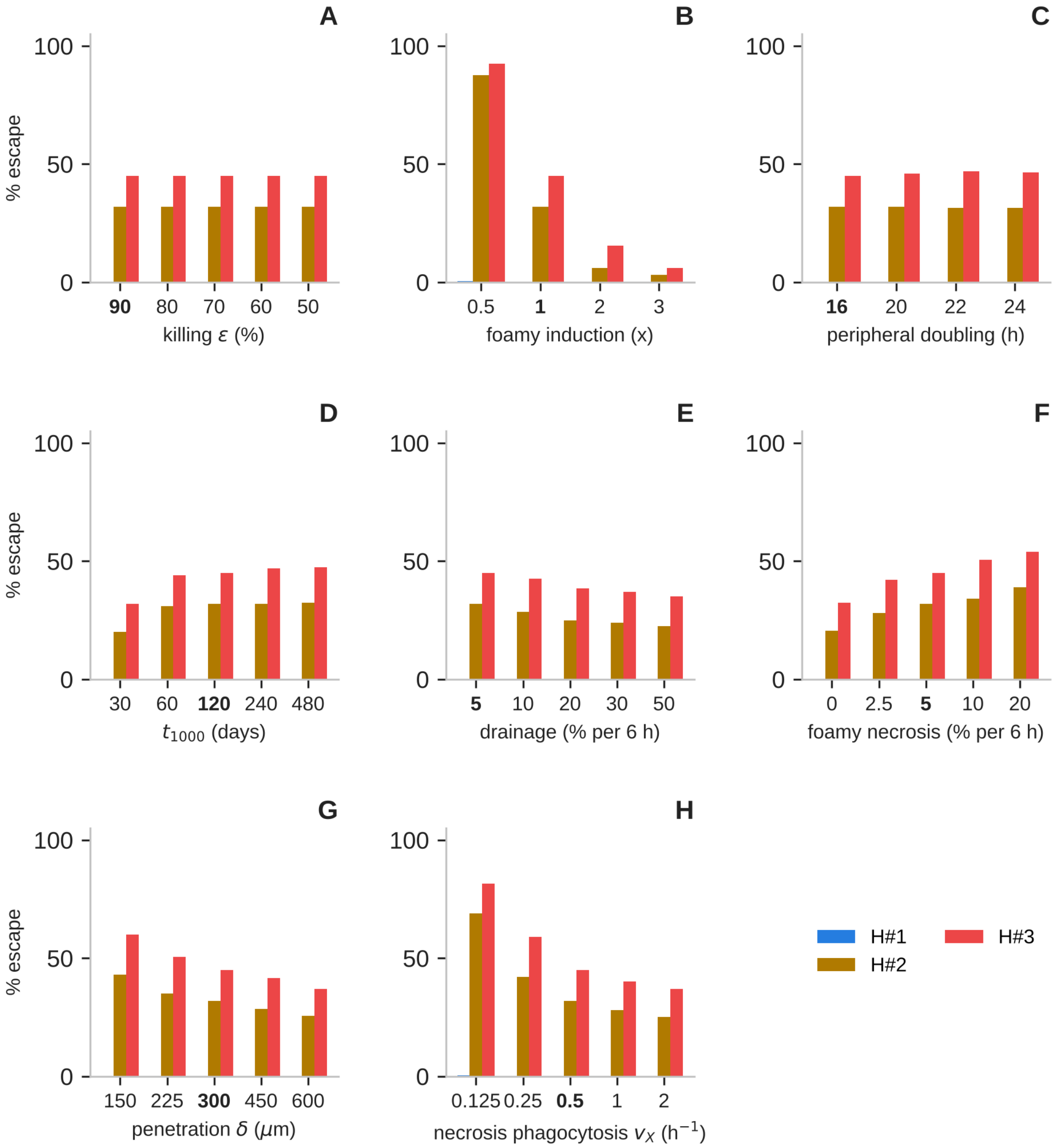


**S13 Fig. One-at-a-time sensitivity: proportion of escapes.** Escapes per parameter value for H#1, H#2, and H#3 (bars, left to right): (A) killing $\varepsilon$; (B) induction of foamy macrophages (×1 = 192 bacilli and 3 dead neutrophils); (C) peripheral doubling time; (D) $t_{1000}$; (E) drainage; (F) necrosis of foamy macrophages; (G) penetration depth $\delta$; (H) necrosis phagocytosis $v_X$. 200 iterations per hypothesis and value; nominal values in bold on the axis.

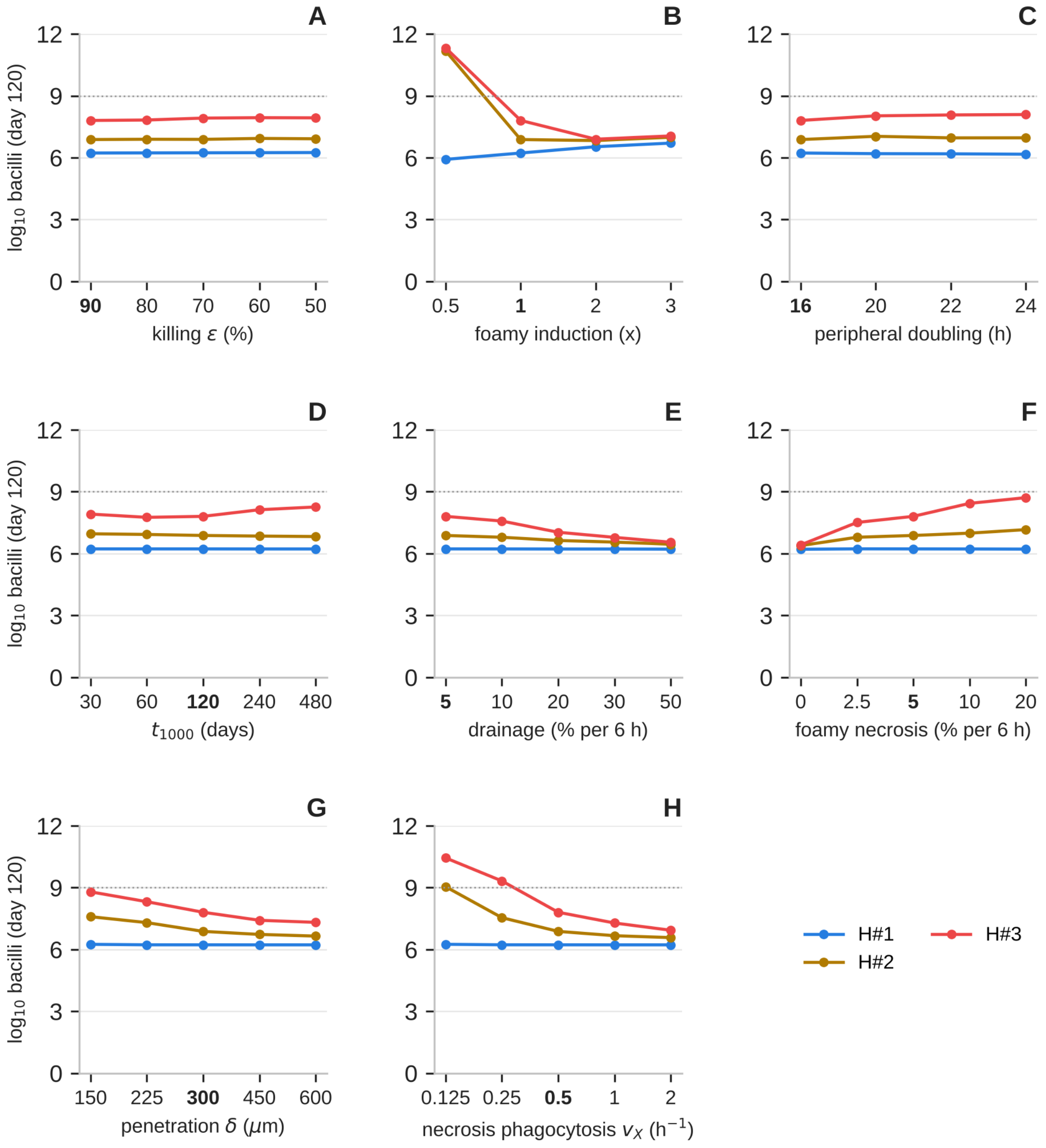



**S14 Fig. One-at-a-time sensitivity: median viable bacilli on day 120.** Panels as in S13 Fig, with H#1 (blue), H#2 (brown), and H#3 (red); the dotted line is the escape threshold ($10^9$ bacilli).

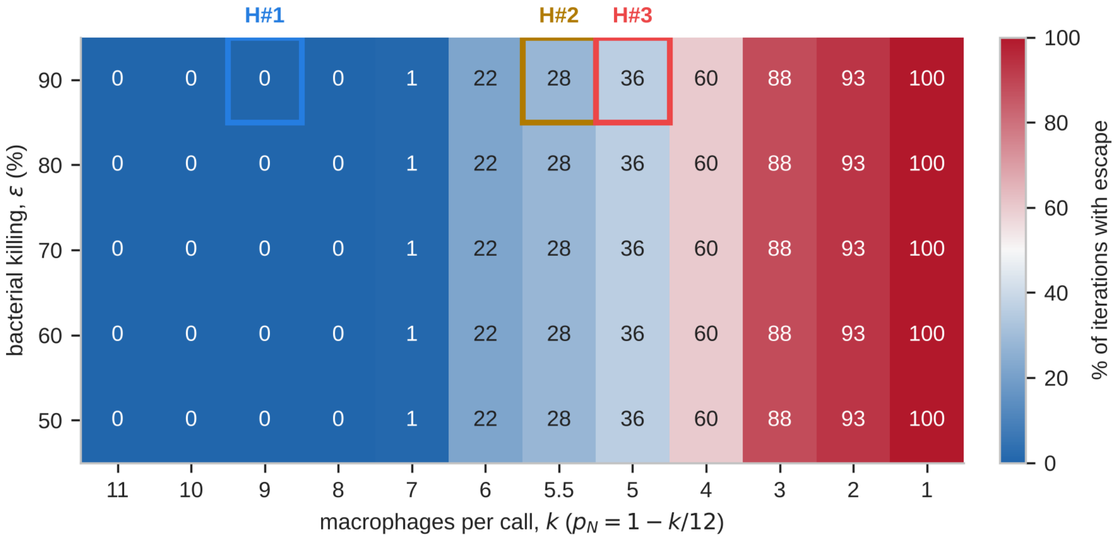


**S15 Fig. Th1/Th17 balance versus microbicidal activation.** Percentage of iterations with escape as a function of macrophages per call ($k$; Th1-dominant on the left, Th17-dominant on the right; $p_N = 1 - k/12$) and of the fraction of phagocytosed bacilli killed ($\varepsilon$), with nominal Treg. 100 iterations per cell (CV 20%). Boxes mark H#1, H#2, and H#3.

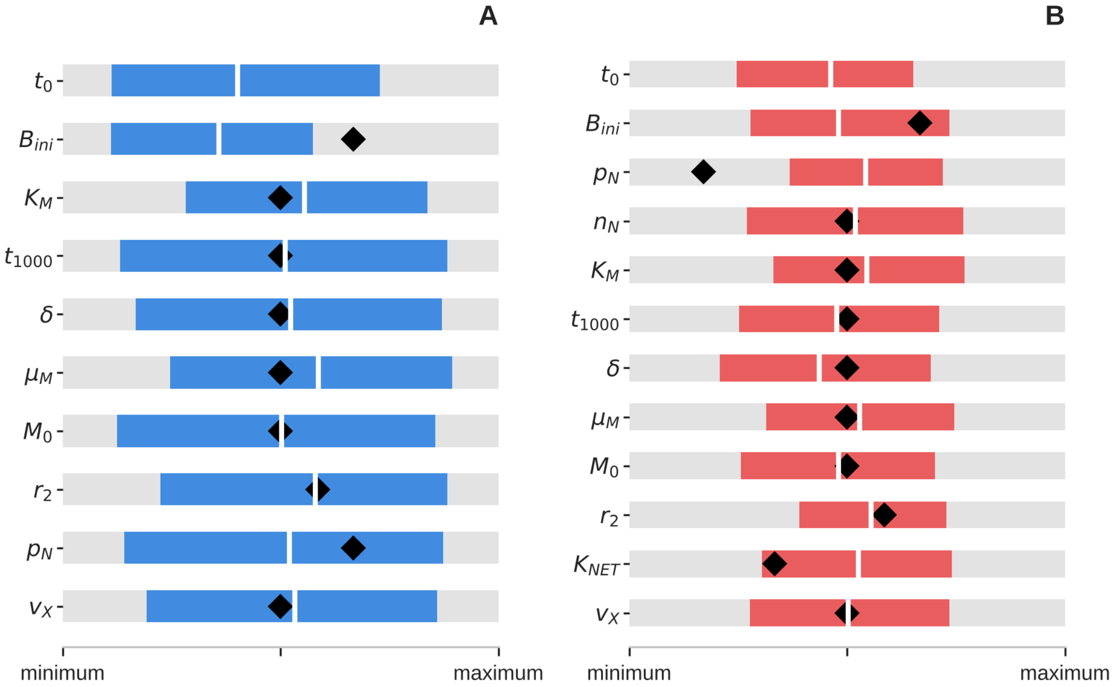


**S16 Fig. CaliPro calibration with mouse data: parameter ranges.** (A) C57BL/6 mice [47], H#1; (B) C3HeB/FeJ mice [18], H#3. For each parameter: initial range (gray), calibrated range (5th–95th percentiles of the final pass set; color), median of the pass set (white tick), and nominal value (diamond; $t_0$ has none).

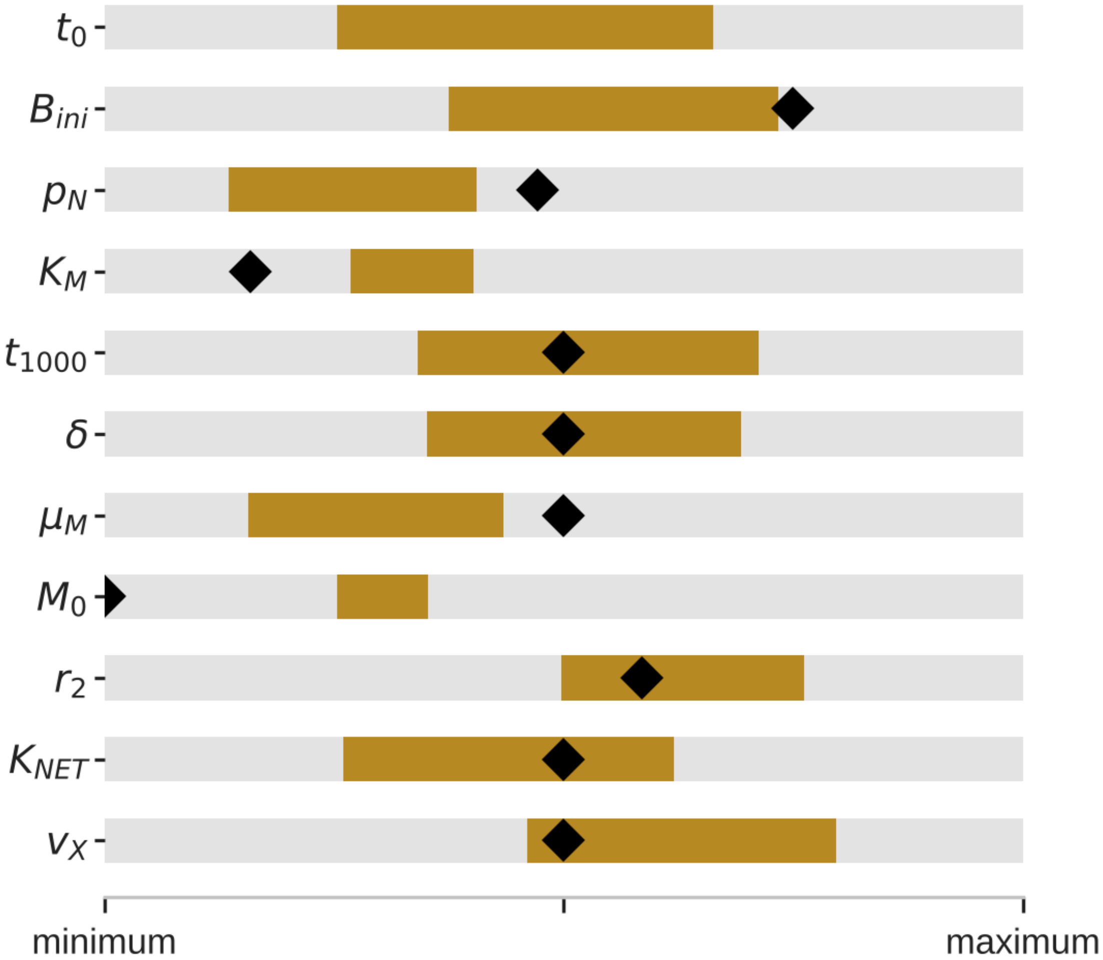


**S17 Fig. CaliPro calibration with macaque lobe data: parameter ranges.** Calibration of H#2 against the data of Luciw et al. [48]. Because no simulation met all criteria, colored ranges are those of the last reduction (5th–95th percentiles of the 50 simulations closest to the criteria). Initial range in gray and nominal value as a diamond.

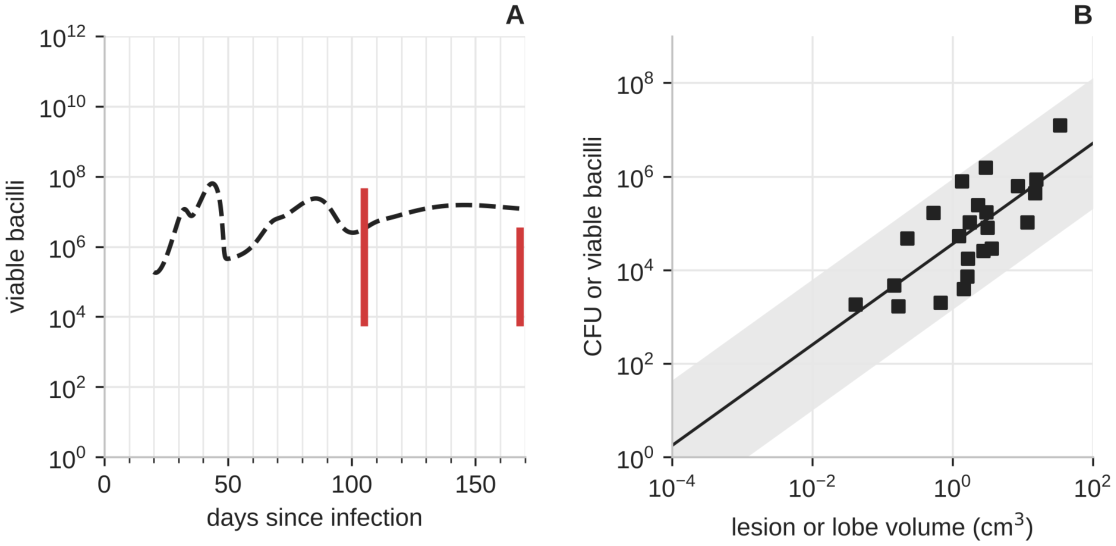



**S18 Fig. Calibration with macaque lobe data: trajectories and CFU–volume relationship.** (A) Nominal H#2 model with onset of the adaptive response on day 20 (dashed line) and accepted burden intervals on days 105 and 168 (red bars). (B) Lesion volume versus burden in the lung lobes of Luciw et al. (black squares; n = 24), with the regression line (Eq 86) and its ±2 SD band (gray).

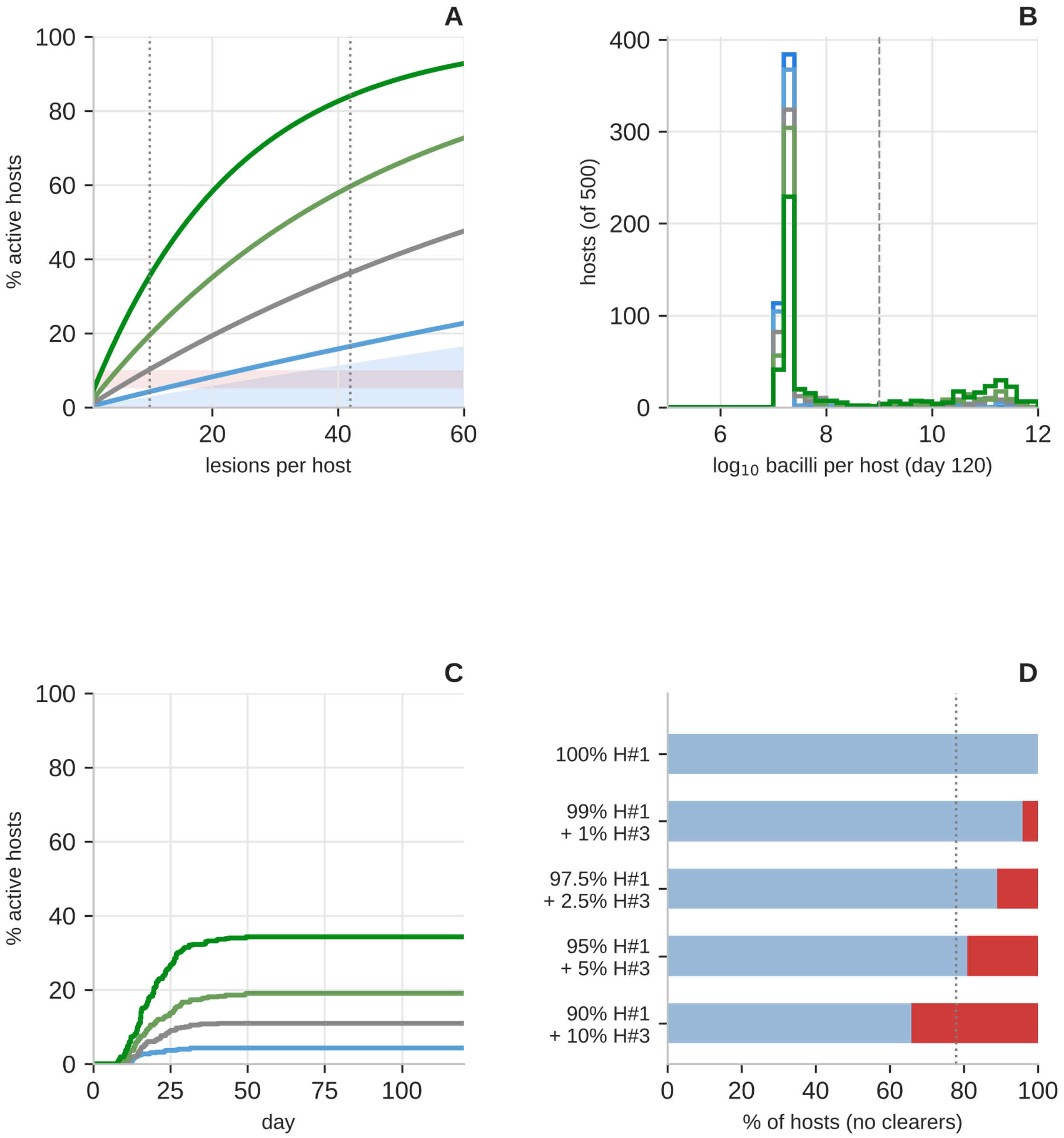


**S19 Fig. The iterations as a population of lesions within a host.** (A) Proportion of hosts with active disease according to the number of lesions per host and the proportion of H#3 lesions (Eqs 87–88); the blue band is the upper limit for hosts with only H#1 lesions, the red stripe is the progression observed in infected humans (5–10%), and the dotted vertical lines mark 10 and 42 lesions. (B) Total bacterial burden of 500 virtual hosts of 10 lesions on day 120; the dashed line marks $10^9$. (C) Cumulative proportion of hosts that have become active. (D) Classification of virtual hosts by composition (latent, blue; active, red); the dotted line marks the 22% of active hosts in HostSim.

### Supporting tables

**S1 Table. Nominal threshold of macrophages per call.** Maximum viable bacilli, day on which $10^9$ bacilli is reached, and viable bacilli on day 120 in nominal simulations (Treg with $s_T = 0.5$, $\theta = 0.5$) with $k$ macrophages per call ($p_N = 1 - k/12$). The threshold lies between $k$ = 4.8 and 4.9.

| $k$ | $p_N$ | Maximum viable bacilli | Day $10^9$ is reached | Viable bacilli on day 120 |
| --- | --- | --- | --- | --- |
| 3 | 0.750 | $2.3 \cdot 10^{11}$ | 14.8 | $2.3 \cdot 10^{11}$ |
| 3.5 | 0.708 | $1.6 \cdot 10^{11}$ | 16.0 | $1.6 \cdot 10^{11}$ |
| 4 | 0.667 | $9.0 \cdot 10^{10}$ | 17.6 | $9.0 \cdot 10^{10}$ |
| 4.5 | 0.625 | $2.8 \cdot 10^{10}$ | 20.0 | $2.8 \cdot 10^{10}$ |
| 4.6 | 0.617 | $1.7 \cdot 10^{10}$ | 20.7 | $1.7 \cdot 10^{10}$ |
| 4.7 | 0.608 | $8.1 \cdot 10^{9}$ | 21.7 | $8.1 \cdot 10^{9}$ |
| 4.8 | 0.600 | $2.0 \cdot 10^{9}$ | 24.4 | $2.0 \cdot 10^{9}$ |
| 4.9 | 0.592 | $9.1 \cdot 10^{8}$ | not reached | $5.7 \cdot 10^{8}$ |
| 5 | 0.583 | $5.1 \cdot 10^{8}$ | not reached | $9.8 \cdot 10^{7}$ |
| 5.5 | 0.542 | $6.3 \cdot 10^{7}$ | not reached | $1.5 \cdot 10^{7}$ |
| 6 | 0.500 | $1.0 \cdot 10^{7}$ | not reached | $3.3 \cdot 10^{6}$ |
| 6.5 | 0.458 | $9.0 \cdot 10^{6}$ | not reached | $2.6 \cdot 10^{6}$ |
| 7 | 0.417 | $8.2 \cdot 10^{6}$ | not reached | $2.4 \cdot 10^{6}$ |

**S2 Table. Lesion diameter and viable bacilli of the lesions drawn in Fig 10 and S11 Fig.** Diameter (mm) and viable bacilli (core + periphery) on each day. Escaped lesions are the iterations of H#2 and H#3 whose day of reaching $10^9$ bacilli is closest to the median.

| Lesion | Day 5 | Day 20 | Day 40 | Day 60 | Day 120 |
| --- | --- | --- | --- | --- | --- |
| H#1 | 1.6 mm; $4.7 \cdot 10^{4}$ | 2.2 mm; $2.2 \cdot 10^{6}$ | 2.0 mm; $1.6 \cdot 10^{6}$ | 1.9 mm; $1.4 \cdot 10^{6}$ | 1.9 mm; $1.7 \cdot 10^{6}$ |
| H#2 | 1.5 mm; $4.9 \cdot 10^{5}$ | 2.5 mm; $3.0 \cdot 10^{7}$ | 2.1 mm; $1.1 \cdot 10^{6}$ | 2.4 mm; $1.7 \cdot 10^{7}$ | 2.3 mm; $1.5 \cdot 10^{7}$ |
| H#3 | 1.5 mm; $6.8 \cdot 10^{5}$ | 2.9 mm; $3.0 \cdot 10^{8}$ | 3.6 mm; $1.8 \cdot 10^{8}$ | 3.7 mm; $5.3 \cdot 10^{7}$ | 2.8 mm; $9.8 \cdot 10^{7}$ |
| H#2 escaped iteration | 1.4 mm; $1.1 \cdot 10^{6}$ | 3.0 mm; $2.1 \cdot 10^{9}$ | 4.9 mm; $2.6 \cdot 10^{10}$ | 5.8 mm; $5.2 \cdot 10^{10}$ | 7.2 mm; $1.0 \cdot 10^{11}$ |
| H#3 escaped iteration | 1.5 mm; $1.6 \cdot 10^{6}$ | 3.8 mm; $3.2 \cdot 10^{9}$ | 6.5 mm; $8.4 \cdot 10^{10}$ | 8.1 mm; $1.8 \cdot 10^{11}$ | 10.7 mm; $4.2 \cdot 10^{11}$ |

**S3 Table. Parameters, ranges, and outcomes of the global sensitivity analysis.** 1,000 Latin hypercube samples per hypothesis (Eqs 80–82). Parameters not listed are fixed ($x_f$, $n$, $v$, $m_X$, $f_D$, $\phi$, and $B_{max}$). The 25 parameters vary in the three hypotheses. Outcomes recorded in each 120-day simulation: $\log_{10}$ viable bacilli on days 60 and 120 and maximum; escape ($>10^9$ bacilli; 1 or 0); elimination (<1 bacillus; 1 or 0); day on which $10^9$ bacilli is reached (130 if not reached); lesion diameter, percentage of necrotic material, and $\log_{10}$ active macrophages, foamy macrophages, dormant bacilli, drained dormant bacilli, and necrotic neutrophils on day 60.

| Parameter | Meaning | Nominal value | Sampled range | Scale | Eq |
| --- | --- | --- | --- | --- | --- |
| $p_N$ | proportion of calls with neutrophils | H#1: 0.250; H#2: 0.542; H#3: 0.583 | H#1: 0.167–0.333; H#2: 0.458–0.625; H#3: 0.500–0.667 (8–10, 4.5–6.5, and 4–6 macrophages per call) | linear | 7 |
| $r_2$ | peripheral extracellular growth | doubling every 16 h | doubling every 24–12 h | log | 53 |
| $\delta$ | macrophage penetration into the necrotic mass | 300 µm | 150–600 µm | linear | 18 |
| $K_M$ | phagocytosis scale ($v/K_M$) | $3 \cdot 10^{10}$ | $1 \cdot 10^{10}$–$9 \cdot 10^{10}$ | log | 31 |
| $\mu_M$ | turnover of active macrophages | 1/6 $days^{-1}$ | 1/12–1/3 $days^{-1}$ | log | 55 |
| $M_0$ | resident macrophages | $10^5$ | $5 \cdot 10^4$–$2 \cdot 10^5$ | log | 55 |
| $n_N$ | neutrophils per call | 20 | 10–30 | linear | 27 |
| $n_M$ | macrophages per call | 12 | 6–18 | linear | 26 |
| $\varepsilon$ | fraction of phagocytosed bacilli killed | 0.90 | 0.50–0.95 | linear | 28 |
| $c_M$ | bacilli per macrophage before becoming foamy | 192 | 96–576 | log | 38 |
| $n_E$ | necrotic capacity per macrophage (neutrophil units) | 3 | 1.5–9 | log | 35 |
| $d$ | drainage of peripheral foamy macrophages | 5% every 6 h | 2.5–50% every 6 h | log | 39 |
| $\delta_d$ | depth of the drainable periphery | 300 µm | 150–450 µm | linear | 20 |
| $B_{ini}$ | bacilli at the onset of the adaptive response | $10^6$ | $3 \cdot 10^5$–$3 \cdot 10^6$ | log | 1 |
| $\delta_N$ | neutrophil death | ln2/2 $h^{-1}$ | half-life 1–24 h | log | 42 |
| $t_{1000}$ | core residence time to reach the maximum doubling time | 120 days | 30–480 days | log | 47 |
| $d_X$ | necrosis of foamy macrophages | 5% every 6 h | 1–20% every 6 h | log | 40 |
| $n_{NET}$ | neutrophils recruited per | 12 | 4–20 | linear | 44 |

| Parameter | Meaning | Nominal value | Sampled range | Scale | Eq |
| --- | --- | --- | --- | --- | --- |
| | NETosis event | | | | |
| $K_{NET}$ | saturation of NETosis recruitment | $3 \cdot 10^3$ | $3 \cdot 10^2$–$3 \cdot 10^4$ | log | 44 |
| $v_X$ | maximum phagocytosis of necrotic material | 0.5 $h^{-1}$ | 0.125–2 $h^{-1}$ | log | 35 |
| $K_X$ | half-saturation of necrosis phagocytosis | $10^6$ | $10^5$–$10^7$ | log | 35 |
| $s_T$ | strength of the Treg effect | 0.5 | 0.125–2 | log | 24 |
| $\theta$ | fraction of the Treg effect acting on the Th1 arm | 0.5 | 0.125–2 | log | 25 |
| $K_T$ | live neutrophils for half-activation of Treg | $10^3$ | $10^2$–$10^4$ | log | 23 |
| $\tau_T$ | Treg activation time constant | 3 days | 1–9 days | log | 61 |

**S4 Table. Parameters and values of the one-at-a-time sensitivity analysis.** For each value, 200 iterations of each hypothesis with CV 20% in the other varied parameters (seed 3). Nominal values in bold.

| Parameter | Rule | Values explored |
| --- | --- | --- |
| Killing of phagocytosed bacilli, $\varepsilon$ (Eqs 11, 28) | activated macrophages kill 90% and keep 10% dormant | **90%**, 80%, 70%, 60%, 50% |
| Induction of foamy macrophages, $c_M$ and $n_E$ (Eqs 38, 35) | 192 bacilli and 3 dead neutrophils | ×0.5 (96 + 1.5), **×1**, ×2 (384 + 6), ×3 (576 + 9) |
| Peripheral extracellular growth, $r_2$ (Eq 53) | doubling every 16 h | **16 h**, 20 h, 22 h, 24 h |
| Slowdown in the core, $t_{1000}$ (Eq 47) | 1,000-h doubling after 120 days | 30, 60, **120**, 240, 480 days |
| Drainage of peripheral foamy macrophages, $d$ (Eq 39) | 5% every 6 h | **5%**, 10%, 20%, 30%, 50% every 6 h |
| Necrosis of foamy macrophages, $d_X$ (Eq 40) | 5% every 6 h | 0%, 2.5%, **5%**, 10%, 20% every 6 h |
| Macrophage penetration depth, $\delta$ (Eq 18) | 300 µm | 150, 225, **300**, 450, 600 µm |
| Phagocytosis of necrotic material, $v_X$ (Eq 35) | 0.5 neutrophil units per hour and macrophage | 0.125, 0.25, **0.5**, 1, 2 $h^{-1}$ |

**S5 Table. Calibrated parameter ranges with mouse data.** 5th–95th percentiles of the final CaliPro pass set and median. Values in bold: the nominal value lies outside the calibrated range.

| Parameter | Nominal | C57BL/6 (H#1): range | Median | C3HeB/FeJ (H#3): range | Median |
|---|---|---|---|---|---|
| $t_0$ (day after infection) | — | 14.6–17.5 | 15.9 | 12.0–15.2 | 13.7 |
| $B_{ini}$ | $10^6$ | $\mathbf{2.1 \cdot 10^4}$**–**$\mathbf{5.3 \cdot 10^5}$ | $1.2 \cdot 10^5$ | $6.8 \cdot 10^4$–$1.6 \cdot 10^6$ | $2.8 \cdot 10^5$ |
| $p_N$ (macrophages per call) | 0.250 / 0.583 (9 / 5) | 0.12–0.30 (10.6–8.4) | 0.21 (9.4) | **0.68–0.85 (3.8–1.8)** | 0.77 (2.8) |
| $n_N$ | 20 | — | — | 15–25 | 20 |
| $K_M$ | $3.0 \cdot 10^{10}$ | $1.9 \cdot 10^{10}$–$6.3 \cdot 10^{10}$ | $3.4 \cdot 10^{10}$ | $2.1 \cdot 10^{10}$–$5.4 \cdot 10^{10}$ | $3.3 \cdot 10^{10}$ |
| $t_{1000}$ (days) | 120 | 43–346 | 124 | 60–216 | 112 |
| $\delta$ (μm) | 300 | 200–411 | 307 | 212–357 | 281 |
| $\mu_M$ ($days^{-1}$) | 1/6 | 1/8.5 – 1/3.5 | 1/5.3 | 1/7.8 – 1/4.3 | 1/5.8 |
| $M_0$ | $1.0 \cdot 10^5$ | $5.9 \cdot 10^4$–$1.6 \cdot 10^5$ | $1.0 \cdot 10^5$ | $7.1 \cdot 10^4$–$1.3 \cdot 10^5$ | $9.7 \cdot 10^4$ |
| $r_2$ (doubling time, h) | 16 | 13.0–20.5 | 16.1 | 14.5–18.3 | 16.3 |
| $K_{NET}$ | $3.0 \cdot 10^3$ | — | — | $2.5 \cdot 10^3$–$5.0 \cdot 10^4$ | $1.1 \cdot 10^4$ |
| $v_X$ ($h^{-1}$) | 0.50 | 0.21–1.36 | 0.55 | 0.27–0.96 | 0.50 |
| CaliPro iterations | | 4 | | 8 | |
| Pass set (first → last iteration) | | 26% → 81% | | 26% → 73% | |

**S6 Table. Virtual hosts of 10 lesions (500 per composition).** $P_{act}$ is the proportion of active hosts expected from Eqs 87–88 with $n = 10$ and $n = 42$ lesions, using the observed escape proportions (0/1,000 for H#1 and 427/1,000 for H#3; for hosts with only H#1 lesions, the upper 95% confidence limit of 3/1,000). Days of activation are counted from the onset of the adaptive response.

| Composition | Active | Latent | Clearers | $P_{act}$, n = 10 | $P_{act}$, n = 42 | Day of activation, median (IQR) | Median burden of latent hosts |
|---|---|---|---|---|---|---|---|
| 100% H#1 | 0.0% | 100.0% | 0.0% | ≤3.0% | ≤11.9% | — | $1.7 \cdot 10^7$ |
| 99% H#1 + 1% H#3 | 4.2% | 95.8% | 0.0% | 4.2% | 16.4% | 14.6 (12.8–20.4) | $1.7 \cdot 10^7$ |
| 97.5% H#1 + 2.5% H#3 | 11.0% | 89.0% | 0.0% | 10.2% | 36.3% | 17.2 (14.7–23.9) | $1.8 \cdot 10^7$ |
| 95% H#1 + 5% H#3 | 19.0% | 81.0% | 0.0% | 19.4% | 59.6% | 18.0 (13.6–26.1) | $1.8 \cdot 10^7$ |
| 90% H#1 + 10% H#3 | 34.2% | 65.8% | 0.0% | 35.4% | 84.0% | 18.0 (14.2–24.1) | $1.9 \cdot 10^7$ |

### Supporting code and data

**S1 Code. Python code of the LV-TB model, analyses, and figures, with a Google Colab notebook.** Archive LV-TB_code.zip (see README.md for instructions).

**S1 Data. Simulation outputs (JSON files).** Folder data/ of the code archive.
